# A RORγt-dependent granzyme K⁺ state is the dominant source of IFN-γ in human type 1 immunity

**DOI:** 10.64898/2026.12.17.774695

**Authors:** Thomas V. Guy, Chinmay V. Gadiraju, Ian Doyle, Anson Hui, Daniel Ditoro, Lea Oriou, Elif Çakan, Arshit Narang, Akanksha Vasant, Jad Alshamah, Darby Kreienberg, Chloe Sligar, Hu Chen, Nicole Ingram, Peter Bradhurst, Amy C. Sherman, Bruce D. Walker, Naoki Kaneko, Lindsey R Baden, Dinesh Khanna, John H. Stone, Cory A. Perugino, Vinay S. Mahajan, Shiv Pillai

## Abstract

The Th1 response comprises functionally and epigenetically distinct CD4⁺ T cell states with specialized effector programs that have remained obscured by overlapping phenotypes without a clear trajectory. Integrating single-cell transcriptomic, epigenomic, and clonotypic profiling across IgG4-related disease, systemic sclerosis, HIV, and COVID-19, we resolve three stable CD4⁺ effector states that constitute the CD4⁺ arm of chronic human type 1 immunity, stratified by their granzyme expression patterns: Th1, Th1K and Th1B. Conventional Th1 cells, in addition to lacking granzyme expression, are also TCF1^high^ and produce comparatively low IFN-γ. Th1K cells are the dominant IFN-γ source, and co-express *TBX21*, *GZMK*, *EOMES*, and *RORC* in the absence of *PRF1* or *GZMB*. Th1B cells exhibit the highest *TBX21* expression among the three subsets, along with *GZMB*, *PRF1*, *CX3CR1*, and relatively reduced *EOMES*. Single-cell mapping of bidirectionally transcribed enhancer RNA using the ReapTEC pipeline identifies RORγt motifs as the defining feature of Th1K-selective active enhancers, and RORγt inhibition decreases IFN-γ and GZMK production. Against a background of extensive CpG hypomethylation enriched in AP-1 motifs, consistent with chronic TCR signaling, the Th1B identity is stabilized by focal CpG hypermethylation that concurrently silences the *TCF7* and *LEF1* loci and their genome-wide binding sites, thereby limiting transcriptional redundancy between these highly related transcription factors. Forced re-expression of TCF1 in Th1B cells reverses this program and restores the Th1K transcriptional state. These results demonstrate that chronic human type 1 CD4⁺ immunity is not a single Th1 program but a set of functionally non-redundant effector states, each maintained by distinct molecular mechanisms, with implications for autoimmunity, infection, cancer, and transplant medicine.

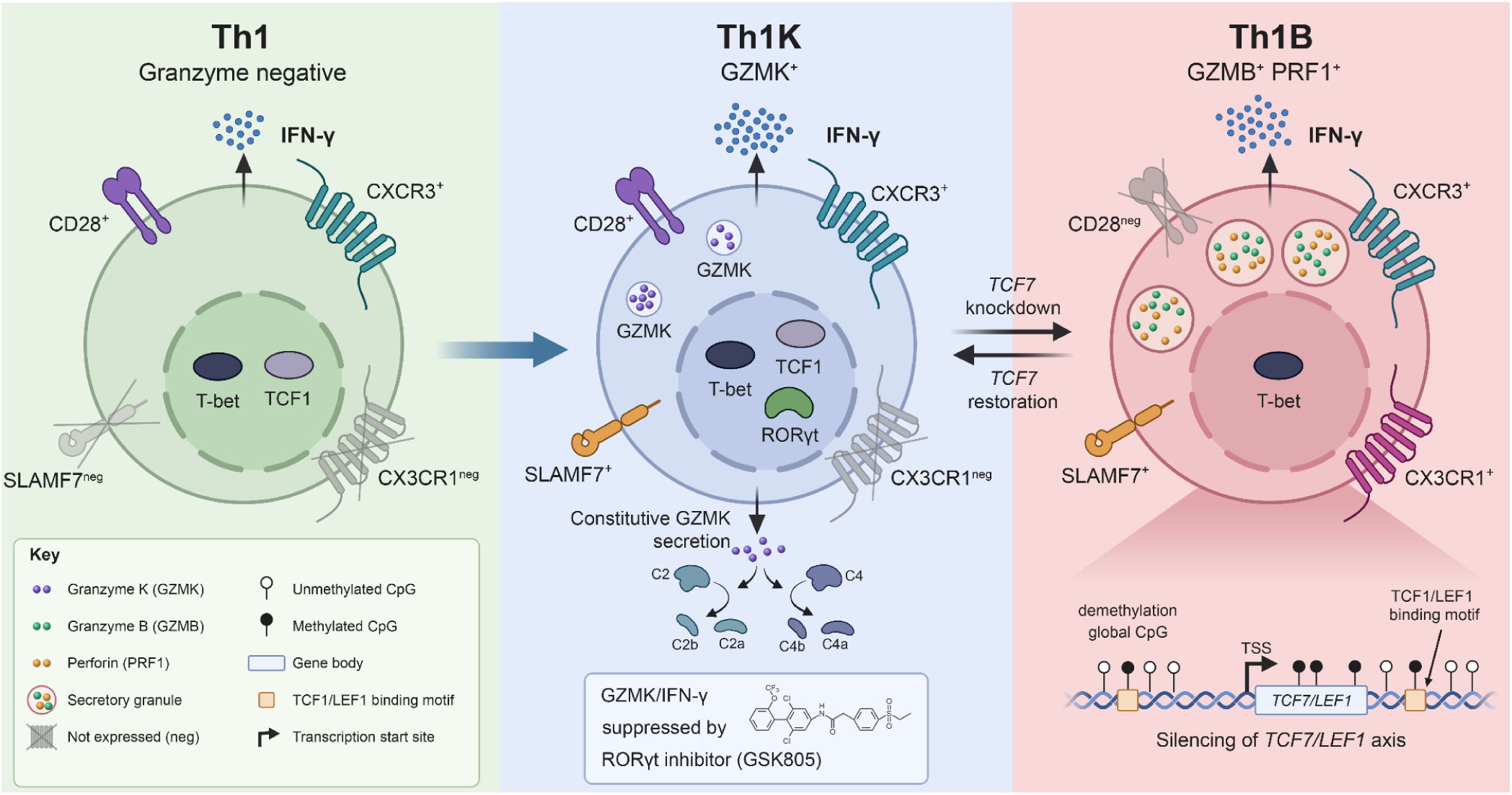

## INTRODUCTION

Type 1 immunity protects against viruses, intracellular bacteria and tumors; its dysregulation underlies organ-specific autoimmunity and T cell-mediated allograft rejection ^1^. This response is canonically ascribed to a uniform Th1 transcriptional program specified by the T-box transcription factor TBX21 (T-bet). T-bet transactivates *IFNG* and imposes type 1 identity across lymphoid lineages, including CD4⁺ and CD8⁺ T cells, NKT cells, and NK cells ^2^. In these lineages, T-bet, along with EOMES and RUNX3, licenses a shared effector module comprising granzymes (GZMA, GZMB), perforin (PRF1), and granulysin (GNLY) ^3^. CD4⁺ T cell subsets expressing this module have been documented in human and murine type 1 responses, spanning infection, cancer and autoimmunity ^4–9^. In human studies they are nevertheless routinely collapsed into a single CXCR3-defined Th1 gate and treated as a homogeneous population, conflating transcriptionally and functionally divergent states. CXCR3 is a direct T-bet target and the canonical surface marker of Th1 cells, yet its expression is neither restricted to nor uniform across these subsets ^10,11^.

We find that among T-bet⁺ CD4⁺ T cells, granzyme identity, specifically the largely mutually exclusive expression of GZMK or GZMB, resolves discrete effector states that CXCR3 alone fails to distinguish. Lineage tracing studies of T cells in secondary lymphoid organs in *Gzmk*-reporter mice have defined *Gzmk*⁺ CD4⁺ T cells as a T-bet-independent, *Bcl6*-dependent population regulated by *Eomes* ^12^, paralleling previous human studies in which GZMK- and BCL6-expressing Tfh-like cells have been described in human tissues containing tertiary lymphoid organs ^13^. In contrast, in human blood, we find that GZMK⁺ CD4⁺ cells represent a distinct cell population that co-expresses T-bet. GZMK⁺ and GZMB⁺ CD4⁺ T cells are widely observed across immunologically distinct pathologies, including solid tumors ^5,14,15^, allergic inflammation ^16^, and autoimmune disease ^17–19^, and cytotoxic CD4⁺ T cells arise in both type 1 and type 2 immune contexts ^4–6,16^. GZMB⁺ CD4⁺ T cells also expand with extreme age in supercentenarians ^20^. Yet their ontogenic hierarchy, their clonal relationship to canonical Th1 cells, and the specific effector contribution of each granzyme-defined state to type 1 immunity remain unresolved in humans ^21^.

The upstream regulators that distinguish these states are unknown. One candidate lies outside the classical type 1 program. RORγt, encoded by *RORC*, is the lineage-defining transcription factor of the Th17 program ^22^, but its functions extend well beyond IL-17. RORγt supports thymocyte survival and lymphoid tissue organogenesis ^23,24^, and in intestinal Foxp3⁺ regulatory T cells it governs a gene program distinct from the one it directs in Th17 cells ^25^. In humans, bi-allelic *RORC* loss of function causes not only chronic mucocutaneous candidiasis, as expected from a Th17 defect, but also mycobacterial disease with impaired antigen-specific IFN-γ production ^26^, implying a requirement for RORγt in type 1 immunity. A cell-intrinsic requirement for RORγt in IFN-γ production has not been demonstrated in any IL-17A/F-negative CD4⁺ T effector cell.

Here, we dissect human T-bet⁺ CD4⁺ heterogeneity in chronic type 1 immunity using specimens from IgG4-related disease, systemic sclerosis, HIV-1 infection, and COVID-19. Integrating single-cell transcriptomics with paired TCR repertoire analysis, whole-genome bisulfite sequencing, ATAC-seq, bidirectionally transcribed enhancer RNA mapping by ReapTEC, and functional assays on sorted subsets, we resolve three stable states, conventional Th1, Th1K (GZMK⁺), and Th1B (GZMB⁺), and order them along a clonally connected differentiation trajectory. Non-cytotoxic effector-memory precursors give rise to GZMK⁺ Th1K cells, the principal IFN-γ-producing effectors, which can undergo further clonal maturation into terminally differentiated GZMB⁺ PRF1⁺ Th1B cells. Th1K cells express RORγt in the absence of IL-17A and IL-17F, and their IFN-γ output requires RORγt. Against a genome-wide, AP-1-enriched CpG demethylation background consistent with chronic TCR signaling, the Th1K-to-Th1B transition is gated by focal CpG hypermethylation that silences the TCF7 and LEF1 loci together with their cognate binding sites, and forced TCF1 expression in Th1B cells reverts this program and restores the Th1K transcriptional state. Human type 1 CD4⁺ immunity is therefore organized not as a single Th1 lineage but as a hierarchy of non-redundant, granzyme-defined effector states whose identity is actively maintained rather than terminally fixed, and can be returned to an earlier state by restoring a single transcription factor axis.

## RESULTS

### GZMB and GZMK expression defines distinct T-bet⁺ subsets in both CD4⁺ and CD8⁺ T lineages

Given prior observations on the cytotoxic features of T-bet⁺ CD4⁺ T cells in a number of human single cell datasets ^4–6,16^, we assessed the expression of two key cytotoxic effectors, GZMK and GZMB, and found that their expression delineates distinct T-bet⁺ subsets, Th1K and Th1B, in circulating human CD4⁺ T cells **(Figure 1A**, **Figure S1A,B**). A minor GZMK⁺ GZMB⁺ dual-expressing cell population (Th1KB) was also noted. Among CD4⁺ T-bet⁺ cells, T-bet, CXCR3 and CX3CR1 exhibit graded expression with CXCR3 and CX3CR1 following opposing patterns. CXCR3 and CX3CR1 cluster with Th1K and Th1B cells respectively **(Figure 1B)**. This pattern is true for both CD4⁺ and CD8⁺ T cells (**Figure 1A, Figure S1B**). T-bet expression increases progressively in both CD4⁺ and CD8⁺ T cell lineages, following the order from conventional CXCR3⁺ Th1 cells, to Th1K cells to Th1KB and peaking in Th1B cells (**Figure 1C**). Conversely, CXCR3 expression was highest in granzyme-negative CXCR3⁺ CD4⁺ and CD8⁺ T cells and gradually decreases in Th1K, Th1KB and Th1B cells (**Figure 1D**). CX3CR1, a chemokine receptor linked to GZMB expression in both CD4⁺ and CD8⁺ T cells, showed the opposite pattern: absent in Th1K cells, intermediate in Th1KB, and highest in Th1B cells. These relationships were consistent between CD4⁺ and CD8⁺ T cells (**Figure 1B** right panels, **Figure 1E**).

**Figure 1:**
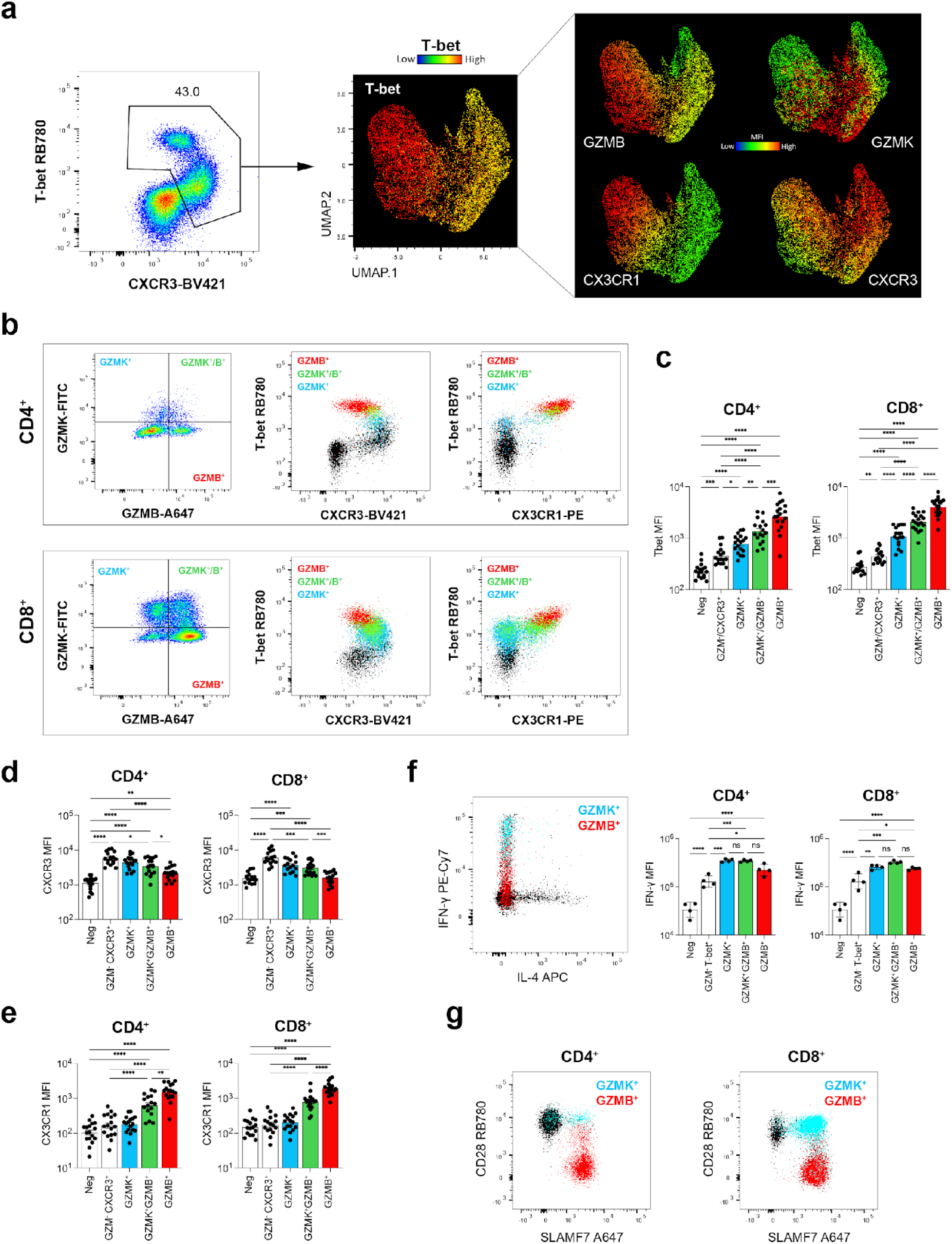
Granzyme expression resolves the heterogeneity in T-bet⁺ CD4⁺ T cells into three Th1 states. **a,** Representative flow cytometric plot of intracellular T-bet versus CXCR3 on CD4⁺ T cells in PBMCs. UMAP analysis of T-bet⁺ CD4⁺ T cells from four biological replicates. **b,** Representative flow cytometric plots demonstrating intracellular GZMK and GZMB staining of CD4⁺ T cells in PBMCs, CD4⁺ T cells upper panel, CD8⁺ T cells lower panel. Overlay of GZMK and GZMB over T-bet versus CXCR3 (middle panel) and CX3CR1 (right panel). **c,** Mean fluorescence intensity of T-bet in CD4⁺ T cells (left) and CD8⁺ T cells (right) from PBMCs (n=18, log transformed, mean ± SEM). **d,** Mean fluorescence intensity of CXCR3 on CD4⁺ T cells (left) and CD8⁺ T cells (right) from PBMCs (n=18, log transformed, mean ± SEM). **e,** Mean fluorescence intensity of CX3CR1 on CD4⁺ T cells (left) and CD8⁺ T cells (right) from PBMCs (n=18, log transformed, mean ± SEM). **f,** Representative flow cytometry plot showing IFN-γ and IL-4 protein expression in GZMK⁺ (cyan) and GZMB⁺ (red) CD4⁺ T cells after stimulation for 4 h with PMA and ionomycin. Mean fluorescence intensity of IFN-γ on CD4⁺ T cells (left) and CD8⁺ T cells (right) from PBMCs (n=4, mean ± SD, representative of two independent experiments). **g,** Overlay of GZMK and GZMB over CD28 versus SLAMF7 on CD4⁺ T cells (top) and CD8⁺ T cells (bottom) from PBMCs. one-way ANOVA with multiple comparisons. ns=not significant, *=p<0.05, **=p<0.01,***=p<0.001, ****=p<0.0001.

We examined the expression of intracellular IFN-γ protein following in vitro activation of granzyme-positive and negative T cell populations with PMA and ionomycin. Interestingly, the highest expression of IFN-γ was observed in Th1K and Th1KB populations (**Figure 1F**). A similar pattern was also observed with CD8⁺ T cells (**Figure 1F**, right panel). IFN-γ is a critical effector molecule in type 1 immunity and a key marker used to define Th1 CD4⁺ T cells. These findings suggest that GZMK and GZMB expression mark distinct states of Th1 cell differentiation, characterized by unique chemokine receptor profiles (CXCR3 vs. CX3CR1) that likely dictate tissue-specific homing and localization. Notably, GZMA and GZMM were co-expressed by both Th1K and Th1B cells while GZMH was restricted to Th1B cells (**Figure S1D,E**). Previous work from our group implicated expansions of cytotoxic Th1 cells in the circulation as well as involved tissues in both IgG4-RD ^7^ and systemic sclerosis ^27^ using approaches that did not distinguish between these two subsets. In both contexts, GZMK⁺ T cells were not analyzed in circulation and tissue studies focused on GZMA, which is expressed by both Th1K and Th1B cells. To allow for the purification of these cell types without fixation and permeabilization, thereby enabling deeper molecular and functional analyses, we identified cell surface markers that reliably separated Th1K and Th1B CD4⁺ T cells. The majority of Th1K were CD28⁺ SLAMF7⁺, whereas Th1B cells were CD28^neg^ SLAMF7⁺ (**Figure 1G**). The combination of CD4⁺, SLAMF7⁺, CD28^+/-^ identified 75% of Th1K cells and 90% of Th1B cells (**Figure S1C**).

A recent study using *Gzmk*-*tdTomato* reporter mice identified a *T-bet* independent CD4⁺ GZMK⁺ T cell population in a cell-transfer model of colitis. These cells were also dependent on *Eomes* and *Bcl6 ^12^.* A possible developmental link to the Tfh lineage, given their *Bcl6* dependence in mice, is also supported by the identification of CXCR5⁺ GZMK⁺ BCL6⁺ CD4⁺ T cells in IgG4-RD tissues, which contain prominent germinal centers and tertiary lymphoid structures ^13,17^. Disease and tissue context likely drives the heterogeneity observed in human CD4⁺ GZMK⁺ T cells, which display variable expression of the Th1-defining transcription factor T-bet and the canonical T follicular helper (Tfh) chemokine receptor CXCR5 ^17,19,28,29^. To better understand the prevalence of these subsets in humans in chronic type 1 immunity, we assessed the frequency of cells expressing T-bet and/or CXCR5 among circulating GZMK⁺ CD4⁺ T cells in patients with IgG4-RD (**Figure S1F,G**). Despite the abundance of germinal centers in IgG4-RD lesions, the T-bet⁺ CXCR5⁻ non-Tfh subset comprised the dominant population (52–78%) and the CXCR5⁺ T-bet⁻ Tfh-like subset comprised only a minor fraction (5–15%) of total GZMK⁺ CD4⁺ T cells in peripheral blood. Given the limited characterization of T-bet⁺ GZMK⁺ CD4⁺ T cells in the literature and their substantial phenotypic overlap with canonical and highly inflammatory Th1 cells, we focused subsequent experiments on this dominant T-bet⁺ human GZMK⁺ CD4⁺ T cell population.

### Single cell RNA-seq uncovers clonotypic relationships between non-cytotoxic CD4⁺ precursors and GZMK⁺ and GZMB⁺ CD4⁺ T cells

To elucidate the ontogenetic relationships bridging the conventional non-cytotoxic Th1 state with the Th1K and Th1B subsets, we performed integrated single-cell transcriptomic and TCR repertoire profiling. CD4⁺ and CD8⁺ T cell populations were isolated from five individuals with IgG4-RD, specifically selected for their robust expansions of Th1K and Th1B subsets as identified by flow cytometry, ensuring sufficient resolution for molecular characterization. To mitigate potential confounding from clinical heterogeneity, we recruited five untreated male IgG4-RD subjects exhibiting multi-organ involvement with ages ranging from 53 to 77 years, consistent with the peak age of disease onset (**Supplementary Data**). The purified fractions encompassed (i) Th effector-memory (T_EM_) precursors (CCR7⁻ CD45RA⁻ SLAMF7⁻) and (ii) SLAMF7⁺ cells containing both the Th1K and Th1B populations. Sorted subsets were processed in independent reactions to facilitate an unambiguous assessment of clonotypic connectivity between the SLAMF7⁺ and SLAMF7⁻ compartments. Post-QC, 106,578 high-quality single-cell transcriptomes were retained for analysis. Dimensionality reduction via PCA and graph-based clustering resolved transcriptionally distinct states, including discrete GZMK⁺ and GZMB⁺ populations, alongside a GZMK⁺ GZMB⁺ dual-expressing intermediate (Th1KB), across both the CD4⁺ and CD8⁺ T cell lineages (**Figure 2A, Figure S2A**). The resulting clusters showed high concordance with our flow cytometric gating strategy, validating this analytical framework. While the UMAP projection revealed modest phenotypic heterogeneity between subjects, one individual exhibited a particularly expanded Th1KB population (**Figure S2B**). Consistent with our sorting strategy, >95% of cells in the Th1K cluster were derived from the SLAMF7⁺ gate (**Figure S1C and Figure S2C**). Each cluster was defined by a unique transcriptional program, characterized by specific patterns of granzymes, transcription factors, chemokine receptors, and costimulatory molecules (**Figure 2B,C and Figure S2D**). Across both CD4⁺ and CD8⁺ lineages, *TCF7* expression peaked in the non-cytotoxic T_EM_ cluster and underwent progressive reduction along the GZMK-to-GZMB differentiation axis, while *TBX21* and *RUNX3* levels steadily increased (**Figure 2C,D**). *EOMES* was upregulated in Th1K cells (**Figure 2C**). Expression of *PRF1, GNLY, CX3CR1, ZEB2,* and *ZNF683* was categorically restricted to the terminal Th1B subset. While *GZMM* was detectable across all Th subsets, peaking in Th1B cells, *GZMA* was co-expressed by both Th1K and Th1B cells, and *GZMH* was selectively enriched in the Th1B population (**Figure 2D, Figure S2D**). Furthermore, *IFNG-AS1* served as a distinctive signature of GZMK⁺ T cells in both lineages, with its highest expression observed in Th1K cells (**Figure 2C & Figure S2D**). This lncRNA, situated upstream of the *IFNG* locus, is a known regulator of *IFNG* transcription, suggesting that Th1K and Th1B cells utilize distinct regulatory mechanisms to control IFN-γ production ^30^. These transcriptional dynamics suggest a progressive differentiation from T_EM_ precursors to granzyme-positive effector cells across a trajectory that is preserved across both CD4⁺ and CD8⁺ T cell lineages.

**Figure 2:**
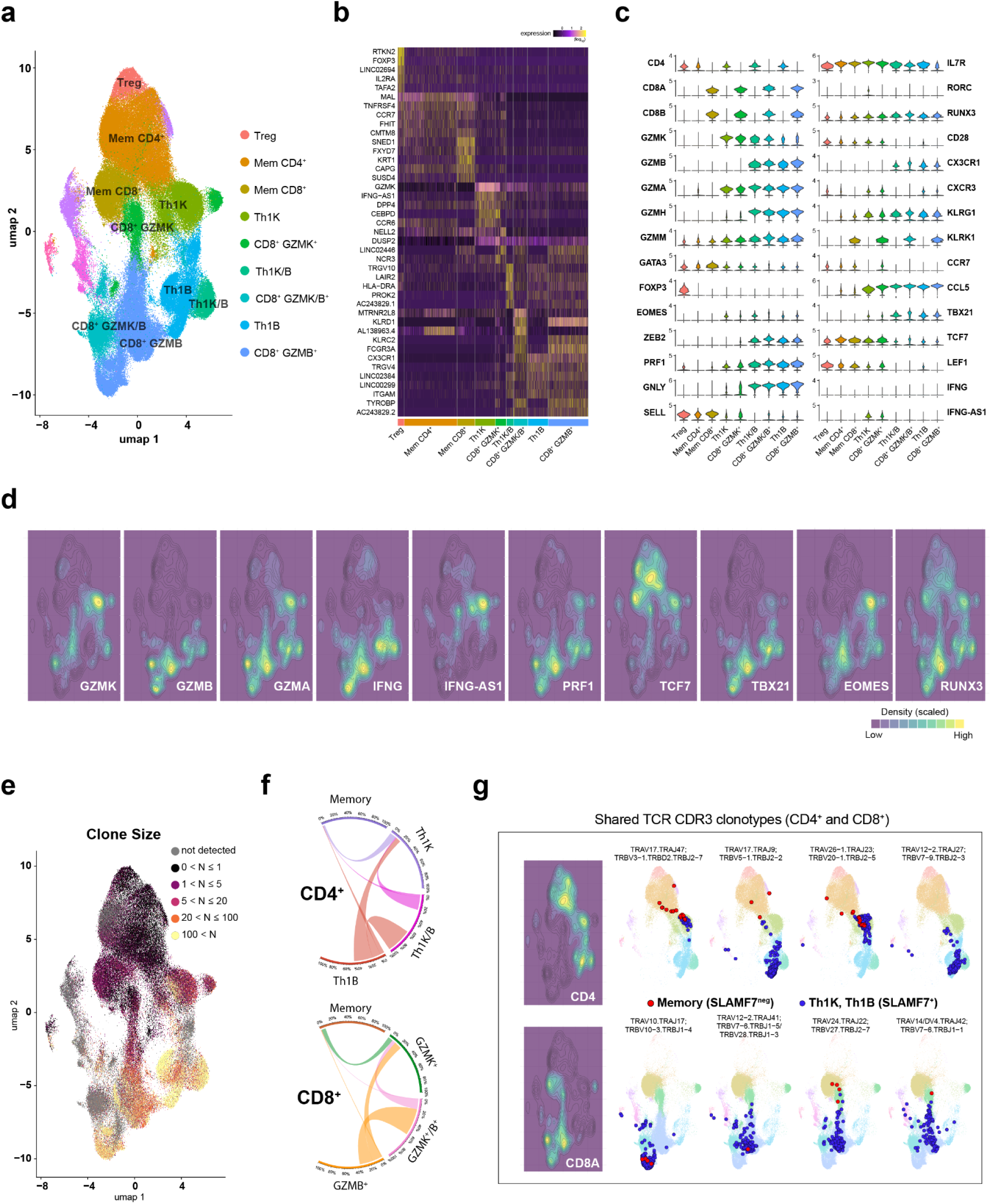
Single-cell transcriptomic and clonotypic analysis resolves a Th1-to-Th1K-to-Th1B differentiation trajectory. **a,** UMAP projection of 106,578 high-quality single-cell transcriptomes, comprising effector-memory T cells (CCR7⁻ CD45RA⁻) including both SLAMF7⁻ and SLAMF7⁺ populations, which encompass GZMK⁺ and GZMB⁺ CD4⁺ and CD8⁺ cytotoxic T lymphocyte subsets from five patients with IgG4-RD. **b,** Heatmap showing the top five most highly expressed genes in each cluster. **c,** Violin plots show the gene expression distributions of selected genes across the defined clusters. **d,** UMAP visualization of selected gene expression patterns using the same coordinates as in **a**. Black contour lines representing cell density are overlaid on density heatmaps of gene expression. **e,** UMAP projection as in **a**, with cells colored according to TCR clone size. **f,** Map of TCR clonotype connectivity depicting the proportion of cells with shared TCR clonotypes between memory and Th1K or Th1B T cell subsets (GZMK⁺, GZMK⁺/GZMB⁺ or GZMB⁺) within both CD4⁺ and CD8⁺ lineages. TCR clonotypes were assigned based on unique TCRβ CD3 sequences, supplemented by TCRα CDR3 sequences when available. **g,** Four representative clonotypes detected in both memory and cytotoxic T cell subsets for both CD4⁺ and CD8⁺ lineages are shown. CD4⁺ and CD8⁺ Memory (SLAMF7⁻, red) and cytotoxic (SLAMF7⁺, blue) subsets, as inferred by CITE-seq markers, are indicated by color.

Integrative TCR repertoire profiling revealed the clonal dynamics governing these populations, providing insights into the human Th1 differentiation trajectory. We identified significant clonal expansion within both Th1K and Th1B subsets, with terminal Th1B populations exhibiting the most pronounced expansion **(Figure 2E)**. In contrast to these expanded effector states, non-cytotoxic CD4⁺ T_EM_ cells maintained high clonal diversity, though rare SLAMF7⁻ GZMK⁻ cells shared specific clonotypes with both GZMK⁺ and GZMB⁺ T cells **(Figure 2F)**. This pattern of clonal connectivity was observed across both the CD4⁺ and CD8⁺ T cell lineages. Notably, a substantial portion of the Th1B pool shared CDR3 clonotypes with either the Th1K or Th1KB clusters, whereas the converse relationship was not observed. These findings suggest that a restricted subset of Th1K cells undergoes further clonal expansion and concurrent functional maturation into Th1B cells **(Figure 2F,G)**. Quantitative assessment of clonal overlap utilizing the Morisita–Horn index suggested a strong clonal overlap between the Th1K and Th1B compartments **(Figure S2E)**. Collectively, these clonotypic relationships delineate a stepwise differentiation axis extending from rare, diverse SLAMF7^Neg^ T_EM_ CD4⁺ precursors to moderately expanded Th1K intermediates, and ultimately to highly expanded, terminally differentiated Th1B clones. Consistent with this trajectory, Th1K cells readily upregulated GZMB following in vitro TCR stimulation under Th1-polarizing conditions. Activation with anti-CD3/CD28 for 48 h in the presence of IL-2, IL-7, IL-12, and IL-15, followed by a 48 h rest period, resulted in a 3- to 5-fold increase in GZMB expression, supporting a sequential differentiation model **(Figure S2F)**. Nevertheless, the presence of Th1B clones lacking identifiable clonal links suggests that either parallel differentiation directly from non-cytotoxic Th1 precursors may also occur, or may simply reflect limitations in the depth of sampling of the TCR repertoire from human blood. To more precisely define these regulatory transitions, we further characterized the underlying epigenetic landscape as detailed below.

To determine if the human Th1 differentiation axis is evolutionarily conserved, we interrogated available murine single-cell datasets. Analysis of single-cell transcriptomic profiling of ∼35,000 GP66-tetramer⁺ CD4⁺ T cells from LCMV-infected mice, as described by Andreatta *et al.*, revealed distinct LCMV-specific states including non-cytotoxic Th1 memory, GZMK⁺, and GZMB⁺ effectors, which were designated as Th1_memory, Eomes_HI, and Th1_Effector, respectively (**Figure S2G,H**) ^31^. Mirroring the dynamics observed in human T cells, *Tcf7* expression was highest in the Th1_memory cluster and repressed in the Th1_Effector (GZMB⁺) subset. While *Tbx21, Cxcr3,* and *Ifng* were detected across the LCMV-specific continuum, lineage-defining transcription factors followed state-specific patterns: *Eomes* was enriched in GZMK⁺ cells, and *Runx3* was upregulated in both Eomes_HI (GZMK⁺) and Th1_Effector (GZMB⁺) subsets. Furthermore, *Cx3cr1* was categorically restricted to the terminal Th1_Effector (GZMB⁺) population. These findings indicate that the Th1K and Th1B states are conserved features of the Th1 differentiation program.

### Targeted CpG methylation orchestrates the Th1K-Th1B transition

Human CD4⁺ CTL differentiation has been linked to changes in CpG methylation that impact transcriptional silencing ^32–34^. Inhibition of CpG methylation via in vitro 5-azacytidine treatment drives cytotoxic differentiation, while rodent models demonstrate that histone deacetylases 1 and 2 (HDAC1/HDAC2) act to constrain the acquisition of this effector state ^32^. To define the regulatory landscape orchestrating the Th1 differentiation trajectory, we performed whole-genome bisulfite sequencing (WGBS) on FACS-purified naïve (CD4⁺ CD45RA⁺ CCR7⁺), Th1K (CD4⁺ SLAMF7⁺ CD28⁺), and Th1B (CD4⁺ SLAMF7⁺ CD28⁻) populations from three IgG4-RD subjects, achieving ∼20× median coverage ^35^. We observed extensive global demethylation as cells progressed toward the Th1K and Th1B states **(Figure 3A)**. PCA of these methylomes resolved a sequential differentiation axis from naïve precursors through a stable Th1K state to terminal Th1B cells **(Figure 3B)**. Notably, Th1B effectors displayed a striking accumulation of hypomethylation canyons (HMRs >4,500 bp) **(Figure 3C)**. Our analysis resolved approximately 90,000 differentially methylated regions (DMRs) containing >= 5 differentially modified CpGs, including clusters proximal to canonical cytotoxic effector loci **(Figure 3D,E)**. Reflecting a global demethylation trend, >95% of identified DMRs underwent progressive demethylation along the Th1K-to-Th1B axis **(Figure 3D)**. These DMRs were distributed genome-wide, with lengths ranging from 60 to 1,000 bp **(Figure 3F,G)**. K-means clustering defined four distinct patterns: while most DMRs exhibited progressive demethylation, cluster 1 was uniquely characterized by progressive hypermethylation. Cluster 1 DMRs localized preferentially to transcription start sites (TSS) and were significantly enriched in CpG islands, promoters, and exons, suggesting focused regulation of cis-regulatory elements **(Figure S3A)**. Although most DMRs showed minimal correlation with the transcription of proximal genes, cluster 1 hypermethylation was tightly linked to gene expression dynamics **(Figure 3H)** and demonstrated significant enrichment for TCF1/LEF1 and ZFP57 binding motifs, further implicating the silencing of the TCF/LEF1 regulatory axis **(Figure 3I)**. Conversely, DMR clusters 2, 3, and 4 were enriched in intronic regions and long terminal repeats (LTRs), with cluster 4 also showing enrichment for short interspersed nuclear elements (SINEs). While typically silenced, the demethylation of LTRs and SINEs can activate cell-state specific transcriptional programs ^36^. Key effector loci (*PRF1, GNLY*, granzymes) underwent categorical demethylation, whereas the *TCF7, LEF1, CD28*, and *CD27* loci were marked by hypermethylated DMRs often situated within gene bodies **(Figure 3E & Figure S3B,C)**. Both *TCF7* and *LEF1* are epigenetically repressed and their shared binding motifs are focally hypermethylated, silencing this axis at the level of the factors and of the sites they act on, and implying that neither paralog can compensate for loss of the other. The methylation of *CD28* and *CD27* loci correlated with the loss of both mRNA and surface protein **(Figure 3E)**. Complex regulation was observed at the *CX3CR1* and *CCR7* loci, which contained both hyper- and hypomethylated DMRs. Regions that demethylated during differentiation (DMR cluster 2) were strongly enriched for AP-1 family motifs, including BATF, FOS, and JUNB **(Figure 3I)**. In mice, BATF and T-bet cooperatively drive the differentiation of CX3CR1⁺ cytotoxic effectors ^37^. The strong enrichment of JunB/AP-1 motifs in demethylated regions likely reflects a requirement for persistent TCR signaling for both Th1K and Th1B maturation ^38^. Genes linked to cluster 1 DMRs that are hypermethylated in Th1B cells showed significant enrichment for pathways governing helper T cell differentiation and genes linked to DMR clusters 2, 3, and 4 were enriched for calcium signaling and cytoskeletal organization **(Figure 3J)**. Collectively, these data demonstrate that the differentiation of human Th1 and Th1K into the terminally differentiated Th1B state is gated by CpG hypermethylation-mediated regulatory and transcriptional silencing of the TCF1/LEF1 axis.

**Figure 3:**
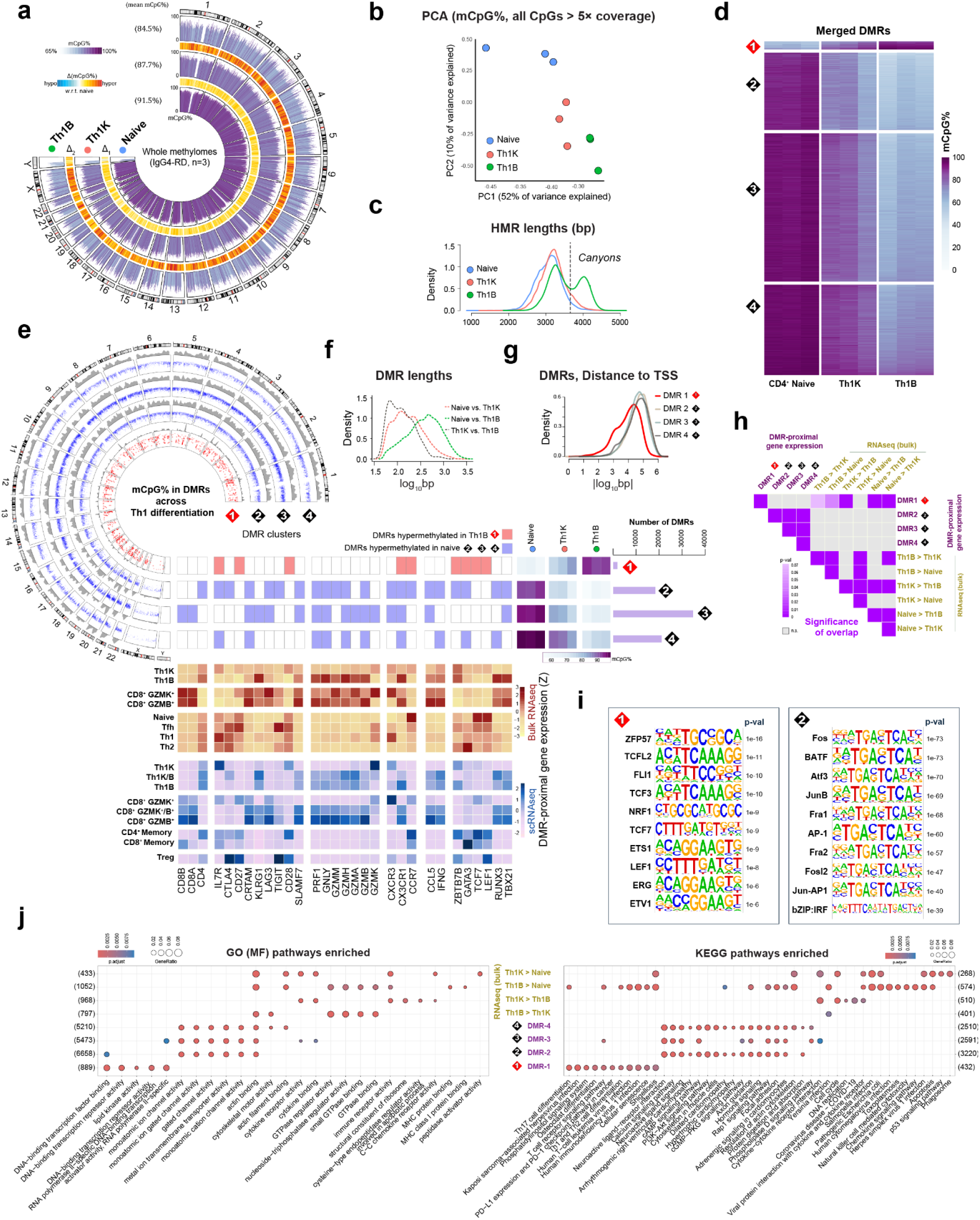
Global CpG methylation remodeling during human Th1 differentiation. **a,** Whole-genome methylomes of CD4⁺ naïve, GZMK⁺, and GZMB⁺ CD4⁺ T cells from three IgG4-RD subjects shown as average CpG methylation levels in 1 Mb bins. Interlaced circles (Δ_1_ and Δ_2_) depict differences in CpG methylation relative to naïve cells. **b,** PCA of genome-wide CpG methylation profiles across naïve, GZMK⁺, and GZMB⁺ CD4⁺ T cell subsets. CpG sites with >5× sequencing coverage were considered. **c,** Distribution of hypomethylated region (HMR) lengths for each subset, highlighting hypomethylation canyons in GZMB⁺ CD4⁺ T cells (>4,500 bp). **d,** Differentially methylated regions (DMRs) among naïve, GZMK⁺, and GZMB⁺ CD4⁺ T cells, grouped into four k-means clusters. **e,** Circos plot showing genome-wide distribution of DMRs by cluster, with selected DMR-proximal genes annotated. Pink indicates hypermethylation in GZMB⁺ T cells; blue in naïve cells. Concurrent gene expression from bulk and single-cell RNA-seq is shown. Bar plot depicts the number of DMRs per cluster. **f,** Pairwise DMR length distributions. **g,** Distance of DMR clusters from transcription start sites (TSS). **h,** Overlap analysis between DMR-proximal genes and genes differentially expressed among naive, Th1K and Th1B cells. **i,** TF-binding motifs enriched in DMR clusters 1 and 2, as determined by HOMER. Significance of enrichment is shown. **j,** Functional enrichment of DMR-proximal genes for each cluster. Gene Ontology:Molecular Function (GO:MF, left) and KEGG pathways (right) were analyzed with clusterProfiler (p < 0.05, q < 0.1, with Benjamini–Hochberg correction).

### Chromatin accessibility and enhancer RNA dynamics implicate *RORC* and *TBX21* in human CD4⁺ Th1 differentiation

The maturation of Th1K and Th1B cells is accompanied by extensive remodeling of the CpG methylome. To elucidate the underlying chromatin dynamics, we characterized chromatin accessibility patterns using ATAC-seq in FACS-purified Th1K and Th1B cells from five individuals with IgG4-RD. Our analysis resolved a multitude of genomic intervals with differentially accessible chromatin, including regions proximal to canonical cytotoxic effector loci such as *GZMB, GZMK, PRF1*, and *GNLY* **(Figure 4A)**. The median distance of these differentially accessible regions (DARs) from TSSs exceeded 1,000 bp, suggesting they represent distal enhancer elements **(Figure 4B)**. State-specific enrichment of transcription factor (TF) binding motifs was observed within these DARs **(Figure 4C)**. Specifically, genomic intervals preferentially accessible in GZMK⁺ CD4⁺ T cells were significantly enriched for ZEB1, ZEB2, TCF1, and LEF1 motifs, whereas DARs in the GZMB⁺ subset displayed enrichment for CTCF, TBX21, and EOMES motifs. The acquisition of accessibility at CTCF binding sites during the Th1K-to-Th1B transition suggests a potential reorganization of topologically associated domains (TADs), a phenomenon previously linked to terminal CD8⁺ effector differentiation ^39^. Such structural reorganization, coupled with the activation of focal cis-regulatory elements, likely orchestrates the induction of the cytotoxic transcriptional program as seen in murine CD8⁺ effector T cell differentiation ^39^. ZEB1 motifs were enriched in regions with higher accessibility in Th1K cells, mirroring the preferential expression of *ZEB1* in this subset, while *ZEB2* was categorically restricted to the Th1B population **(Figure S2D)**. Furthermore, while TCF1 and LEF1 recognize overlapping motifs, their cognate binding sites were enriched in regions undergoing chromatin closure in Th1B cells. This coincides with the multi-layered transcriptional and epigenetic silencing of the *ZEB1, TCF7*, and *LEF1* loci in terminally differentiated Th1B cells **(Figure 3E & Figure S2D)**. Functional enrichment analysis revealed that genes associated with Th1, Th2, and Th17 differentiation were proximal to these DARs, suggesting that Th1K and Th1B cells may utilize shared regulatory programs during their functional maturation **(Figure 4D)**.

**Figure 4:**
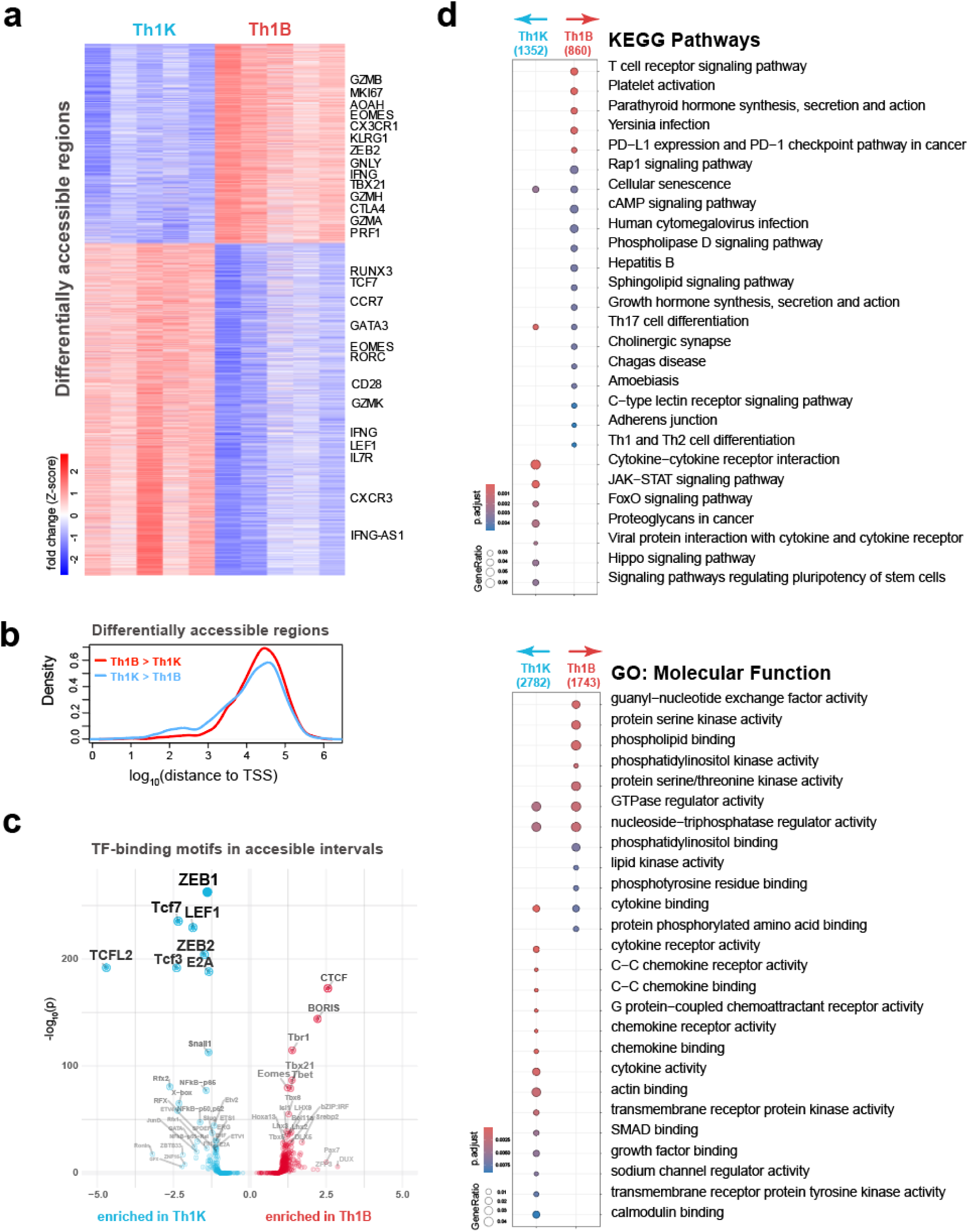
Th1K- and Th1B-specific accessible chromatin is enriched for specific TCF7/LEF1, TBX21, EOMES and CTCF motifs. **a,** Differentially accessible regions (DARs) were identified using EBseq (PPDE > 0.9). **b,** Histogram showing the distribution of the distances between TSSs and DARs more accessible in Th1K or Th1B cells. **c,** TF motif enrichment analysis of DARs in GZMK⁺ versus GZMB⁺ CD4⁺ T cells was performed using HOMER, with GZMB⁺ peaks used as background for GZMK⁺ DARs and vice versa. Enriched motifs are plotted by fold enrichment vs statistical significance. **d,** KEGG pathways and Gene Ontology Molecular Function (GO:MF) terms enriched among genes located near differentially accessible ATAC-seq intervals.

To identify active enhancers, we focused on regions of accessible chromatin marked by bidirectionally transcribed enhancer RNA (bt-eRNA), a hallmark of active enhancers ^40^. Using the recently described ReapTEC pipeline, we leveraged the 10x 5’ single-cell platform together with 150 bp paired-end sequencing to capture 5’ termini of transcripts. This enabled systematic filtering of reads carrying non-templated G residues at 5’ termini, pinpointing TSSs that mapped to bona fide 7mG-capped transcripts (**Figure 5A**) ^41^. TSSs situated within 300 bp of annotated protein-coding gene start sites were excluded; the remaining TSSs were designated as eRNAs if they intersected with known cis-regulatory elements from ENCODE CD4⁺ T cell datasets or our CD4⁺ T cell ATAC-seq profiles. Single cell bt-eRNA transcripts from non-cytotoxic CD4⁺ memory, Th1K, and Th1B subsets were subsequently aggregated at the population level, facilitating a high-resolution comparison of enhancer activity across the Th1 differentiation program (**Figure 5B**). Genes proximal to differentially expressed bt-eRNAs exhibited a significant overlap with those undergoing transcriptional reprogramming during Th1K or Th1B differentiation (**Figure 5C**). The spatial distribution of bidirectionally transcribed enhancers relative to the nearest TSS followed a bimodal pattern, mirroring the distribution of DARs between Th1K and Th1B while also exhibiting a secondary enrichment closer to TSSs (**Figure 4B**, **Figure S5A**). bt-eRNA clusters were consistently enriched for promoters, exons, introns, CpG islands, and retrotransposable elements (LINEs and SINEs), with no substantial variation in genomic annotations between clusters (**Figure S5B**). Chromatin accessibility dynamics during Th1 differentiation were tightly linked to the transcriptional programs of Th1K and Th1B cells (**Figure 5C**). Notably, differentially expressed bt-eRNAs showed a strong association with genes in DMR cluster 1, which undergo focal hypermethylation in Th1B cells, suggesting an enrichment for methylation-sensitive enhancer elements (**Figure 5C**).

**Figure 5:**
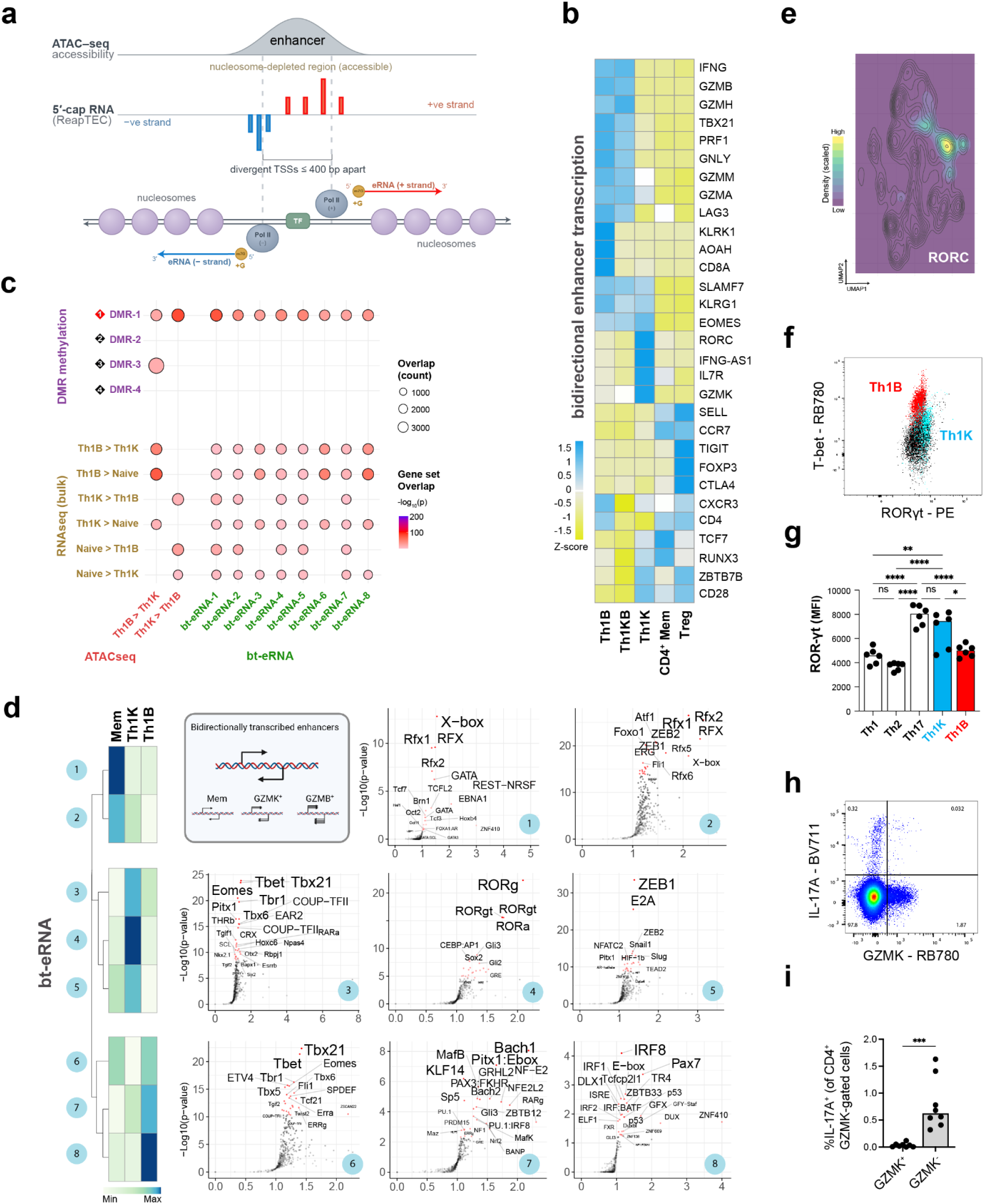
Bidirectional eRNA transcription distinguishes RORC- and TBX21-associated programs in human Th1 differentiation. **a,** At an active enhancer, a nucleosome-depleted and accessible region flanked by positioned nucleosomes supports bidirectional RNA Pol II initiation from two closely spaced transcription start sites (400 bp apart), generating short, 5′-capped, non-polyadenylated eRNAs from the plus and minus strands. Using 150 bp paired-end sequencing of 10x 5′ capture libraries and the ReapTEC pipeline, bidirectionally transcribed enhancers are identified as divergent capped 5′ ends, marked by a terminal non-templated G, that overlap ATAC-seq accessible regions. **b,** Heatmap of bt-eRNA transcription for selected genes. **c,** Overlap among gene sets: (i) genes proximal to DARs in GZMK⁺ versus GZMB⁺ CD4⁺ T cells, (ii) genes nearest to differentially transcribed bt-eRNAs across memory, GZMK⁺, and GZMB⁺ CD4⁺ T cells, (iii) genes differentially expressed between naïve, GZMK⁺, and GZMB⁺ CD4⁺ T cells, and (iv) genes proximal to DMRs. Pairs of gene sets with significant overlap (p < 0.01) are shown as circles, colored by –log_10_ p-value and sized by the number of overlapping genes. **d,** Bidirectionally transcribed enhancers identified in CD4⁺ memory, GZMK⁺, and GZMB⁺ CD4⁺ T cells using the ReapTEC pipeline applied to single-cell transcriptomic data from 10X 5’ libraries. The enhancers were grouped into eight k-means clusters based on the intensity of bidirectionally transcribed enhancer RNA (bt-eRNA) expression, indicative of enhancer activity. Transcription factor binding motifs enriched in each differentially transcribed bt-eRNA cluster relative to all other bt-eRNA clusters were identified using HOMER, and are plotted by fold-enrichment vs. statistical significance. **e,** UMAP plot with same coordinates as in Figure 2a showing *RORC* expression density. **f,** Flow cytometry plot showing ROR-γt and T-bet protein expression in GZMK⁺ (cyan) and GZMB⁺ (red) CD4⁺ T cells. **g,** RORγt level in circulating CD4⁺ T cell subsets: conventional SLAMF7⁻ Th1 (CXCR3⁺), Th2 (CCR4⁺) and Th17 (CCR6⁺), and SLAMF7⁺ Th1K (GZMK⁺) and Th1B (GZMB⁺) (n = 6 donors, one-way ANOVA with correction for multiple comparisons). **h-i,** Expression of IL-17A and GZMK in CD4⁺ T cells from IgG4-RD patients restimulated with PMA and ionomycin (n=8 biological replicates). Representative flow cytometric plot (**h**) and frequency of IL-17A⁺ cells compared between CD4⁺ GZMK⁺ and GZMK⁻ populations (Mann-Whitney U) (**i**). ns=not significant, *p < 0.05, **=p<0.01,***=p<0.001, ****=p<0.0001.

Analysis of TF-binding motifs in bt-eRNA loci provides an integrative map that defines the active enhancer landscape and associated TF networks governing human Th1 maturation. We identified two non-overlapping bt-eRNA clusters enriched for T-bet and EOMES motifs with discrete expression dynamics: cluster 6 is bidirectionally transcribed in both non-cytotoxic CD4⁺ memory and Th1B cells, whereas cluster 3 is selectively transcribed in Th1K cells (**Figure 5D**). These findings imply that while T-bet levels progressively increase along the Th1 axis, T-bet exerts state-specific control of active enhancers. The acquisition of accessibility at CTCF sites in Th1B cells may drive a reorganization of TADs, causing enhancers shared with memory precursors to respond differently within an altered chromatin architecture. We also resolved a specific bt-eRNA cluster (cluster 1) restricted to non-cytotoxic memory CD4⁺ T cells, which was highly enriched for X-box and Rfx motifs, known regulators of MHC-II transcription ^42^. The bt-eRNAs selectively active in Th1K cells were strikingly enriched for RORC binding motifs (**Figure 5D**), suggesting this transcription factor may orchestrate the regulatory program of this Th1 differentiation state. *RORC* transcripts were enriched in Th1K cells and intracellular protein staining confirmed that Th1K cells co-express RORγt and T-bet (**Figure 5E,F**). RORγt expression in Th1K cells was indistinguishable from that in CCR6⁺ RORγt⁺ Th17 cells in the majority of samples (**Figure 5G**). Yet, Th1K cells fail to produce IL-17A upon PMA/ionomycin stimulation (**Figure 5H,I**). Instead, Th1K cells selectively upregulated *IL17RE,* the specific receptor for epithelial-derived IL-17C ^43^, suggesting that Th1K effectors may be responsive to epithelial-derived signals, such as IL-17C, consistent with their recruitment to inflamed tissue sites (**Figure S2D**).

### IFN-γ and GZMK production is suppressed by RORγt inhibition in *in vitro* differentiated Th1K cells

RORC binding motifs were enriched in active enhancers with Th1K-specific bt-eRNA transcription. *RORC* transcripts identified by scRNAseq in Th1K cells originated exclusively from transcription initiation at the TSS corresponding to the ROR-γt isoform (**Figure 6A**). To study the contribution of RORγt to Th1K differentiation and function, we developed an *in vitro* Th1K differentiation system **(Figure 6B)**. We found that culturing magnetic bead selected CD4⁺ T cells in a Th1-polarizing cytokine cocktail with soluble IL-2, IL-7, IL-12, IL-15 and IL-21, repeated TCR stimulation (anti-CD3 and anti-CD28 antibodies), and anti-IL4 and anti-IL17 to limit Th2 or Th17 skewing resulted in the generation of Th1K-like cells after 5 days of culture **(Figure 6C)**. Because TCR triggering released the entire cellular GZMK pool into the medium, purified GZMK⁺ T cells could not be isolated by intracellular staining and flow cytometry. Secreted GZMK protein was therefore measured by ELISA and IFN-γ production was quantified by both ELISA and intracellular flow cytometry. Pharmacologic inhibition of RORγt with GSK805 resulted in impaired GZMK **(Figure 6D)** and IFN-γ production (**Figure 6E,F**). Importantly, viability was not impacted by GSK805 (**Figure S6A**).

**Figure 6:**
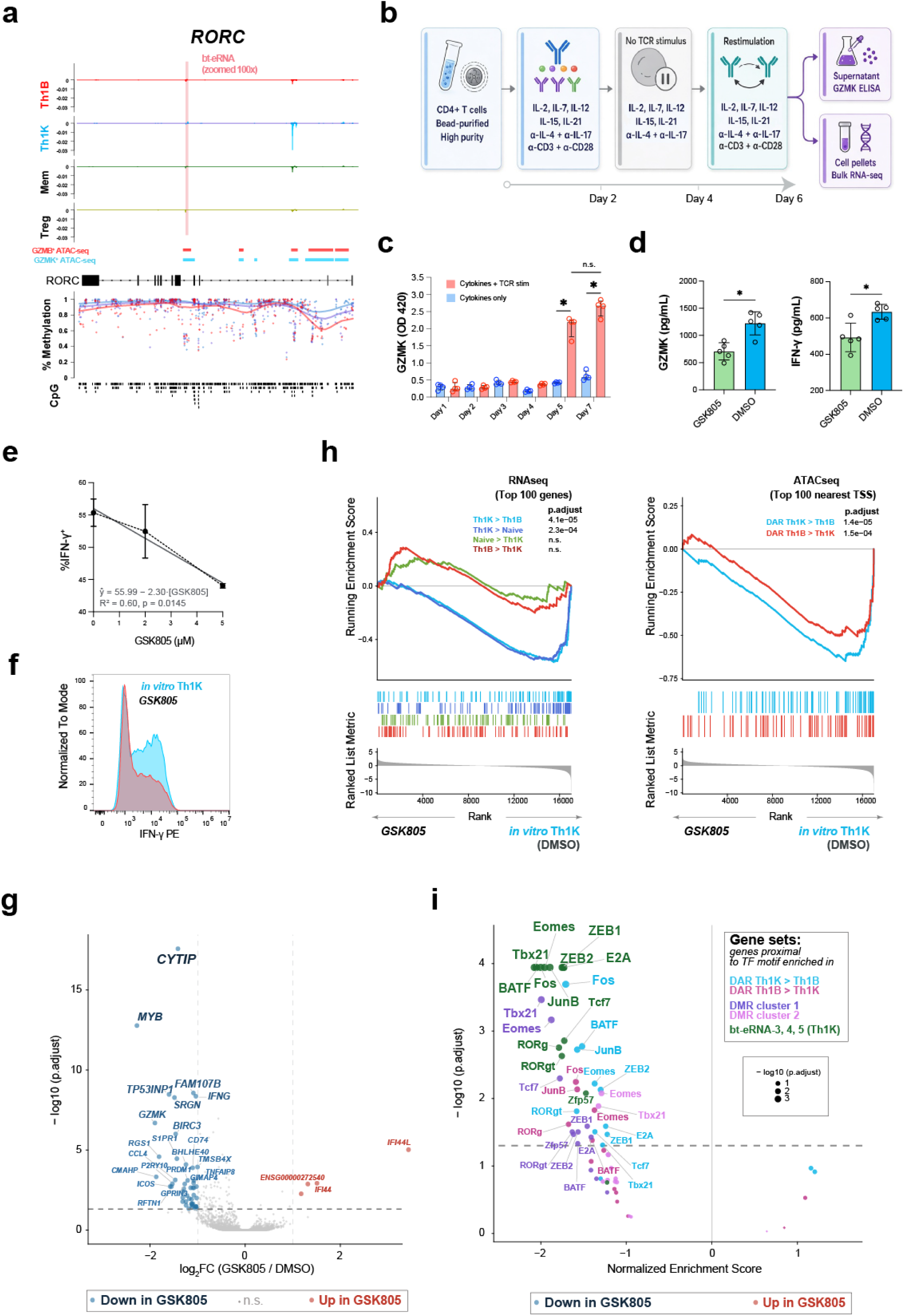
RORγt is required for IFN-γ and GZMK production by Th1K cells. **a,** Genomic tracks displaying transcription initiation, chromatin accessibility and CpG methylation at the *RORC* locus. Transcription initiation events at gene TSSs and enhancers are displayed on the positive and negative strands with signals shown above and below the axis, respectively. Bidirectionally transcribed enhancers are zoomed in and highlighted with pink boxes. Transcription initiation data from Th1K CD4⁺ T cells, Th1B⁺ CD4⁺ T cells, memory CD4⁺ T cells, and regulatory T cells (Tregs) defined by single cell RNA-Seq clusters is depicted. Chromatin accessibility (ATAC-seq) tracks are shown for GZMK⁺ and GZMB⁺ CD4⁺ T cells. CpG methylation profiles from naïve CD4⁺ T cells, Th1K and Th1B cells. Differentially methylated regions (DMRs) are indicated in blue. **b,** Bead purified CD4 T cells were cultured *in vitro* in IL-2, IL-7, IL-12, IL-15 and IL-21 as well as anti-CD3, anti-CD28, anti-IL4 and anti-IL17 antibodies for 48 hours, then allowed to rest in the same cytokine-antibody cocktail without TCR stimulation for 48 hours, followed by a continued incubation in the same activation cocktail for an additional 48 hours with refreshed anti-CD3 and anti-CD28. **c,** GZMK in the supernatant from the *in vitro* culture system described above quantified by ELISA. **d,** GZMK and IFN-γ protein levels in control and GSK805-treated cultures (5 μM, added on day 1) measured by ELISA at day 6 of *in vitro* Th1K differentiation. **e,** Dose-dependent reduction of %IFN-γ⁺ cells during in vitro Th1K differentiation from naive CD4⁺ T cells by GSK805 (n = 3 per dose; mean ± SD shown. Linear regression on all replicates). Representative of two independent experiments. **f,** Intracellular IFN-γ flow-cytometric staining of control versus RORγt inhibitor-treated Th1K cells. **g,** Volcano plot of differentially expressed genes from bulk RNA-seq of RORγt inhibitor-treated Th1K cells. **h,** The top 100 genes upregulated or downregulated in pairwise bulk RNA-Seq data comparisons among naive, GZMB⁺, and GZMK⁺ CD4⁺ T cells, as well as genes with TSSs nearest to the top 100 differentially accessible peaks between GZMK⁺ and GZMB⁺ CD4⁺ T cells were compiled into gene sets. Gene set enrichment analysis (GSEA) was then performed on a list of genes (pre-ranked by Wald statistic) derived from bulk RNA-Seq data comparing in vitro differentiated CD4⁺ GZMK⁺ T cells treated in the presence of GSK805 vs. DMSO vehicle control. Adjusted p-values for enriched gene sets are shown. **i,** Gene sets were defined by compiling genes with TSSs located within 10,000 bp of selected TF motifs enriched in (i) differentially accessible ATAC-seq peaks, (ii) differential methylation clusters DMR-1 and DMR-2, or (iii) the differentially expressed bt-eRNA cluster-3, 4 and 5, and tested for enrichment using GSEA on gene lists pre-ranked by their expression in in vitro differentiated CD4⁺ GZMK⁺ T cells treated in the presence of GSK805 vs. DMSO vehicle control.

Bulk RNA-seq of viable GSK805-treated versus vehicle-treated in vitro differentiated Th1K cells confirmed broad downregulation of the Th1K transcriptional program, including IFNG, GZMK, SRGN and CCL4 (**Figure 6G**). Gene set enrichment analysis showed significant enrichment of the Th1K signature among genes downregulated by GSK805 treatment, both relative to Th1B and relative to naive cells (**Figure 6H**). Gene sets defined by differential chromatin accessibility between Th1K and Th1B cells were also enriched among genes downregulated by RORγt inhibition (**Figure 6H**). Extending this analysis to motif-stratified gene sets, we compiled genes whose TSSs lie within 10 kb of selected TF-binding motifs enriched in (i) ATAC-seq peaks differentially accessible between Th1K and Th1B cells, (ii) differential methylation clusters DMR-1 and DMR-2, or (iii) Th1K-specific bt-eRNA clusters 3–5, and tested these sets by GSEA on genes pre-ranked by expression after GSK805 versus vehicle treatment of in vitro–differentiated CD4⁺ GZMK⁺ T cells (**Figure 6I**). Motifs used to stratify these intervals were chosen because they were enriched at genomic loci that undergo epigenetic remodeling during Th1K differentiation (**Figures 3**-**5**). Gene sets constructed from proximity to intervals bearing unrelated TF-binding motifs did not overlap, indicating that these motifs occupy distinct genomic intervals (**Figure S6B**). Genes in the vicinity of active enhancers, marked by bt-eRNA transcription, including those bearing RORγt or RORγ motifs, were significantly enriched by GSEA among GSK805-downregulated genes. These findings indicate that RORγt is required for optimal IFN-γ and GZMK output specifically in the Th1K compartment, linking *RORC* activity to the dominant type 1 effector program of this intermediate state. Motifs for the T-box factors EOMES and TBX21, the AP-1 family members BATF, FOS and JUNB, and the E-box–binding factors E2A, ZEB1 and ZEB2 showed a similar pattern of enrichment across DARs, DMRs and Th1K bt-eRNA clusters (**Figure 6I**). Given that these motifs occupy distinct genomic intervals, their cooperative effect on gene expression likely depends on 3D chromatin interactions that co-localize regulatory elements bearing distinct motifs at shared target genes.

### TCF1 re-expression induces de-differentiation of Th1B cells into the Th1K state

Genomic intervals undergoing epigenetic remodeling along the Th1K-to-Th1B differentiation axis were significantly enriched for binding motifs of TCF1, T-bet, EOMES, BATF, and AP-1 family members (FOS, JUN), as well as CTCF (**Figures 3I, 4C**). While *RORC* exhibited stable epigenetic features despite modest transcriptional shifts, both *TBX21* and *TCF7* underwent profound reprogramming of their expression and chromatin landscapes (**Figure 7A**). Binding sites for BATF and AP-1 (FOS, JUNB) were prominently enriched in DMR cluster 2 and demethylated across both Th1K and Th1B subsets, likely reflecting persistent TCR and costimulatory signaling; however, these TFs appear necessary but insufficient to drive the Th1K to Th1B transition. Furthermore, while *TBX21* expression increased progressively, it was not restricted to a discrete state of CD4⁺ Th1 maturation. In striking contrast, the *TCF7/LEF1* regulatory axis underwent coordinate repression during the Th1K to Th1B transition, characterized by focal hypermethylation and chromatin closure of *TCF7* and its paralog *LEF1,* as well as CpG hypermethylation of DMR cluster 1 genomic intervals enriched in binding motifs of TCF1 and LEF1 diverging from the global demethylation trend (**Figures 3, 4 & Figure S7A**).

**Figure 7:**
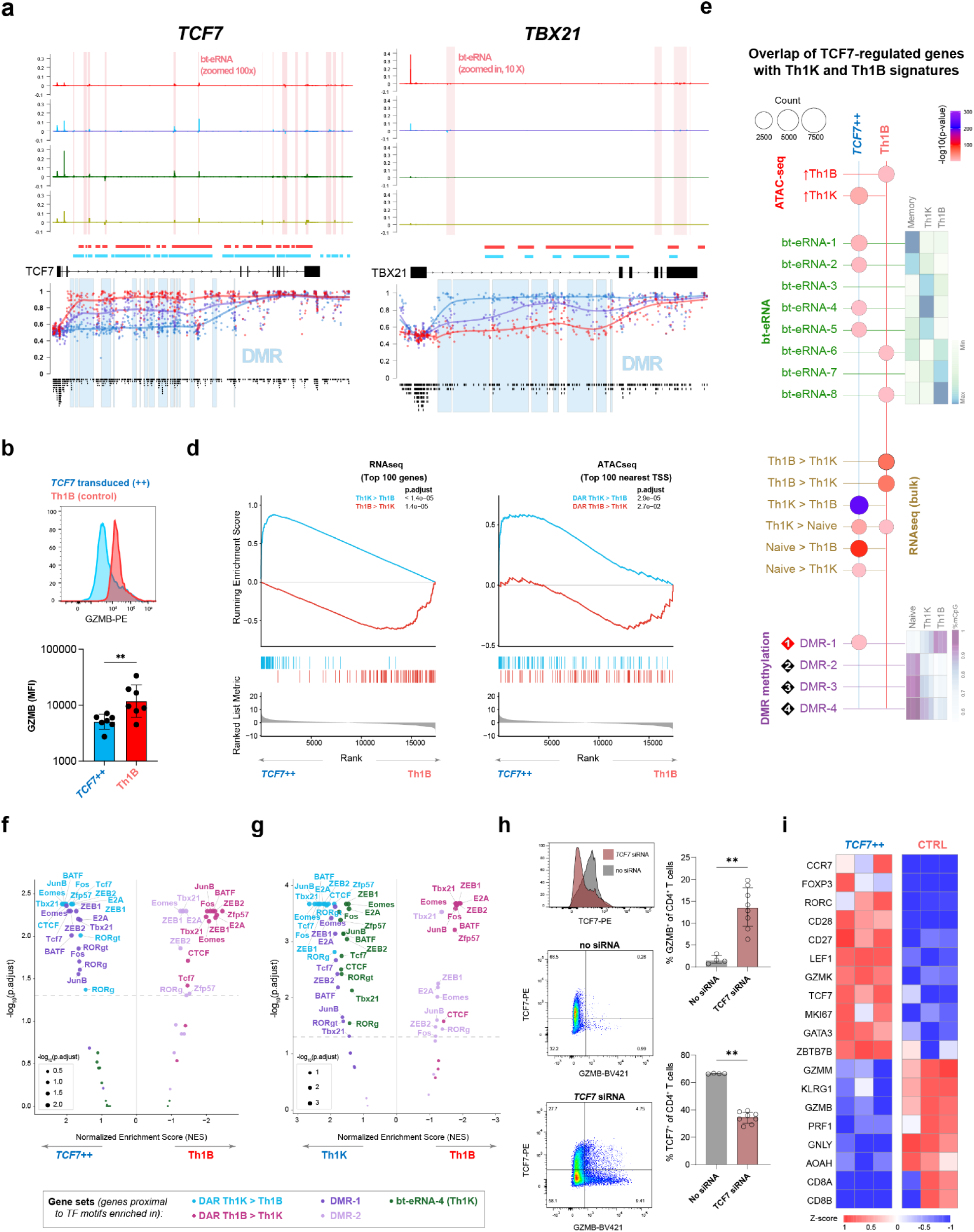
Lentiviral TCF7 re-expression reprograms Th1B cells to the Th1K transcriptional state. **a,** Genomic tracks displaying transcription initiation, chromatin accessibility and CpG methylation at *TBX21* and *TCF7* loci. Plotting schemes follow the pattern in Figure 6a. **b,** Lentiviral transduction of *TCF7* or control vector into SLAMF7⁺CD28^low^ CD4⁺ T cells, activated for 24 h with anti-CD3/CD28 beads, cultured in IL-2, IL-7 and IL-15, and assayed for GZMB expression by flow cytometry at 72 h. **c,** GZMB expression in control and *TCF7*-transduced CD4⁺ T cells (mean ± SD, Student’s t-test, n = 7, **=p<0.01). **d,** The top 100 genes upregulated or downregulated in bulk RNA-Seq data from Th1B and Th1K cells, as well as genes with TSSs closest to the top 100 differentially accessible peaks between Th1B and Th1K cells were compiled into gene sets. These gene sets were then tested for enrichment using GSEA on a pre-ranked list of genes (ranked by Wald statistic) derived from bulk RNA-Seq data comparing *TCF7*-transduced Th1B cells (TCF7++) to Th1B cells transduced with an empty vector control. Adjusted p-values for enriched gene sets are shown. **e,** Overlap between genes selectively expressed (DESeq2 FDR < 0.05) in control vs. *TCF7*-transduced GZMB⁺ T cells and (i) genes proximal to differentially accessible ATACseq peaks, (ii) genes closest to bt-eRNAs differentially transcribed between memory, GZMK⁺ and GZMB⁺ CD4⁺ T cells, (iii) differentially expressed genes between naive CD4⁺, GZMK⁺ CD4⁺ T cells and GZMB⁺ CD4⁺ T cells and (iv) genes proximal to DMR clusters. Pairs of gene sets with significant overlap (p < 0.01) are shown as circles, colored by –log_10_ p-value and sized according to the number of genes in the overlapping set. **f-g,** Gene sets were defined by compiling genes with TSSs located within 10,000 bp of selected TF motifs enriched in (i) differentially accessible ATAC-seq peaks, (ii) differential methylation clusters DMR-1 and DMR-2, or (iii) the differentially expressed bt-eRNA clusters 3, 4 and 5, and tested for enrichment using GSEA on gene lists pre-ranked by their expression in (**f**) GZMB⁺ CD4⁺ T cells transduced with *TCF7* vs. empty vector control or (**g**) CD4⁺ GZMK⁺ T cells vs. CD4⁺ GZMB⁺ T cells. **h,** GZMB⁺ CD4⁺ T cells differentiation and TCF7 knockdown in CD4⁺ T cells via mechanoporation-delivered anti-*TCF7* siRNA assessed by flow cytometry after 72 h of anti-CD3/CD28 + IL-2 stimulation (n=8) vs. no-siRNA controls (n=4). Mann-Whitney U, **=p<0.01 **i,** Heatmap of expression of selected differentially expressed genes in control vs. *TCF7*-transduced CD4⁺ T cells (n =3).

We analyzed the genomic occupancy of TCF1 using CUT&Tag profiling on CD4⁺ T cells activated in vitro under Th1-polarizing conditions (anti-CD3/CD28, IL-2, IL-7, IL-12, IL-15, anti-IL-4, and anti-IL-17). Cells stimulated with PHA and IL-2 in the absence of polarizing signals were used as a negative control. We observed that TCF1 recruitment to the *GZMK* locus was significantly more pronounced in the Th1 context, reinforcing the role of TCF1 as a critical regulator of *GZMK* transcription (**Figure S7B**). Based on the identification of TCF1 binding at the *GZMK* locus and the categorical epigenetic silencing of the *TCF7* regulatory axis during differentiation, we sought to functionally validate its contribution to the Th1K program. *TCF7* was reintroduced into FACS-purified Th1B cells from healthy donors by lentiviral transduction. Isolated CD4⁺ CD28^neg^ SLAMF7⁺ cells were activated with anti-CD3/CD28 beads and a cytokine cocktail (IL-2, IL-7, IL-15) for 24 h prior to transduction with either *TCF7*-encoding or control lentiviral vectors, with functional readouts obtained via flow cytometry at 72 h. *TCF7*-transduced Th1B cells displayed a marked downregulation of GZMB protein relative to controls (**Figure 7B,C**), despite equivalent transduction efficiencies (**Figure S7C,D**). Comprehensive transcriptomic profiling of viable *TCF7*-transduced Th1B cells at 72 h revealed a widespread reprogramming of the gene regulatory network (**Figure 7D,E**). Forced *TCF7* expression in terminally differentiated Th1B cells effectively reactivated the Th1K gene signature while concurrently repressing the Th1B program. Genes proximal to DARs characteristic of the Th1K state significantly overlapped with genes upregulated in *TCF7*-transduced cells compared to vector controls (**Figure 7E**). Furthermore, genes typically enriched in naïve CD4⁺ T cells were moderately induced, consistent with the constitutive expression of *TCF7* in progenitor states. The cohort of genes most affected by TCF1 re-expression significantly overlapped with loci undergoing focal hypermethylation in the Th1B subset, as well as genomic intervals exhibiting state-specific chromatin accessibility and enhancer RNA transcription along the Th1 differentiation continuum (**Figure 7E**).

While distinguishing between endogenous and lentiviral *TCF7* transcripts was not feasible, the *TCF7*-mediated re-expression of its paralog *LEF1*, which recognizes a highly similar DNA-binding motif, coupled with the proximity of TCF1/LEF1 motifs to both the *TCF7* and *LEF1* loci, suggests a feed-forward autoregulatory loop within the TCF1/LEF1 regulatory axis. To assess whether TCF1 modulates other critical transcriptional regulators along the human Th1 differentiation trajectory, we interrogated the expression of genes proximal to TF motifs that undergo epigenetic remodeling during Th1 differentiation, stratified by the presence of the selected TF-binding motifs specifically those for TBX21, ZEB1, E2A, ZEB2, EOMES, BATF, Zfp57, RORγt, and CTCF (**Figure 7F,G**). GSEA of genes pre-ranked by differential expression between *TCF7*-transduced and control Th1B cells revealed significant enrichment of the targets of BATF and AP-1 family members (FOS and JUNB) in *TCF7*-transduced Th1B cells (**Figure 7F**). Motifs for AP-1 family members and their target genes (BATF, FOS, JUNB) do not co-localize with TCF1 binding sites (**Figure S7E-I**) and exhibit divergent CpG methylation patterns (**Figure 3H**). These findings suggest a potential synergistic interaction mediated by alterations in genomic architecture, similar to observations in murine CD8⁺ T cells where Tcf1 represses lineage-inappropriate genes by maintaining genomic architecture ^44^. Similarly, GSEA of genes pre-ranked by differential expression between Th1K and Th1B cells revealed significant enrichment of gene sets proximal to DARs between Th1K and Th1B subsets bearing binding motifs for EOMES, ZEB2, and TBX21 (**Figure 7G**). Interestingly, these results suggest that EOMES, ZEB2, and TBX21 are expressed and active in both Th1K and Th1B populations, yet they act on non-overlapping enhancer repertoires (**Figure 7G**, **Figure S7E-I**). This differential enhancer usage, likely facilitated by changes in dynamic CTCF sites, enables the three transcription factors to drive discrete subset-specific gene expression programs underlying the functionally distinct Th1K and Th1B states. *TCF7* silencing in primary human PBMCs via mechanoporation of anti-*TCF7* siRNA significantly promoted terminal Th1B differentiation compared to no-siRNA controls following 72 h of anti-CD3, anti-CD28 and IL-2 stimulation (**Figure 7H**). Taken together, these data elucidate the regulatory logic of human Th1 differentiation and establish that the repression of the TCF1 transcriptional axis is the gatekeeper for terminal Th1B differentiation. TCF1 fundamentally controls the expression of cytotoxic effectors, including *PRF1, GZMK*, and *GZMB*, alongside essential signaling and regulatory loci such as *CD28, CD27, TCF7, LEF1, RORC,* and *ZBTB7B* (**Figure 7I**).

### GZMK⁺ CD4⁺ T cells are expanded in patients with IgG4-RD and HIV elite controllers

To evaluate the potential clinical significance of discrete granzyme-expressing CD4⁺ T cell states in human pathology, we quantified the frequencies of circulating GZMB⁺ and GZMK⁺ populations within the CD4⁺ and CD8⁺ T cell lineages in individuals with IgG4-RD and SSc. Across all cohorts, including healthy controls, the GZMK⁺, GZMK⁺ GZMB⁺, and GZMB⁺ subsets were significantly more prevalent as a proportion of the total lineage among CD8⁺ T cells compared to the CD4⁺ compartment **(Figures 8A,B)**; this included a GZMB⁺ GZMK⁺ dual-expressing population in CD8⁺ T cells, as previously reported ^45^. On average, cytotoxic effectors, defined by GZMK or GZMB expression, constituted approximately 60% of total CD8⁺ T cells, whereas they represented only ∼5% of the total CD4⁺ T cell pool ^45^. Notably, Th1K cells were significantly expanded in patients with IgG4-RD relative to both age-matched healthy donors and patients with SSc (**Figure 8B**, top left panel, **Figure S8A**). Conversely, neither Th1KB nor Th1B cells showed significant expansion in the IgG4-RD or SSc cohorts, although a subset of individuals across all groups displayed marked expansions of the Th1B population (**Figure 8B**, top right panel). All IgG4-RD patients presented with active, treatment-naïve disease. In the SSc cohort, Th1K cell frequencies did not correlate with disease duration or therapeutic status (**Figure S8B,C**). Within the CD8⁺ lineage, GZMK expression was consistently detected across cohorts, though levels were slightly attenuated in SSc patients (**Figure 8B**, lower left panel). Furthermore, CD8⁺ GZMB⁺ GZMK⁺ dual-positive T cells were enriched in IgG4-RD compared to SSc (**Figure 8B**, lower middle panel), while GZMB expressing CD8⁺ T cells were prevalent across all three cohorts. While complete sex-matching was precluded by the inherent male and female skewing of IgG4-RD and SSc respectively, our age-matched control cohort (55% male) revealed no significant sex-dependent variation in Th1K or Th1B frequencies among healthy donors (**Figure S8D)**. Because sex could not be matched across the disease cohorts, confirmation in a condition with a more balanced sex distribution, or with expanded enrollment of the under-represented sex in these cohorts, will be required. Because sex could not be matched across the disease cohorts, confirmation in a condition with a more balanced sex distribution, or with expanded enrollment of the under-represented sex in these cohorts, will be required. Finally, of the total 97 samples in **Figure 8B**, 12 had expansions of Th1K cells of greater than 4% and a Th1B cell population of less than 1%, providing further evidence that Th1K is a stable population.

**Figure 8:**
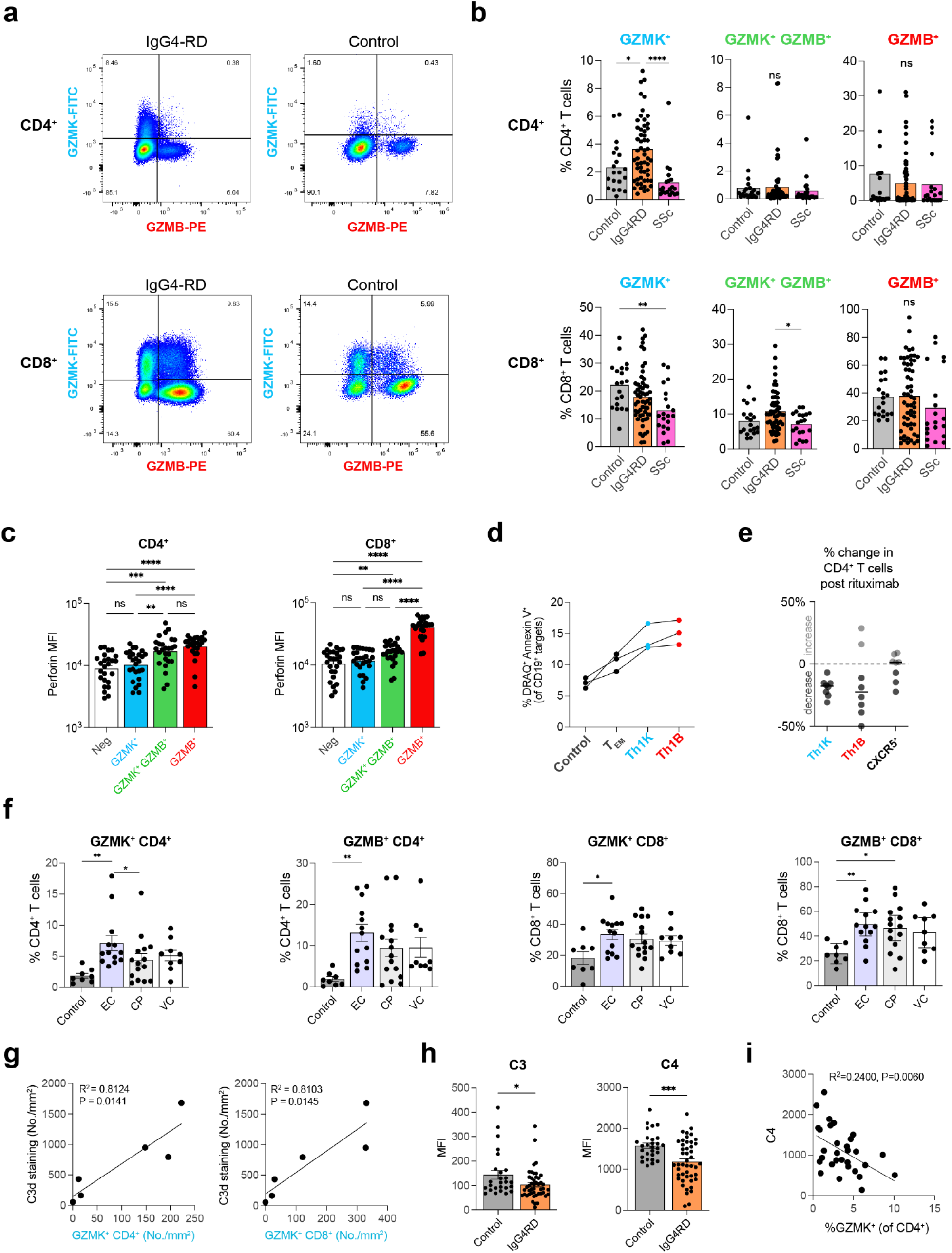
Th1K and Th1B expansions across autoimmune and infectious disease cohorts. **a,** Representative flow cytometric plots of intracellular GZMK and GZMB on CD4⁺ (top panel) and CD8⁺ T cells (bottom panel) from patients with IgG4-RD and healthy controls. **b,** Frequencies of GZMK⁺, GZMK⁺GZMB⁺ and GZMB⁺ CD4⁺ T cells (top panel) and CD8⁺ T cells (bottom panel) from PBMC samples from patients with IgG4-RD, SSc and age-matched healthy controls (mean). **c,** Mean fluorescence intensity of intracellular perforin in granzyme-expressing CD4⁺ (left) and CD8⁺ T cells (right) relative to granzyme-negative controls (log transformed, mean ± SEM). **d,** Redirected cytotoxicity using an anti-CD3-CD20 bi-specific antibody. Frequency of DRAQ7⁺ Annexin V⁺ of total CD19⁺ cells co-cultured with FACS-sorted CCR7⁻ CD45RA⁻ CD28⁺ SLAMF7⁻ CD4⁺ T cells (effector memory), CD28⁺ SLAMF7⁺ CD4⁺ T cells (Th1K) or CD28⁻ SLAMF7⁺ CD4⁺ T cells (Th1B) (n=3 biological replicates). **e,** Percentage change in the frequency of Th1K cells, Th1B cells and CXCR5⁺ CD4⁺ T cells in patients treated with rituximab. **f,** Frequencies of GZMK⁺ and GZMB⁺ CD4⁺ T cells (left panels) and CD8⁺ T cells (right panel) from PBMC samples from patients living with HIV versus healthy controls (mean). Patients living with HIV are further divided into (i) elite controllers (EC) (ii) viremic controllers (VC) and (iii) chronic progressors (CP) (mean ± SEM). **g,** Correlation between C3d staining GZMK⁺ CD4⁺ T cells (left) and GZMK⁺ CD8⁺ T cells (right) from salivary gland biopsies. **h,** Mean fluorescence intensity of C3 and C4 levels via Luminex analysis from plasma samples from patients with IgG4-RD (mean ± SEM, unpaired t-test). **i,** Inverse correlation between GZMK⁺ CD4⁺ T cells in PBMC samples from patients with IgG4-RD versus Luminex C4 levels. One-way ANOVA was used for multiple comparisons (b, c, f). Simple linear regression analyses were performed to calculate coefficients of determination and p-values (g, i). ns = not significant, * = p < 0.05, ** = p < 0.01, *** = p < 0.001, **** = p < 0.0001.

Given our previous observations related to the accumulation of cells undergoing apoptotic cell death in both IgG4-RD and SSc putatively linked to CD4⁺ CTLs, we next studied the expression profiles of intracellular perforin across Th1K and Th1B subsets ^27,46^. Perforin expression was categorically restricted to Th1B whereas Th1K expressed no detectable perforin over background (**Figure 8C**). This pattern of perforin expression was observed in both CD4⁺ and CD8⁺ T cells. Functional differences in cytolytic activity between CD4⁺ CTL subsets were evaluated using a redirected killing assay mediated by an anti-CD20/anti-CD3 bispecific T cell engager (BiTE) with allogeneic B cells as targets (**Figure 8D**). Despite the differences in perforin expression between Th1K and Th1B subsets, data from three different donors indicate that both Th1K and Th1B cells are capable of killing target cells *in vitro* at a relatively low effector-to-target (E:T) ratio of 1:1. Higher E:T ratios could not be tested due to the rarity of CD4⁺ Th1K and Th1B cells in PBMCs. Given that the cytotoxicity assay involved overnight co-culture with TCR and IL-15 stimulation, it is formally possible that GZMK⁺ single-positive cells could have differentiated into GZMB- or PRF1-expressing cells during the assay, but we have not directly tested this. We have previously demonstrated that SLAMF7⁺ CD4⁺ CTLs numbers decline in the blood of patients with IgG4-RD following rituximab induced remission ^7^. To further understand if this was due to a reduction in GZMK⁺ and/or GZMB⁺ CD4⁺ T cells, we performed flow cytometry on eight patients with IgG4-RD pre and post rituximab therapy. A reduction in Th1K cells was seen in all eight patients, whereas six out of the eight exhibited a reduction in Th1B cells (**Figure 8E**). Importantly, this was not observed for other CD4⁺ T cell subsets, with five out of eight having a slight increase in CXCR5⁺ CD4⁺ T cells following rituximab therapy.

To determine whether the functional specialization of Th1K and Th1B states extends beyond the autoimmune context, we interrogated the CD4⁺ and CD8⁺ CTL landscapes in chronic HIV infection and acute COVID-19, representing distinct paradigms of viral persistence and acute inflammation. Cytotoxic CD4⁺ T cells have been implicated in the natural control of HIV-1, particularly among elite controllers, long-term non-progressors who suppress viral replication in the absence of combination antiretroviral therapy (cART) ^47,48^. We quantified Th1K and Th1B subsets across HIV-infected individuals stratified by clinical phenotype: (i) elite controllers (EC; undetectable viral load, <300 copies/mL, not requiring treatment), (ii) viremic controllers (VC; viral load 300–2,000 copies/mL, treatment-naive), and (iii) chronic progressors (CP; high viral load, on cART) **(Figure 8F)**. Strikingly, ECs exhibited a significant expansion of Th1K cells compared to both healthy donors and CPs **(Figure 8F**, left panel), alongside a concomitant increase in the Th1B population **(Figure 8F**, second panel). Analogous significant expansions of GZMK⁺ and GZMB⁺ CD8⁺ T cells were also observed in ECs relative to healthy controls. Conversely, longitudinal analysis of acute and severe COVID-19 cases revealed no significant global expansion of Th1K or Th1B subsets **(Figure S8E,F)**. While these observations do not exclude the involvement of SARS-CoV-2–specific cytotoxic CD4⁺ T cell clones in acute COVID-19, which have been previously described ^49^, they underscore the selective and marked expansion of circulating Th1K cells in chronic inflammatory states such as IgG4-RD and chronic HIV infection. Taken together, these data implicate Th1K cells as a specialized effector subset involved in chronic self-directed and antiviral immunity.

### The accumulation of Th1K but not Th1B cells correlates with reduced serum C4 and lesional C3d deposition

In IgG4-RD, severe clinical presentations are frequently associated with attenuated circulating levels of C3 and C4 ^50^. The precise mechanisms driving complement consumption in this context are not well understood, as the IgG4 subclass is inherently incapable of initiating the classical pathway via C1q recruitment, and typical manifestations of immune complex–mediated pathology are largely absent. GZMK has recently emerged as a non-canonical initiator of the complement cascade through direct proteolytic cleavage of C2 and C4, a process implicated in the pathogenesis of rheumatoid arthritis and in recurrent airway inflammation ^51,52^. Genetic loss of *Gzmk* in mice attenuates both collagen-induced arthritis and imiquimod-induced dermatitis with reduced complement activation, establishing that Gzmk contributes causally to complement-mediated tissue inflammation ^51^. Nevertheless, the specific cellular reservoirs of GZMK and their relevance across the spectrum of human autoimmune diseases have not been fully elucidated. Our integrative single-cell transcriptomic analyses identified GZMK-expressing T cells as a predominant population within affected IgG4-RD tissues ^17^. To dissect the potential synergy between Th1K cells and complement activation, we performed multiplex immunofluorescence for GZMK, CD4, CD8, and C3d in submandibular gland lesions from IgG4-RD subjects and minor salivary glands from individuals with Sjögren’s disease (SjD) (**Figure S8G-N**). We resolved a marked infiltration of GZMK⁺ CD4⁺ and CD8⁺ T cells in IgG4-RD lesions, mirroring our previously defined transcriptomic signatures (**Figure S8G-M**) ^17^. Notably, C3d deposition was strikingly increased in IgG4-RD, exhibiting a diffuse pattern along cell surfaces that was distinct from the localized, patchy staining in SjD (**Extended Data Figures 8G,H,I,N**). Quantification revealed a robust correlation between the density of GZMK⁺ T cells (both CD4⁺ and CD8⁺) and the extent of C3d fixation (**Figure 8G**). We further interrogated this association using a Luminex-based platform to profile complement components in plasma from 46 patients with IgG4-RD and 27 healthy donors (**Figure 8H**). Consistent with prior reports, 34% of subjects exhibited hypocomplementemia ^50^, and Luminex-derived measurements demonstrated high concordance with available clinical laboratory values (**Figure S8O,P**). Interrogation of the relationship between systemic C3/C4 levels and T cell subsets revealed that Th1K represented the sole population exhibiting a significant correlation with reduced circulating C4 (**Figure 8I**). Together, these findings implicate Th1K cells in complement activation and tissue pathology in IgG4-RD.

## DISCUSSION

Human Th1 immunity is conventionally regarded as driven by a homogeneous Th1 lineage, but our integrative single-cell, epigenomic and clonal analyses resolve at least three functionally and epigenetically distinct CD4⁺ T cell states that make up the overall Th1 cell pool, each defined by specialized effector mechanisms and distinct transcriptional dependencies. Conventional Th1 cells constitute a TCF1-high reservoir made up of cells that produce lower levels of IFN-γ and lacks cytotoxic effector programs. Th1K cells are the dominant IFN-γ producers, co-expressing GZMK, EOMES and RORC in the absence of PRF1, and can initiate non-canonical complement activation via GZMK. Th1B cells are terminally differentiated cytotoxic effectors, equipped with GZMB and PRF1. These identities are stable, clonally connected states maintained by discrete epigenetic programs. This human Th1 immunity framework has direct consequences across autoimmunity, infection, oncology and transplant medicine, and may explain why therapeutic strategies targeting Th1 cells as a monolithic population have yielded inconsistent clinical outcomes.

Th1K cells couple T-bet-dependent type 1 immunity to RORγt, and this connection bears on the phenotype of human *RORC* deficiency. Bi-allelic *RORC* loss-of-function results not just in susceptibility to candidiasis but also mycobacterial disease and impaired IFN-γ production, an apparent paradox in which loss of a transcription factor associated with the Th17 program compromises type 1 immunity ^26^. Okada et al. attributed this defect in part to reduced IFN-γ secretion by CD4⁺ CCR6⁺ CXCR3⁺ αβ "Th1*" cells, but did not resolve the differentiation state of this RORC-dependent IFN-γ source. Our data suggests that RORγt-dependent production of IFN-γ extends beyond Th1* cells in mycobacterial disease to other contexts such as in Th1K cells in IgG4-related disease or healthy controls, which co-express RORγt and T-bet at the protein level and exhibit RORC motif enrichment in their state-specific active enhancers. The recent identification of *LY9* loss-of-function as a Mendelian susceptibility to mycobacterial disease, in which LY9 (SLAMF3/CD229) costimulation augments TCR-induced IFN-γ through NFAT1 and RORγt, provides additional convergent evidence that a RORγt-T-bet module governs human Th1 IFN-γ output ^53^. Beyond mycobacterial immunity, Th1K cells are expanded in HIV elite controllers, in tuberculous pleural effusions ^54^, and emerge by day 13 of the primary response to vaccinia immunization ^55^, indicating a role in both acute and chronic protective type 1 immunity. In IgG4-RD, the unexplained complement consumption and tissue C3d deposition in a disease in which IgG4 cannot directly engage C1q is consistent with a Th1K-driven mechanism: GZMK is established as a non-canonical initiator of the complement cascade through C2 and C4 cleavage ^51,52^, and we find that Th1K cell frequency inversely correlates with circulating C4. Despite low *IFNG* mRNA expression in circulating Th1K cells, strong baseline expression of *IFNG-AS1* lncRNA provides a mechanism for rapid IFN-γ induction and sustained IFN-γ output upon Th1K cell stimulation ^30^; as a lncRNA already explored as a biomarker in chronic inflammatory disease, *IFNG-AS1* could serve as a tractable indicator of Th1K involvement. Type 1 immunity evolved to activate macrophages and enhance phagocytic killing, and most microbes require opsonization for efficient phagocytosis. IFN-γ drives macrophage activation while granzyme K, through complement activation, may contribute opsonins at the same site. We offer this only as a hypothesis, noting that the pairing is conserved from rodents to humans.

Th1B cells are the terminal, perforin-dependent cytotoxic effectors of the human Th1 program. They are conventionally framed as CD4⁺ counterparts to CD8⁺ cytotoxic lymphocytes, defined by co-expression of GZMB, PRF1, and CX3CR1 with concomitant loss of CD28. Two features of this state revise how it should be interpreted. First, Th1B cells are not simply more differentiated Th1K cells: they carry a distinct effector arsenal, with perforin and GZMB in place of secreted GZMK, and a distinct homing receptor profile, CX3CR1 rather than CXCR3, indicating functional specialization rather than a graded increase in cytotoxic capacity. Second, the type 1 cytokine function does not peak at the Th1B state. IFN-γ output is most salient in Th1K cells, and the two states regulate *IFNG* differently, with *IFNG-AS1* selectively expressed in Th1K. This reflects specialization rather than decline: Th1B cells carry the highest TBX21 expression of the three states and kill efficiently in redirected assays. Cytotoxic CD4⁺ cells are conventionally read as the effector culmination of the Th1 response, but the cytokine function peaks one step upstream. The long-recognized accumulation of CD28^low^ CD4⁺ T cells in chronic antigenic settings, including persistent CMV ^56^, HIV ^57^, HBV ^58^, pulmonary fibrosis ^59^, rheumatoid arthritis ^60^, and allograft rejection ^61,62^, corresponds to the Th1B state defined here; this population has been visible by flow cytometry for decades but lacked a coherent molecular identity because prior studies relied on non-overlapping marker panels. Placing these CD28^low^ cells within the granzyme-defined Th1 hierarchy provides that missing context.

The stability of these three states is enforced by their epigenetic programs, and the Th1K-to-Th1B transition is a central regulatory event in this framework. Against a background of extensive genome-wide CpG demethylation, strongly enriched for AP-1 family binding motifs and consistent with chronic TCR and CD28 costimulatory signaling, Th1B cells acquire CpG hypermethylation at TCF1/LEF1 binding sites and within the *TCF1* and *LEF1* gene bodies. Because TCF1 and LEF1 recognize an essentially identical DNA-binding motif, silencing either paralog alone would leave the axis partially active; concurrent methylation of both loci and their genome-wide binding sites eliminates this redundancy and prevents spontaneous reversion. We regard this as a distinct mode of identity maintenance: rather than stabilizing a state by sustaining a master activator, Th1B cells stabilize their identity by categorically and non-redundantly silencing a de-differentiation factor. The causality is demonstrated by both loss- and gain-of-function experiments: *TCF7* knockdown drives Th1B differentiation, while TCF1 reintroduction into Th1B cells reactivates the Th1K transcriptional program and downregulates GZMB, restoring an earlier effector identity. We further observe increased chromatin accessibility at CTCF sites across the Th1K-to-Th1B transition, which we interpret as a candidate signature of TAD-level reorganization by analogy to CD8⁺ effector differentiation ^39^; this model remains to be tested directly by chromatin conformation capture. Murine studies converge on aspects of this picture: HOPX and ZEB2 are uniquely expressed in human Th1B cells and have established roles in murine CD4⁺ CTL differentiation ^63,64^; PRF1 and GZMA expression require both ZEB2 and TBX21 ^65^; and Tcf1 organizes genomic architecture in murine CD8⁺ T cells to repress lineage-inappropriate genes ^44^. The advance here is mechanistic and specific: terminal Th1B identity is imposed by focal hypermethylation of an entire transcription factor axis and is reversible, establishing that this identity is actively maintained rather than developmentally fixed.

This framework accounts for a number of disparate observations in the CD4⁺ T cell literature. Mixed Th1 and Th2 expansions occur in chronic rhinosinusitis with nasal polyps ^66^. Single-cell RNA-seq has identified T-bet⁺ cytotoxic CD4⁺ clusters that closely resemble the Th1K and Th1B phenotypes described here ^16,66^, showing that Th1 differentiation can coexist with an active Th2 response in the same tissue. The elevated *IFNG-AS1* levels reported in rheumatoid arthritis, ulcerative colitis, and Hashimoto’s thyroiditis ^67–69^ likely reflect Th1K expansion and provide a clinically tractable readout of Th1K involvement in chronic disease. The GZMK⁺ CXCR5⁺ Tfh-like cells previously described in IgG4-RD lesions ^13^ and the *Bcl6*-dependent T-bet–negative Gzmk⁺ cells identified in murine colitis using *Gzmk*-reporter mice ^12^ represent a distinct minority population that makes up only 5–15% of human circulating GZMK⁺ CD4⁺ T cells, and is developmentally and functionally separate from the dominant T-bet⁺ Th1K state characterized here; the relative proportion in peripheral tissues is yet to be determined. In this mouse model, transfer of *Eomes*-deficient CD4⁺ T cells ameliorated the colitis along with a reduction in mucosal perforin and Gzmb but transfer of *Gzmk*-deficient cells did not, which suggests that, in this context, granzyme K is a developmental marker of an uncharacterized, likely Th1B-like, pathogenic cell subset rather than an effector by itself.

Collectively, these data establish that human chronic type 1 immunity is not a monolithic program but a composite of functionally non-redundant, epigenetically stabilized effector states. This hierarchy unifies the heterogeneous CD4⁺ IFN-γ producing populations observed across physiological and pathological states, including healthy aging ^4^, cancer ^5,6^ and autoimmunity ^70^. These cohorts were drawn from a small number of centers, and their demographic and sex composition reflects the epidemiology of the diseases studied, so confirmation in more diverse and more balanced populations will be informative. Th1K cells are implicated in complement-mediated tissue damage and constitute the dominant source of IFN-γ in autoimmune settings studied here, yet the RORγt dependency they share with the IFN-γ response lost in human *RORC* deficiency suggests that they may also contribute to protective immunity against mycobacteria, a duality that cautions against broadly depleting this population. Finally, the demonstration that Th1B identity is an actively maintained state rather than a terminal endpoint, and is reversible through modulation of the TCF1/LEF1 axis, defines a rational target for functional reprogramming of CD4⁺ effector cells in chronic human disease.

## METHODS

### Patients

Patients provided written consent before entering the study. Blood samples from patients with IgG4-RD (n=78) and age-matched healthy donors (n=24) were obtained from the Massachusetts General Hospital Division of Rheumatology. A diagnosis of IgG4-RD was defined by the fulfillment of established histopathologic diagnostic criteria or American College of Rheumatology (ACR) / European League Against Rheumatism (EULAR) IgG4-RD Classification Criteria ^71,72^. Determination of active disease and severity of the cohort has been described previously ^46^. PBMCs were isolated by Ficoll density gradient centrifugation and cryopreserved at the Ragon Institute. Patient demographics, clinical manifestations, disease severity and laboratory parameters were obtained from patient medical records. PBMCs from patients with systemic sclerosis were obtained through a collaboration with the NIH-funded Autoimmune Center for Excellence at the University of Michigan ^27^. PBMC samples from patients infected with severe COVID-19 were obtained from a combination of outpatient and inpatient cases at MGH through the Mass CPR Specimen Working Group ^73^. PBMCs from patients with HIV and mild COVID-19 were obtained from patients at Massachusetts General Hospital and the Brigham and Women’s Hospital. This study was performed with the approval of the Institutional Review Boards at the Massachusetts General Hospital and the Brigham and Women’s Hospital. Demographic details for participants in all cohorts are summarized in the Supplementary Data.

### Flow Cytometry, FACS sorting

Cryopreserved PBMCS were thawed in RPMI 1640, supplemented with 10% FCS, and immediately stained with a panel of fluorochrome-conjugated antibodies against cell surface markers in PBS containing 1% BSA for 30 minutes at 4°C. Following surface staining, when intracellular staining was required, they were subsequently fixed and permeabilized with eBioscience™ Foxp3 / Transcription Factor Staining Buffer Set (Cat. 00-5523-00) according to the manufacturer’s instructions, followed by intracellular antibody staining in a permeabilization buffer for 45 minutes at 4°C. To minimize non-specific binding, all samples were incubated with Human TruStain FcX™ Fc Receptor Blocking Solution (Biolegend, Cat. 422302). For live/dead discrimination, surface-stained samples were treated with DRAQ7™ (BioLegend, Cat. 424001), while intracellular staining panels included either the LIVE/DEAD^TM^ Fixable Near-IR Dead Cell Stain Kit (ThermoFisher, Cat. L34976) or the LIVE/DEAD™ Fixable Aqua Dead Cell Stain Kit (ThermoFisher, Cat. L34966), following the manufacturer’s instructions. To assess cytokine production, CD4⁺ T cells isolated from PBMCs of IgG4-RD patients were stimulated with PMA (50 ng/mL) and ionomycin (1 μg/mL) in the presence of BD Golgiplug^TM^ protein transport inhibitor for 4 hours at 37°C, followed by intracellular staining for IFN-γ or IL-17A. Data was acquired on a BD 5-laser Symphony flow cytometer and Cytek Aurora analyzers. Cell sorting was performed on a BD FACSAria Fusion instrument at the Ragon Institute Flow Cytometry and Imaging Core. The following fluorochrome-labeled antibodies were used in this study:

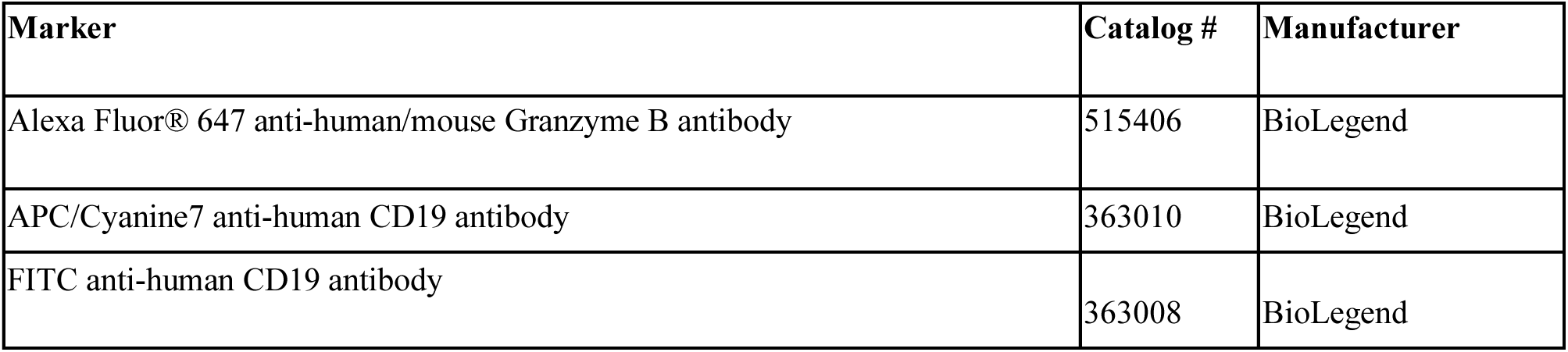
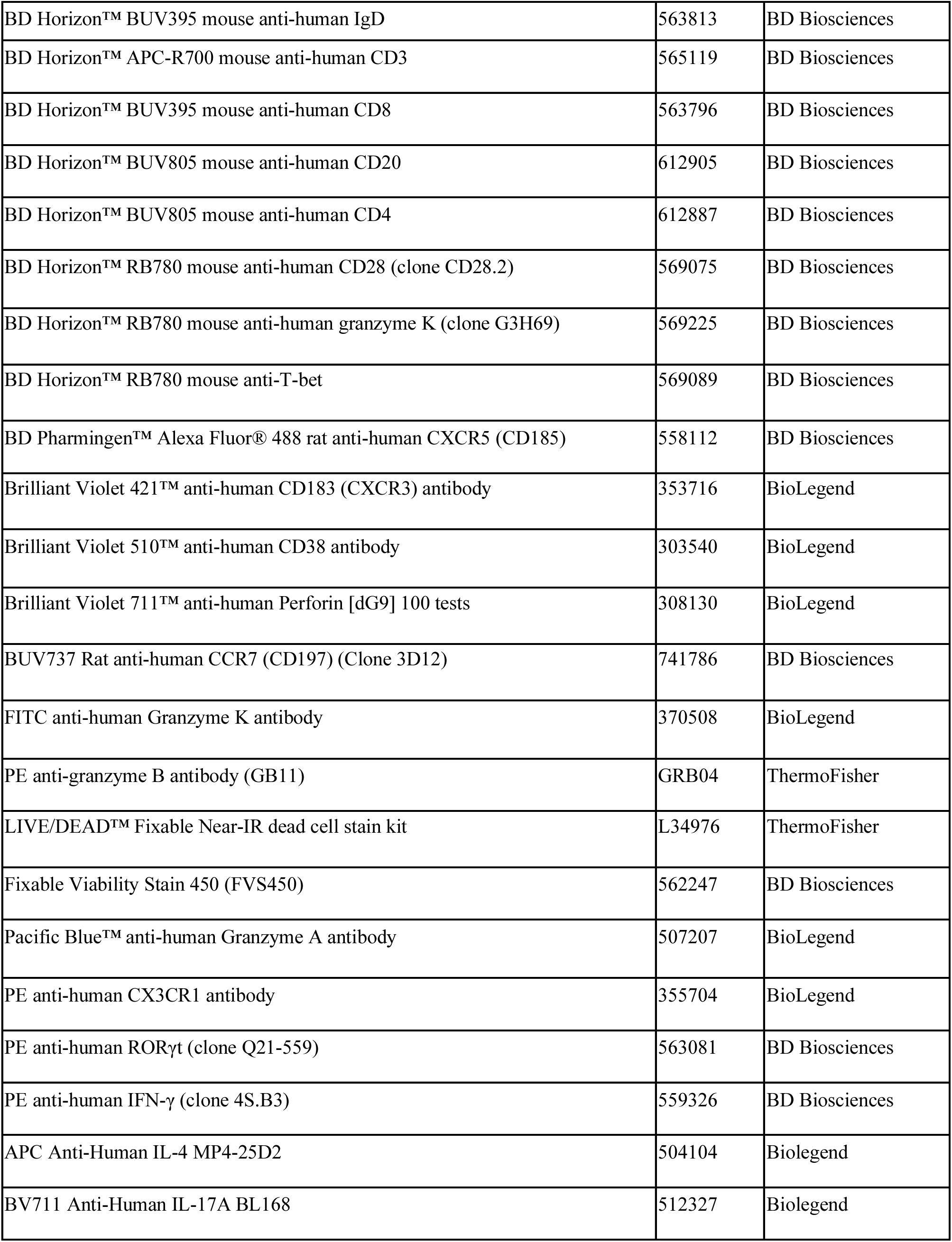

| **Marker** | **Catalog #** | **Manufacturer** |
|---|---|---|
| Alexa Fluor® 647 anti-human/mouse Granzyme B antibody | 515406 | BioLegend |
| APC/Cyanine7 anti-human CD19 antibody | 363010 | BioLegend |
| FITC anti-human CD19 antibody | 363008 | BioLegend |
| BD Horizon™ BUV395 mouse anti-human IgD | 563813 | BD Biosciences |
| BD Horizon™ APC-R700 mouse anti-human CD3 | 565119 | BD Biosciences |
| BD Horizon™ BUV395 mouse anti-human CD8 | 563796 | BD Biosciences |
| BD Horizon™ BUV805 mouse anti-human CD20 | 612905 | BD Biosciences |
| BD Horizon™ BUV805 mouse anti-human CD4 | 612887 | BD Biosciences |
| BD Horizon™ RB780 mouse anti-human CD28 (clone CD28.2) | 569075 | BD Biosciences |
| BD Horizon™ RB780 mouse anti-human granzyme K (clone G3H69) | 569225 | BD Biosciences |
| BD Horizon™ RB780 mouse anti-T-bet | 569089 | BD Biosciences |
| BD Pharmingen™ Alexa Fluor® 488 rat anti-human CXCR5 (CD185) | 558112 | BD Biosciences |
| Brilliant Violet 421™ anti-human CD183 (CXCR3) antibody | 353716 | BioLegend |
| Brilliant Violet 510™ anti-human CD38 antibody | 303540 | BioLegend |
| Brilliant Violet 711™ anti-human Perforin [dG9] 100 tests | 308130 | BioLegend |
| BUV737 Rat anti-human CCR7 (CD197) (Clone 3D12) | 741786 | BD Biosciences |
| FITC anti-human Granzyme K antibody | 370508 | BioLegend |
| PE anti-granzyme B antibody (GB11) | GRB04 | ThermoFisher |
| LIVE/DEAD™ Fixable Near-IR dead cell stain kit | L34976 | ThermoFisher |
| Fixable Viability Stain 450 (FVS450) | 562247 | BD Biosciences |
| Pacific Blue™ anti-human Granzyme A antibody | 507207 | BioLegend |
| PE anti-human CX3CR1 antibody | 355704 | BioLegend |
| PE anti-human RORγt (clone Q21-559) | 563081 | BD Biosciences |
| PE anti-human IFN-γ (clone 4S.B3) | 559326 | BD Biosciences |
| APC Anti-Human IL-4 MP4-25D2 | 504104 | Biolegend |
| BV711 Anti-Human IL-17A BL168 | 512327 | Biolegend |

### Cytotoxicity assays

Cytotoxic activity was evaluated using a redirected killing assay. Briefly, CD3⁺ T cells were enriched from donor PBMCs using a negative selection EasySep™ Human T cell isolation kit (StemCell Technology, 17951) and the following populations were purified by FACS: CD4⁺ SLAMF7⁺ CD28⁺, CD4⁺ SLAMF7⁺ CD28^low^ and CD4⁺ SLAMF7^Neg^ CCR7⁻ CD45RA⁻ cells. Immediately post-sort, T cells were incubated with an anti-CD3:anti-CD20:Fc bispecific T cell engager (BiTE, BPS Bioscience, 100836-2) at a 1:25 dilution for 30 minutes at 4°C. BiTE-labeled T cells were then distributed into wells of a round bottom, 96-well tissue culture plate with pre-adsorbed with 1 μg/mL anti-CD3 (BioLegend, OKT3, 317302) and 2 μg/mL of soluble anti-CD28 (BioLegend, CD28.2, 302902). Simultaneously, B cell targets were magnetically enriched from a different donor using an EasySep™ Human B cell isolation kit (StemCell Technology, 17954) and co-cultured at a 1:1 effector:target ratio with a total of 200,000 cells per well for 18 hours. The cells were stained with IgD-BUV395 (BD Bioscience, 563813) and CD19-FITC (BioLegend, SJ25C1, 363008) for 30 minutes on ice, washed and stained with BV510-labeled Annexin V (BioLegend, 640937, 1:100) in Annexin V Binding Buffer (Cat. No. 422201), following manufacturer protocols. Finally, cells were washed and incubated with DRAQ7 (BioLegend, 424001) at a 1:1000 dilution prior to flow cytometry. Cell death was quantified using FlowJo by gating on DRAQ7⁺ Annexin V⁺ CD19⁺ B cells; wells containing only B cells served as negative controls to draw gates.

### Quantification of plasma complement levels and tissue complement deposition

Plasma levels of complement components C3 and C4 were quantified using the MILLIPLEX® Human Complement Panel 2 Immunology Multiplex Assay (MilliporeSigma), following the manufacturer’s instructions. This bead-based immunoassay was performed on a Luminex® platform, enabling simultaneous and sensitive detection of multiple complement proteins in patient plasma. Complement fixation in tissue was assessed by multiplex immunofluorescence staining utilizing iterative Tyramide Signal Amplification (TSA), which enabled the detection of four fluorescent markers on a single tissue section. Formalin-fixed, paraffin-embedded (FFPE) tissue sections were first deparaffinized using xylene, followed by heat-induced epitope retrieval. For each marker (C3d, GZMK, and CD4 or CD8) sequential rounds of staining were performed, including: Primary antibody incubation (overnight at 4°C), HRP-conjugated secondary antibody application (30 minutes at room temperature), tyramide-fluorophore deposition (e.g., Opal™ 520, 570, 620; 10 minutes). Between cycles, gentle microwave-based antibody stripping was used to remove antibodies without disrupting the covalently deposited tyramide-fluorophore labels. The staining sequence was optimized to detect low-abundance targets using high brightness fluorophores first. Nuclei were counterstained with DAPI, and slides were imaged using a TissueFAXS epifluorescence slide scanner. Quantification of marker-positive cells was performed using StrataQuest® software.

### Bulk transcriptome analyses

Bulk RNA sequencing libraries were prepared from FACS-sorted cells from the peripheral blood of nine individuals with IgG4-related disease using a modified SmartSeq2 protocol as previously described ^74,75^. Eight distinct cell populations were analyzed: CD4⁺ Naive (CD4⁺ CD45RA⁺ CCR7⁺), Tfh (CD4⁺ CD45RA⁻ SLAMF7⁻ CD28⁺ CCR7⁻ CX3CR1⁻ CXCR3⁻ CCR6⁻ CXCR5⁺), Th1 (CD4⁺ CD45RA⁻ SLAMF7⁻ CD28⁺ CCR7⁻ CXC3CR1⁻ CXCR3⁺ CCR6⁻ CXCR5⁻), Th2 (CD4⁺ CD45RA⁻ SLAMF7⁻ CD28⁺ CCR7⁻ CXC3CR1⁻ CXCR3⁻ CCR6⁻ CXCR5^-^), Th1K (CD4⁺ CD45RA⁻ SLAMF7⁺ CD28⁺ CXCR5^-^ CCR7^-^), Th1B (CD4⁺ CD45RA⁻ SLAMF7⁺ CD28⁻ CCR7^-^), GZMK⁺ CD8⁺ T cells (CD8⁺ CD45RA⁻ SLAMF7⁺ CD28⁺ CCR7⁻) and GZMB⁺ CD8⁺ T cells (CD8⁺ CD45RA⁻ SLAMF7⁺ CD28⁻ CCR7⁻). The gating strategy used is described in Supplementary information. Total RNA was isolated using the RNeasy plus Micro Kit (Qiagen), and the whole transcriptome was amplified and tagmented following the Smart-Seq2 protocol, amplified with dual indexes and sequenced on an Illumina Nextseq 500 platform. 10 million paired-end reads were obtained from each sample and aligned to the hg38 transcriptome. Gene expression was calculated using RSEM ^76^ and differentially expressed genes were identified using the EBSeq package ^77^. RNA sequencing in Figure 6 was performed using the Plasmidsaurus 3′ RNA-Seq service. Briefly, poly-A mRNA was captured using oligo-dT primers incorporating sample barcodes, unique molecular identifiers, and Read 1 sequences. Double-stranded cDNA was generated via second-strand synthesis followed by tagmentation for fragment generation and Read 2 incorporation. Libraries were amplified with unique dual indices and sequenced on an Illumina platform. Reads were quality-filtered, aligned to the reference genome, deduplicated using UMIs, and quantified using the Plasmidsaurus automated bioinformatics pipeline to generate gene-level counts. Differential expression analysis was performed on these counts with DESeq2.

### ATAC-seq and CUT&Tag

Chromatin accessibility profiling was performed using the Omni-ATAC protocol with minor modifications (Corces et al. 2017). Briefly, flow-sorted viable cells were pelleted at 800 × g for 5 minutes and lysed in ice-cold buffer (10 mM Tris-HCl pH 8, 10 mM NaCl, 3 mM MgCl2, 0.1% NP-40, 0.1% Tween-20, and 0.01% digitonin) for 3 minutes on ice. The isolated nuclei were resuspended in a tagmentation buffer containing 5 µL Tn5 transposase, 1× TD buffer, 0.3× PBS, 0.1% Tween-20, and 0.01% digitonin for 30 minutes at 37°C with shaking at 1,000 rpm. DNA was purified using the Qiagen MinElute Reaction Cleanup Kit, amplified with indexing primers for 15 cycles, and sequenced as 35 bp paired-end reads. Sequencing reads were aligned to hg38 using Bowtie2. Accessibility peaks were identified with Genrich (v0.6) in ATAC-seq mode (-j), which offsets Tn5 cut-site shifts and filters mitochondrial reads. Differential peaks were assessed using EBSeq on raw count matrices, applying a posterior probability cutoff of >= 0.95. Motif enrichment analysis was performed with HOMER (v4.11) using *findMotifsGenome.pl* script.

CUT&Tag was performed using the CST CUT&Tag Assay Kit (#77552) using a rabbit mAb against TCF7 (E6O1K Rabbit mAb #16551) using the manufacturer provided protocol for low-background TF profiling. Briefly, 50,000 FACS-sorted live cells were permeabilized and incubated with TCF1/TCF7 in Complete Antibody Binding Buffer (1:50) overnight at 4°C. The cells were washed and incubated with goat anti-rabbit IgG secondary antibody (#35401) for 30 min at RT, followed by pAG-Tn5 transposase (#79561) in High Salt Digitonin Buffer for 1 h at RT. Beads were washed twice and tagmented in Tagmentation Buffer (+10 mM MgCl₂) for 1 h at 37°C. Reactions were stopped with EDTA/SDS/Proteinase K (58°C, 1 h). DNA was purified, amplified with indexing primers (12–15 cycles), and sequenced on an Illumina (100 bp paired-end, ∼10 million reads/sample).

### Whole genome bisulfite sequencing

DNA was isolated from FACS-sorted T cell populations using the Zymo Quick-DNA/RNA Microprep Plus Kit (Cat. D7005). Whole genome bisulfite sequencing (WGBS) libraries were prepared from 15–50 ng genomic DNA using the ZymoSeq WGBS Library Kit (Zymo Research, Cat. D5455) following the manufacturer’s protocol and sequenced 150 bp paired end. Sequencing reads were aligned to hg38 using dnmtools abismal (v1.4.3), a two-letter bisulfite-aware aligner optimized for low memory usage and high specificity in CpG-dense regions. Bisulfite conversion efficiency (> 99.5%) was confirmed via bsrate (dnmtools) using non-CpG cytosine methylation levels in CHH/CHG contexts. Differentially methylated CpGs were identified using radmeth (dnmtools). Differentially methylated regions were identified using DSS (v2.48.0) with a beta-binomial regression model to account for biological variability and sequencing depth. CpG sites were analyzed without prior coverage filtering, as DSS inherently weights low-coverage loci via dispersion shrinkage. DMRs were defined as regions with >= 5 CpGs, FDR <10% (Benjamini-Hochberg-adjusted p-values), and absolute methylation difference (Δβ) >= 0.15.

### Single cell RNA seq

Single-cell RNA sequencing libraries were generated from flow-sorted cell populations obtained from five IgG4-RD patients, with samples from each patient marked using antibody hashing to enable multiplexed processing. Naive T cells were excluded from the sort, and CD45RA^-^CCR7^-^SLAMF7^neg^ non-cytotoxic memory and CD45RA^-^CCR7^-^SLAMF7⁺ cytotoxic T cells were independently sorted from both CD4⁺ and CD8⁺ T cell compartments, resulting in four distinct pools: CD4⁺ memory, CD4⁺ cytotoxic, CD8⁺ memory, and CD8⁺ cytotoxic T cells. The cells were washed to eliminate unbound reagents and 50,000 cells from each pool were partitioned into Gel Beads-in-emulsion (GEMs) using the Chromium X controller (10x Genomics). The Chromium Next GEM single cell 5’ assay v3 was used to construct single cell gene expression libraries. TCRα/β libraries were generated using the Chromium Single Cell V(D)J TCR Amplification Kit with primers targeting TCR constant regions and 5’ CITE-seq libraries incorporating antibody-derived tags for CD28 and CX3CR1 were generated in parallel.

Single-cell RNA sequencing libraries were initially sequenced on an Illumina NextSeq 2000 with 26 bp (Read 1), 8 bp (Index), and 90 bp (Read 2) cycles. Raw sequencing data was processed using Cell Ranger v8.0.1, with cells filtered based on QC metrics: mitochondrial reads <5%, UMI counts >500 per cell and more than 500 unique genes expressed. 106,578 high-quality cells were retained for downstream analysis; ∼70% of loaded cells were captured. Gene expression matrices were analyzed using standard Seurat workflows. Briefly, PCA was performed on the top variable genes, and the top principal components were used for dimensionality reduction with UMAP. Graph-based clustering was applied to identify transcriptionally distinct T cell populations, excluding TCR expression from the analysis. TCR clonotypes, defined by unique CDR3 sequences, were determined by mapping V(D)J assemblies to cell barcodes using the Cell Ranger VDJ pipeline. Clonal expansion was visualized by overlaying TCR clone size on UMAP coordinates, and clonal connectivity between memory and cytotoxic subsets was inferred by tracking shared TCR sequences across cell clusters. Clonal overlap was analyzed using the Morisita–Horn index (mh = 2 × Σ(p_i × q_i)) / (Σp_i² + Σq_i²), where p_i and q_i are the proportional abundances of the i-th clonotype in the two samples being compared.

To enable enhancer RNA (eRNA) analysis, additional 150 bp paired-end sequencing was performed on CD4⁺ memory and CD4⁺ cytotoxic T cell library pools to capture and analyze 5′ transcript ends. eRNAs were identified using the ReapTEC pipeline, which detects bidirectional transcription initiation from enhancers based on 5′-end single-cell RNA-seq data ^41^. Paired-end reads were aligned to the genome using STAR, and the 5′ ends of uniquely mapped reads were deduplicated. 5’ ends of reads bearing a 5′ cap signature (an unencoded G) were retained as putative transcription start sites. These transcription initiation events were annotated with cell barcodes and filtered to include only those overlapping with ENCODE-annotated DNase hypersensitivity sites in CD4⁺ T cells or accessible regions that we identified by ATAC-seq in Th1K and Th1B cells. Bidirectionally transcribed enhancers were called using a modified version of the bidir_enhancers script ^78^, applying a maximum 400 bp distance threshold between divergent TSSs. bt-eRNAs were quantified and at the level of cell clusters based on single cell transcriptome data and normalized by cell number per cluster. EBSeq was used to identify cell state–specific bt-eRNAs, and k-means clustering was applied to define bt-eRNA expression patterns. Enrichment of transcription factor binding motifs in bidirectionally transcribed enhancers was assessed using HOMER.

The following TotalSeq antibodies were used for sample and surface antigen barcoding:

|  |  |  |
|---|---|---|
| TotalSeq™-C0386 anti-human CD28 Antibody Clone CD28.2 | 302963 | BioLegend |
| TotalSeq™-C0179 anti-human CX3CR1 Antibody Clone K0124E1 | 355705 | BioLegend |
| TotalSeq™-C0255 anti-human Hashtag 5 Antibody | 394669 | BioLegend |
| TotalSeq™-C0254 anti-human Hashtag 4 Antibody | 394667 | BioLegend |
| TotalSeq™-C0253 anti-human Hashtag 3 Antibody | 394665 | BioLegend |
| TotalSeq™-C0252 anti-human Hashtag 2 Antibody | 394663 | BioLegend |
| TotalSeq™-C0251 anti-human Hashtag 1 Antibody | 394661 | BioLegend |

### Lentiviral transduction

CD28^low^ SLAMF7⁺ CD4⁺ T cells (30,000-50,000) were isolated from the PBMCs of two healthy donors and four individuals with IgG4-related disease by FACS as described above. Sorted cells were stimulated with Dynabeads™ Human T-Activator CD3/CD28 for T Cell Expansion and Activation (ThermoFisher, 11132D) and cultured in flat-bottom 96-well plates containing 100μL complete media supplemented with recombinant human cytokines (10 ng/mL IL-2 [Peprotech], 10 ng/mL IL-7 [Peprotech], and 50 ng/mL IL-15 [Biolegend]). After 24 hours of stimulation at 37°C, cells were transduced with lentiviral particles encoding human *TCF7* (NM_001346425.2) under control of the human eukaryotic *EEF1A1* promoter with an eGFP reporter (Vector Builder) at an m.o.i. of 10, in the presence of 5 μg/mL polybrene. The polybrene-containing medium was replaced after 6 hrs with fresh complete media supplemented with the same cytokine cocktail. Transduced cells were cultured for an additional 72 hours before analysis by flow cytometry. RNA-seq libraries were prepared from viable cells using the Smart-Seq2 protocol as previously described ^74,75^.

### In vitro induction of Th1K and Th1B cells

CD4⁺ T cells were isolated from human PBMCs using the EasySep™ Human CD4⁺ or Human Naive CD4⁺ T Cell Isolation Kit (Stem Cell Technology, catalog # 17952 or # 19555) as specified in the legend and distributed into 96-well clear round bottom plates (Corning, catalog #3799) at a concentration of 1 million cells/mL in RPMI supplemented with 10% FBS and IL-2 (10 ng/mL) in a Th1 polarizing cytokine cocktail that included IL-7, IL-12, IL-15, IL-21 (10 ng/mL each, from ThermoFisher), and anti-IL17 and anti-IL4 (10 μg/mL). Cells were stimulated with anti-CD3 at 1 μg/mL (BioLegend, catalog #317302, clone OKT3) and anti-CD28 at 2 μg/mL (BioLegend, catalog #302902, clone CD28.2) for 48 hours incubated at 37C and 5% CO2 followed by media exchange and 48 hours of rest in the cytokine cocktail alone without anti-CD3 and anti-CD28 activation and then an additional 48 hours of activation with soluble anti-CD3 and anti-CD28. GZMK was measured in the media supernatant using a Human Granzyme K ELISA Kit (Abcam, catalog #ab314368).

Th1K cells differentiated into Th1B cells in vitro under the following conditions. PBMCs were thawed and stained with antibodies against CD3-BUV395, CD4-BUV805, CD19-BUV805, CX3CR1-BV421, CD28-BV480, SLAMF7-AF647, and Live/Dead Near-IR. Ten percent of cells were fixed, permeabilized and stained for baseline levels of intracellular GZMB and GZMK. The remaining cells were sorted on a BD FACSymphony S6 for viable Th1K (gated as CD3⁺ CD4⁺ SLAMF7⁺ CD28⁺ CX3CR1⁻) cells. Sorted cells were cultured in complete RPMI supplemented with IL-2, IL-7, and IL-15 (10 ng/mL each) and stimulated with Human T-Activator CD3/CD28 Dynabeads (1.25 µL per 100,000 cells) for 2 days. Beads were then magnetically removed, fresh medium was added, and the cells were rested for an additional 2 days. After a total of 4 days, cells were stained with Live/Dead Near-IR, fixed, permeabilized, and intracellularly stained for GZMB-PE and GZMK-RB780 before analysis on a BD Fortessa X20.

### Mechanoporation

PBMCs were thawed in complete RPMI medium (with 10% FBS), treated with Benzonase nuclease, and rested for 45 min at 37°C. Cells were counted, resuspended at 40 × 10⁶ cells/mL, and mechanoporated using a Portal Gateway instrument (Portal Biotechnologies) with a 5 µm MicroBooster cartridge in the presence or absence of 0.5 μM anti-TCF7 siRNA (ON-TargetPlus, Horizon discovery, #J-019735-06, #J-019735-07) plus Cascade Blue–dextran (3 kDa, 0.1 mg/mL) as a delivery tracer. After a 1-min recovery, followed by 2 h rest in complete medium, cells were plated at 250,000 cells/well in 96-well U-bottom plates and stimulated for 48h with soluble anti-CD3 (1 µg/mL), anti-CD28 (2 µg/mL), and IL-2 (10 ng/mL). Cells were then surface-stained with anti-CD4-BUV395 and Live/Dead Near-IR, fixed/permeabilized, and intracellularly stained for GZMB-BV421 and TCF7-PE before analysis on a BD Fortessa X20.

### Statistical analyses

Continuous data were expressed as mean ± SEM, and statistical analyses were performed using GraphPad Prism v.10. For pairwise comparisons with normal distributions, two-tailed Student’s t-test (unpaired or paired) was used, with Bonferroni correction applied to adjust p-values for multiple hypothesis testing. R^2^ values are reported for linear regression analyses. Inferential statistics were applied for sample sizes of n>=5, with significance set at p<0.05 after correction. Bioinformatics analyses are described in a separate section.

## DATA AVAILABILITY

Processed datasets can be explored in an interactive browser at https://data.immunebioengineering.org. (username: biorxiv, password: TbetCXCR3GZMK).

## ACKNOWLEDGEMENTS

This work was supported by grants from the NIH to S.P. (U19AI110495), C.A.P. (K08AR079615), V.S.M. (R01EB035498) and J.S. (UM1AI144295), and Fulbright foundation and RACP Robert and Elizabeth Albert Travel Grant 2024 to T.V.G., grants from the HMS-Abbvie Consortium to S.P and to L.R.B and A.C.S, and from the Leducq Foundation and the Ragon Institute to S.P. We thank Dr Kate Jeffrey for her comments on the manuscript.

## AUTHOR CONTRIBUTIONS

S.P., T.V.G, V.S.M. and C.A.P. conceived the project, designed and supervised the experiments, and wrote the manuscript. T.V.G, C.A.P., I.D., D.D., L.O., E.C., A.N., J.A., D.K., C.S., and N.I. generated experimental data. C.V.G., A.H., A.V. and V.S.M. performed the bioinformatics analyses. N.K. and H.C. conducted the microscopy experiments. J.H.S., C.A.P., D.K., B.D.W., A.C.S., P.B. and L.R.B. identified eligible patients and coordinated their enrollment in this study. All authors commented on the manuscript.

---

**Figure S1 (related to Figure 1):**
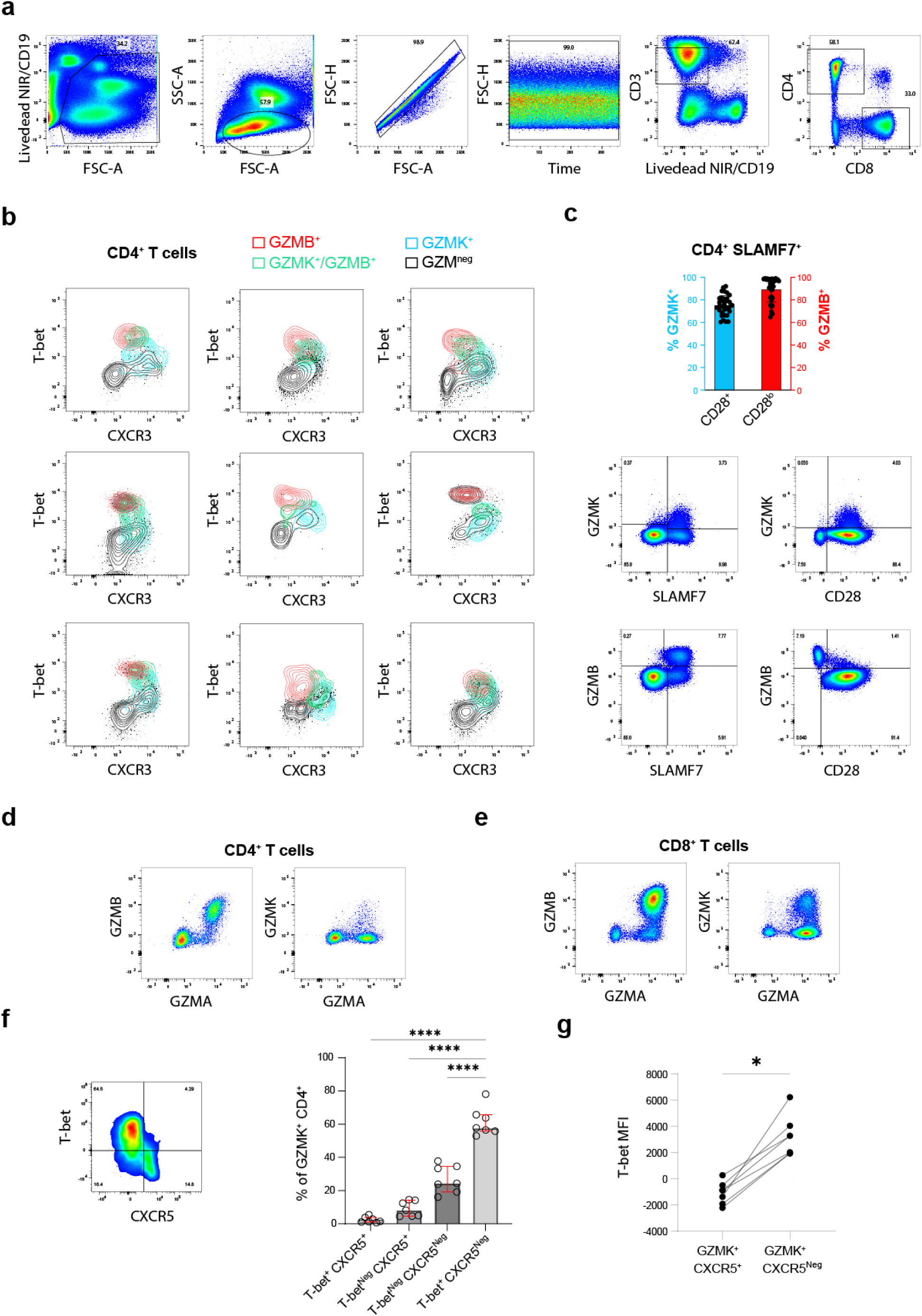
Gating strategy and granzyme expression across CD4⁺ T cell subsets. **a,** General flow cytometry gating strategy, including sequential gating on live/dead cells, singlets, lymphocytes, and time to exclude artifacts. **b,** Flow cytometry plots of T-bet versus CXCR3 expression, in CD4⁺ T cells, from PBMCs from nine independent biological replicates. Overlay of GZMK and GZMB expression on the T-bet versus CXCR3 plots are shown, illustrating the distribution of granzyme-expressing subsets within the CD4⁺ T cell compartment. **c,** GZMK⁺ or GZMB⁺ cell frequency within the CD4⁺ SLAMF7⁺ CD28⁺ and CD4⁺ SLAMF7⁺ CD28^low^ gates respectively, represented as a proportion of each subset. Representative flow cytometry plots demonstrating GZMK or GZMB expression gated by CD28 and SLAMF7. **d-e,** Representative flow cytometry plots demonstrating co-expression of GZMA with either GZMK or GZMB in CD4⁺ (**d**) and CD8⁺ T cells (**e**). **f,** Representative flow cytometry plot of intracellular T-bet versus surface CXCR5 expression in CD4⁺ GZMK⁺ T cells, and the frequency of each subset among total CD4⁺ GZMK⁺ cells in patients with IgG4-RD (mean ± SEM). ****p < 0.0001, one-way ANOVA with multiple comparisons. **g,** Difference in T-bet mean fluorescence intensity (MFI) between GZMK⁺ CXCR5⁺ and GZMK⁺ CXCR5⁻ CD4⁺ T cells (*p <0.01, Wilcoxon matched-pairs signed rank test).

**Figure S2 (related to Figure 2):**
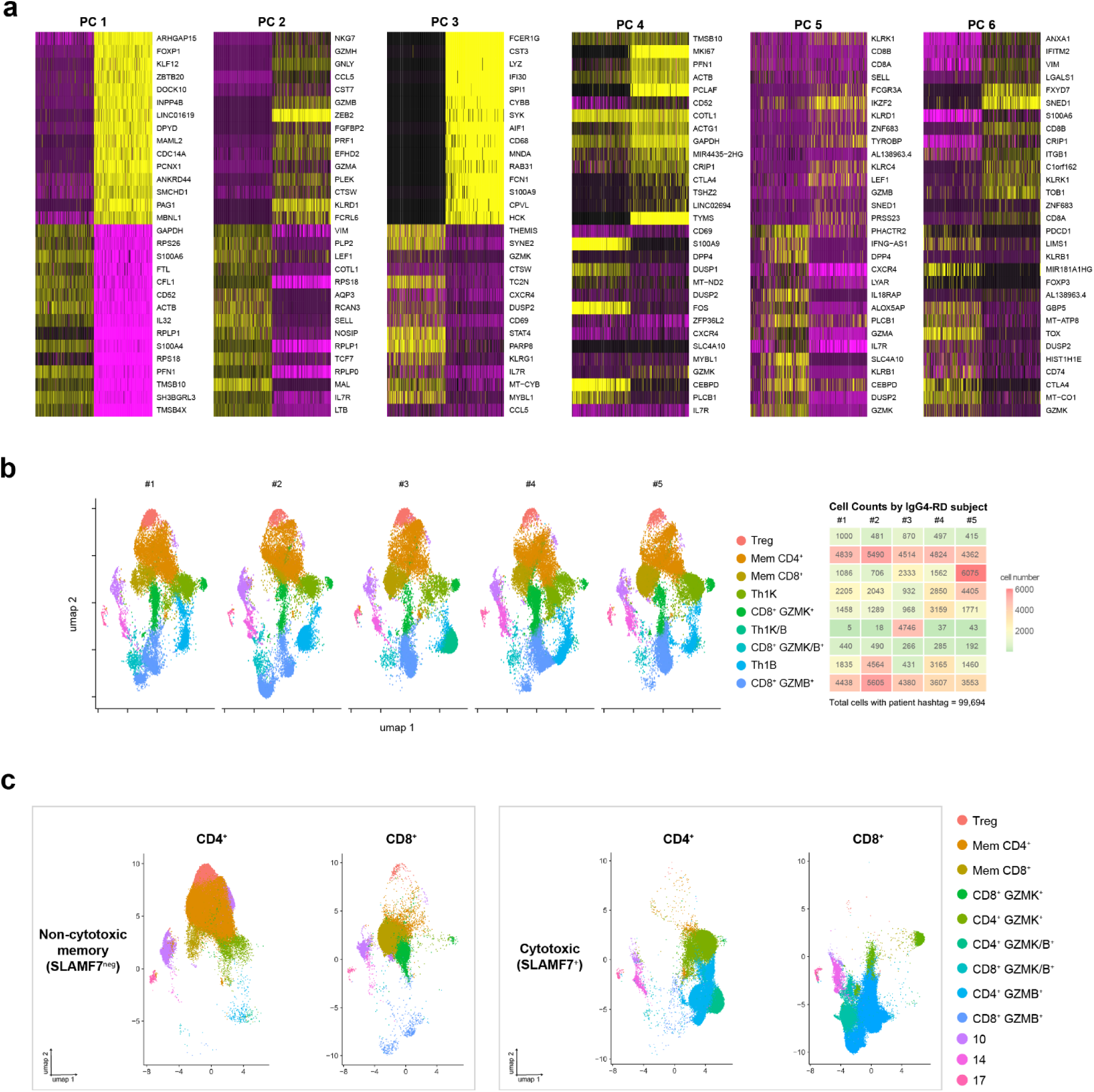
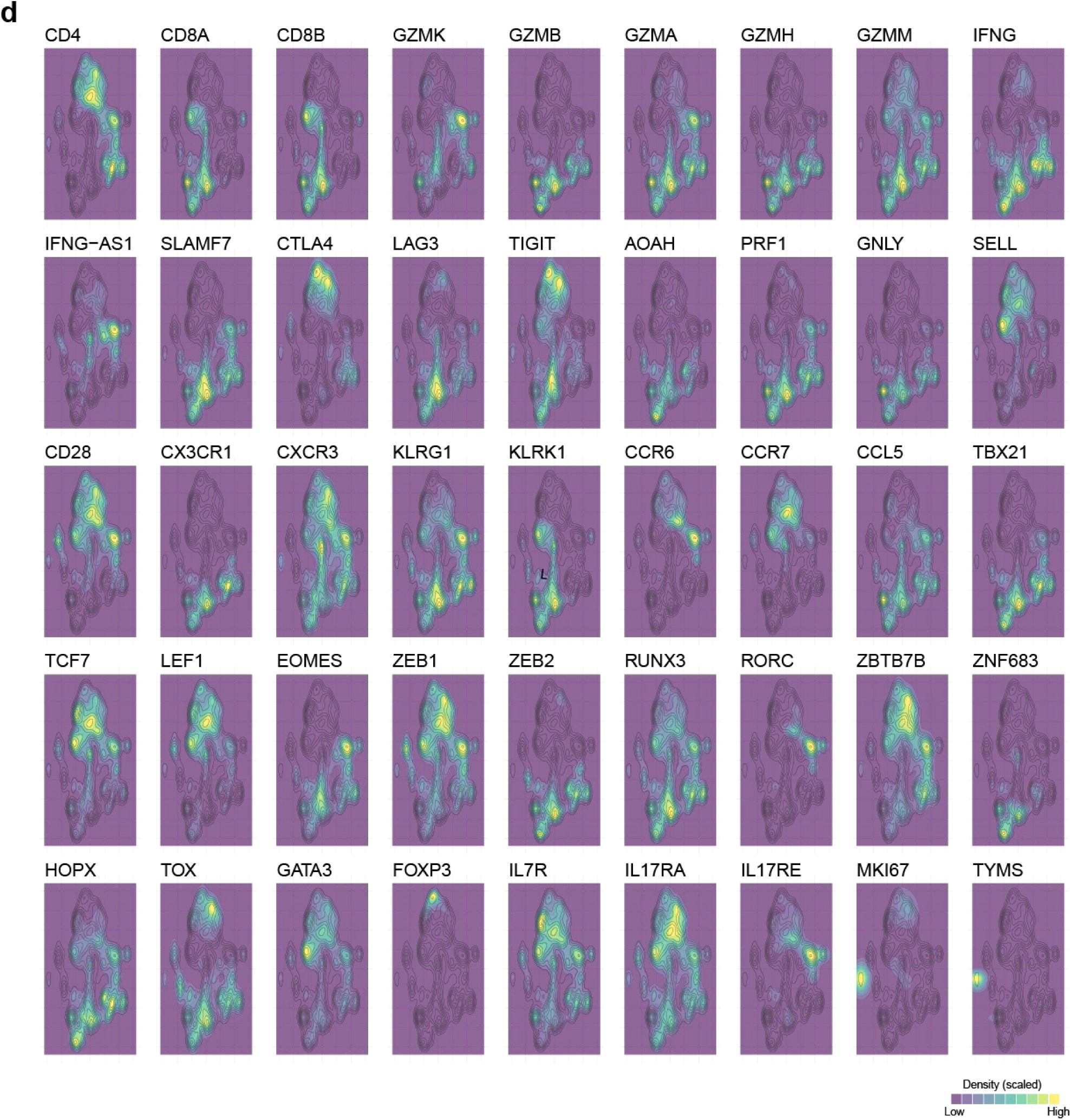
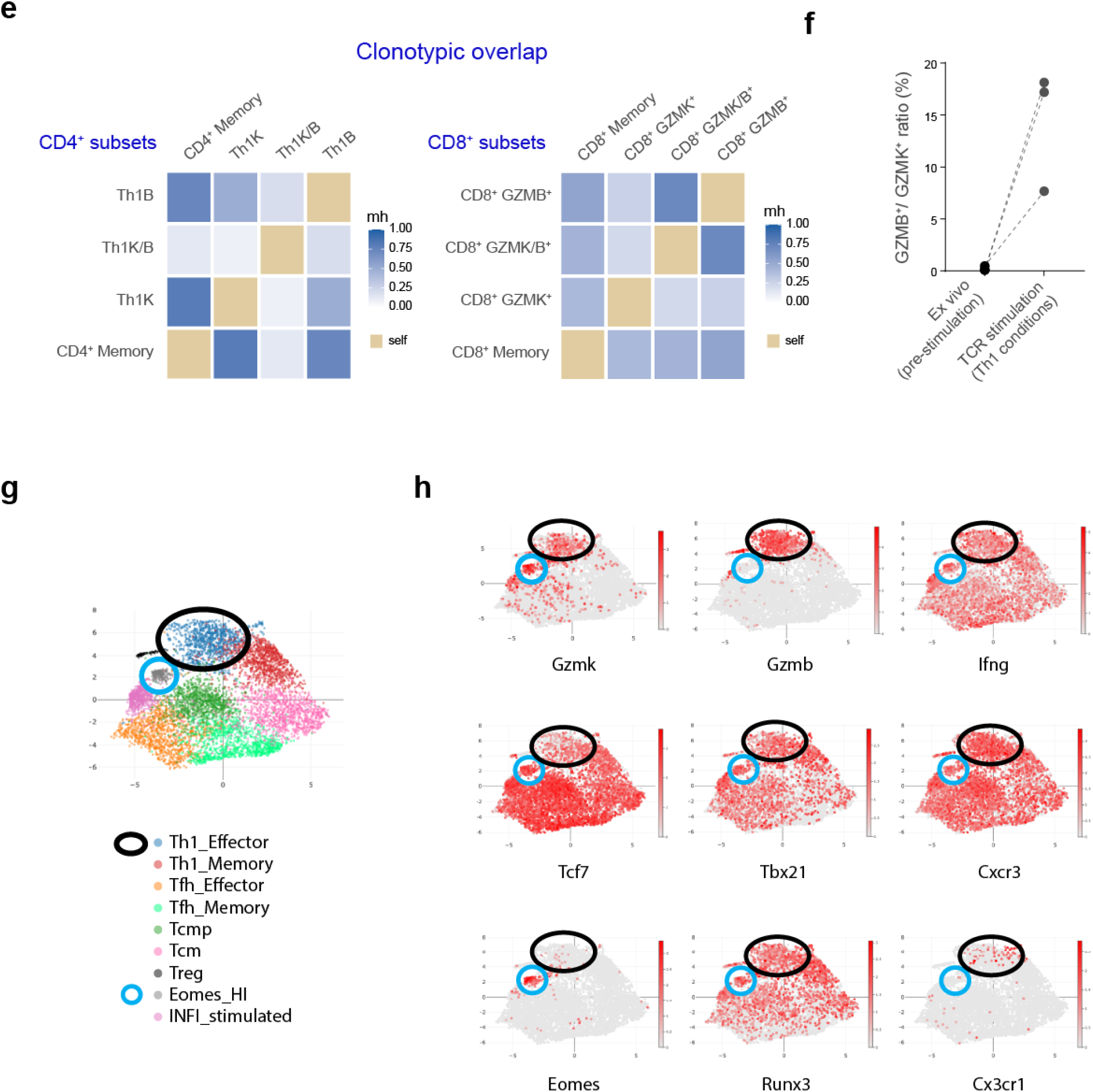
Granzyme-defined CD4⁺ states are shared across donors, clonally related, and conserved in mice. **a,** Heatmaps display scaled expression of top genes contributing to principal components 1 through 6 across all single-cell transcriptomes. **b,** Single-cell transcriptomes projected onto the UMAP coordinates used in Figure 2a, with data shown by patient origin as determined by antibody-derived hashtags. The heatmap on the right displays the number of cells contributed by each IgG4-RD subject to each cell cluster (n = 99,694 cells with patient hashtags). **c**, UMAP projection of the single cell transcriptomes derived from non-cytotoxic memory (CCR7⁻ CD45RA⁻ SLAMF7⁻) and cytotoxic (CCR7⁻ CD45RA⁻ SLAMF7⁺) subsets of CD4⁺ and CD8⁺ T cells. The cells were FACS-sorted and pooled from five individuals with IgG4-RD. Each population was processed in separate GEM reactions using the 10x Genomics platform and independently indexed for sequencing. **d,** Expression of selected genes projected onto UMAP coordinates used in Figure 2a. Each panel shows cell density contours (black lines) indicating the distribution of all cells, overlaid on a density heatmap of gene expression. **e**, Clonal overlap analysis between GZMK⁺ and GZMB⁺ CD4⁺ and CD8⁺ CTLs using the Morisita–Horn index (mh = 2×Σ(p_i×_q_i)_ / (Σp_i² + Σq_i²), where p_i and q_i are the proportional abundances of the i-th clonotype in the two samples being compared. It ranges from 0 (no similarity) to 1 (identical composition). Self comparisons are masked. **f**, Induction of GZMB expression in GZMK⁺ CD4⁺ CX3CR1^-^ T cells upon 48 h TCR stimulation in Th1-polarizing conditions (anti-CD3/CD28 + IL-2, IL-7, IL-12, IL-15), followed by 48 h rest in medium containing cytokines alone. **g-h,** Single-cell RNA sequencing data from Andreatta et al. 2022 of GP66 tetramer-positive CD4⁺ T cells from LCMV-infected mice is shown as a murine reference for comparison with human CD4⁺ Th1 cells described in this study^31^. UMAPs display (**e**) annotated cell clusters and (**f**) expression patterns of selected genes.

**Figure S3 (related to Figure 3):**
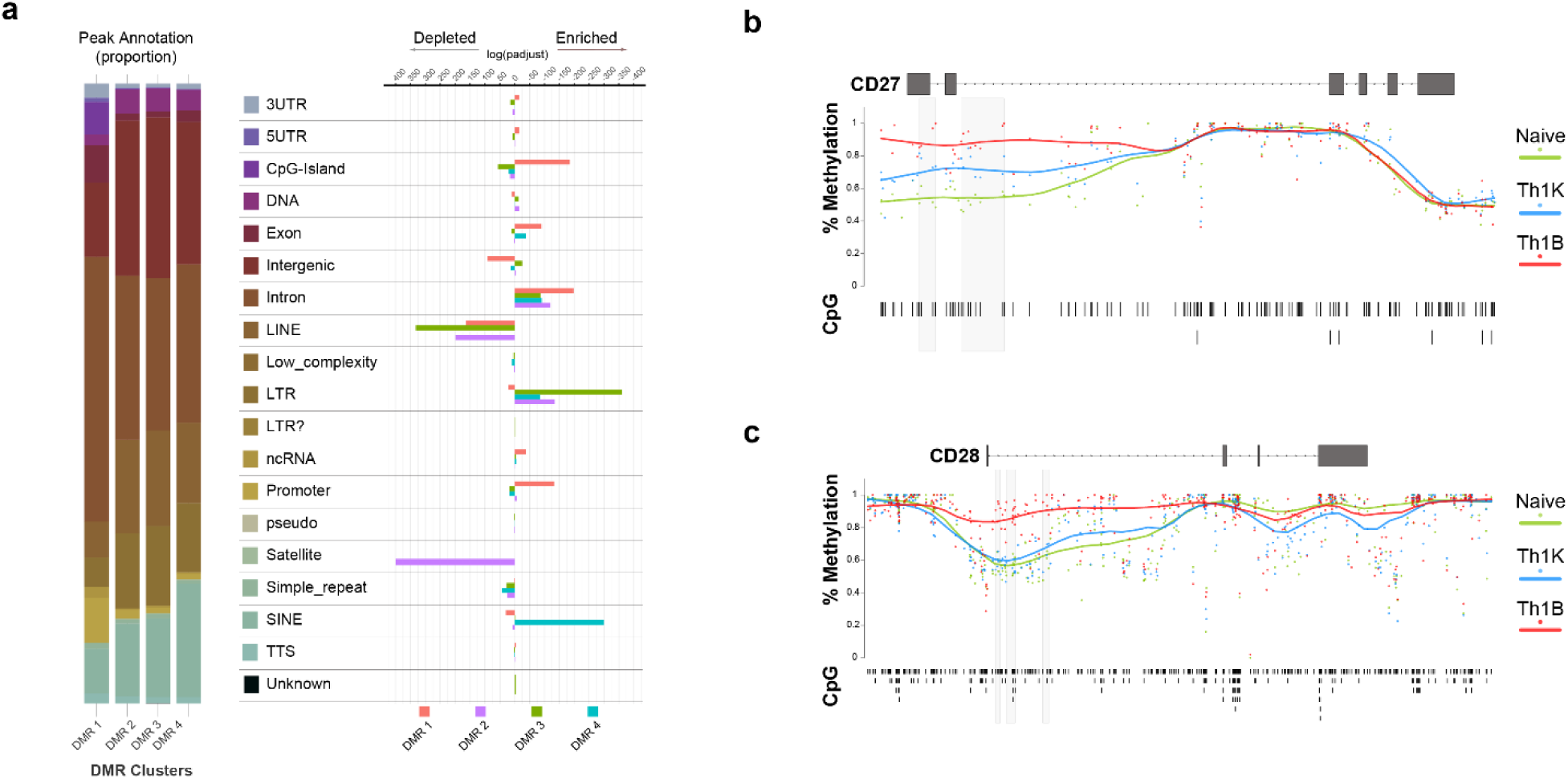
Genomic distribution of DMRs and CpG methylation at the CD27 and CD28 loci. **a,** Proportion and enrichment of DMR-associated genomic features, including CpG islands, promoters, exons, introns, and various repetitive elements. **b-c,** CpG methylation tracks for the CD27 (**b**) and CD28 (**c**) loci, illustrating the distribution and methylation status of individual CpG sites across naive CD4⁺, GZMK⁺ and GZMB⁺ CD4⁺ T cells. Differentially methylated regions are highlighted.

**Figure S4 (related to Figure 5):**
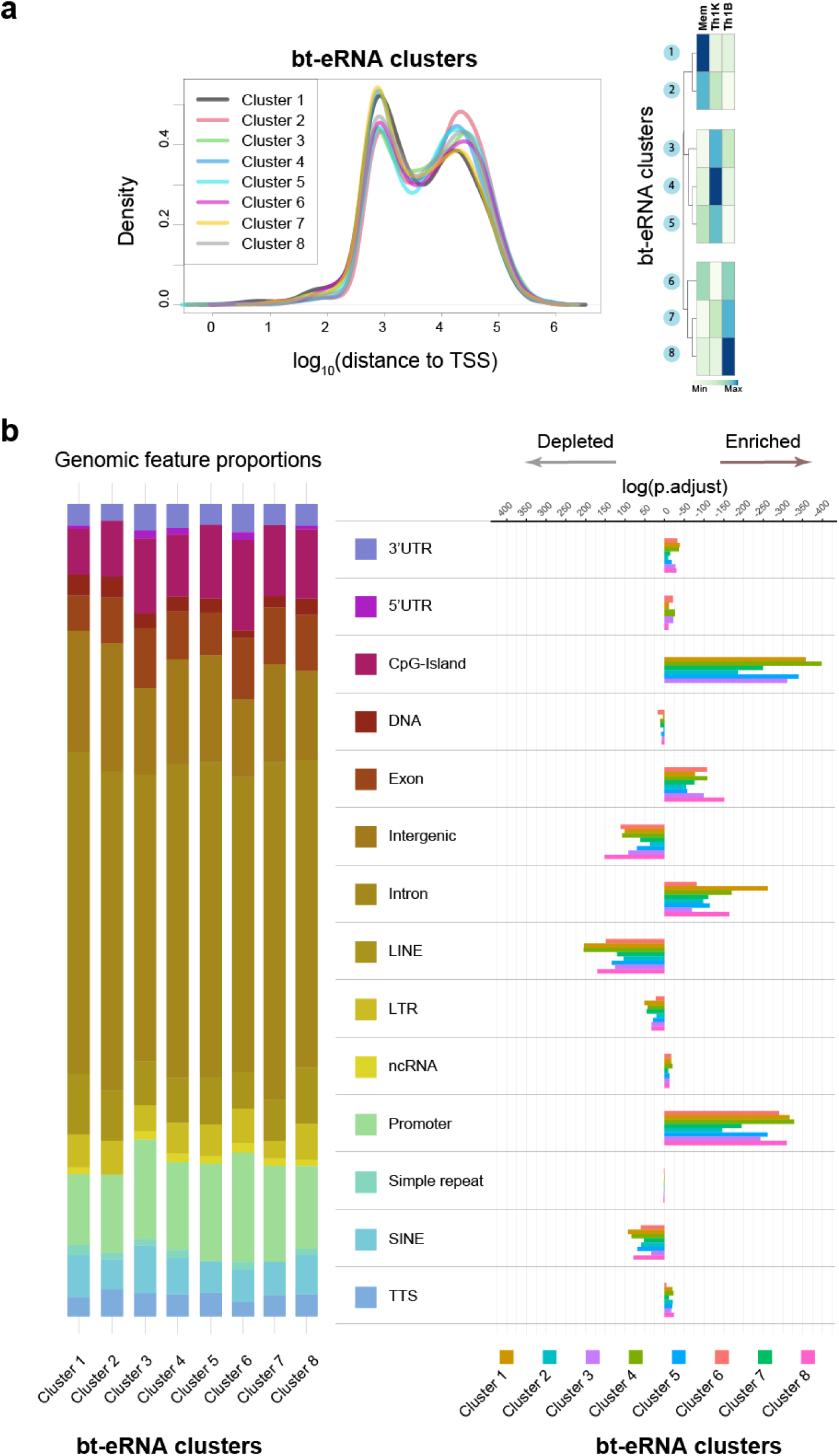
Genomic distribution of bt-eRNA clusters. **a,** Distribution of the distances from the bt-eRNA clusters to the nearest TSSs. **b,** Proportion and enrichment of genomic features associated with bt-eRNA clusters, relative to the genomic background.

**Figure S5 (related to Figure 6):**
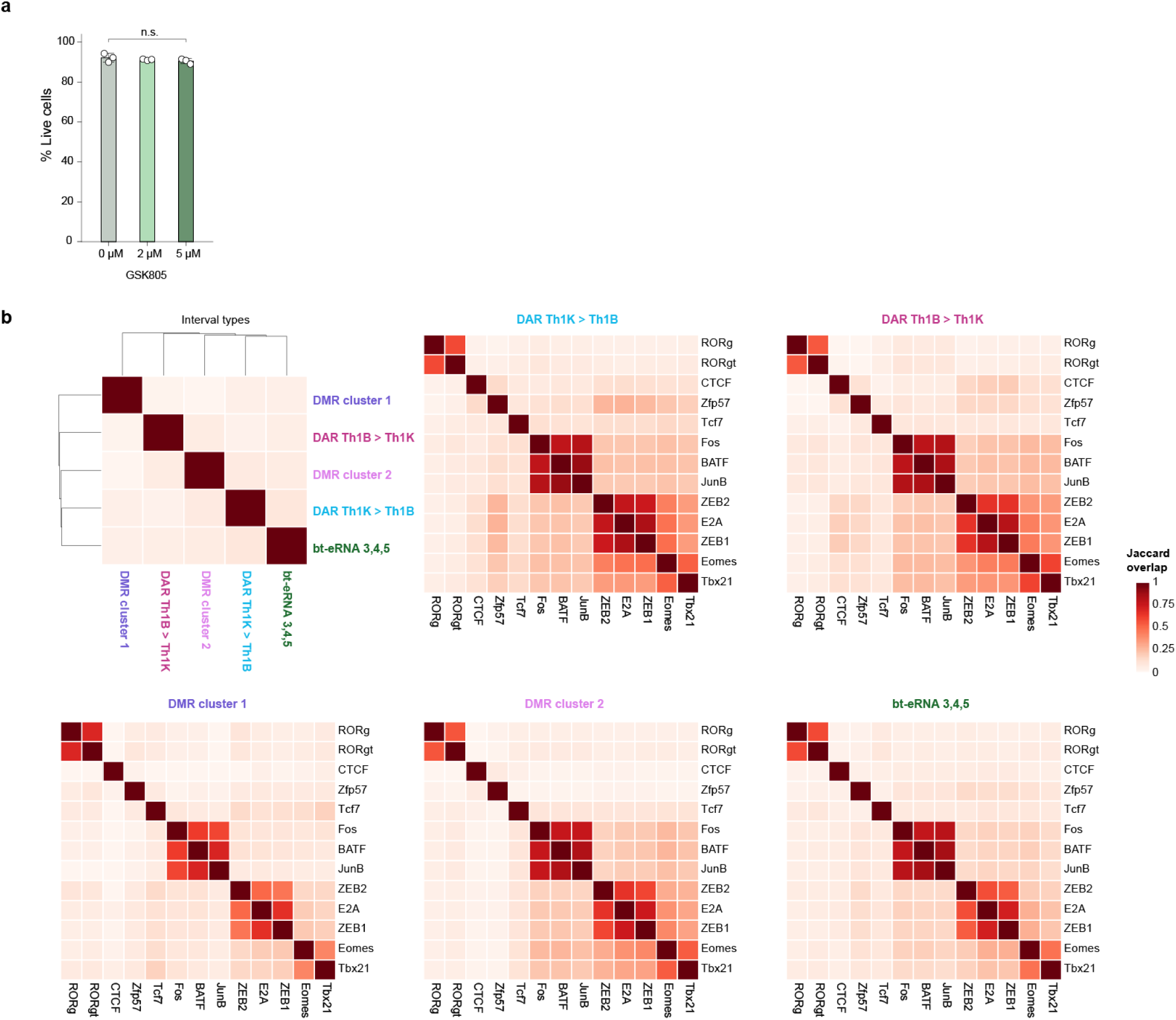
RORγt inhibition reduces Th1K effector output without loss of viability. **a,** Viability of *in vitro* cultured CD4⁺ T cells with increasing concentrations of GSK805 for the experiment described in Figure 6e. **b,** Jaccard overlap between the gene sets analyzed in Figure 6i by proximity to the type of genomic interval as well as stratified by the presence of selected TF-binding motifs (RORg, RORgt, EOMES, Tbx21, CTCF, Zfp57, Tcf7, Fos, JunB, BATF, E2A, ZEB1, ZEB2)

**Figure S6 (related to Figure 7):**
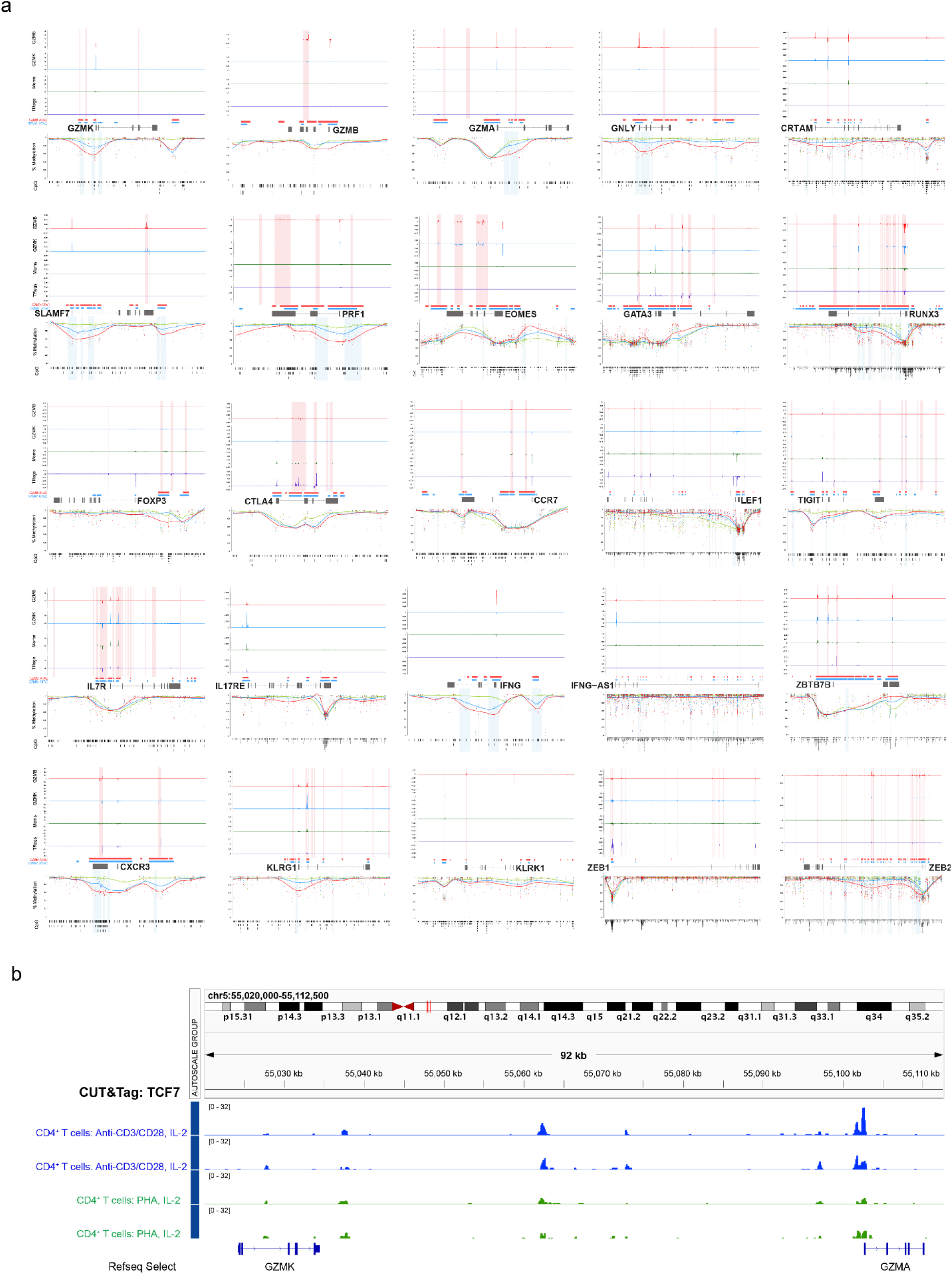
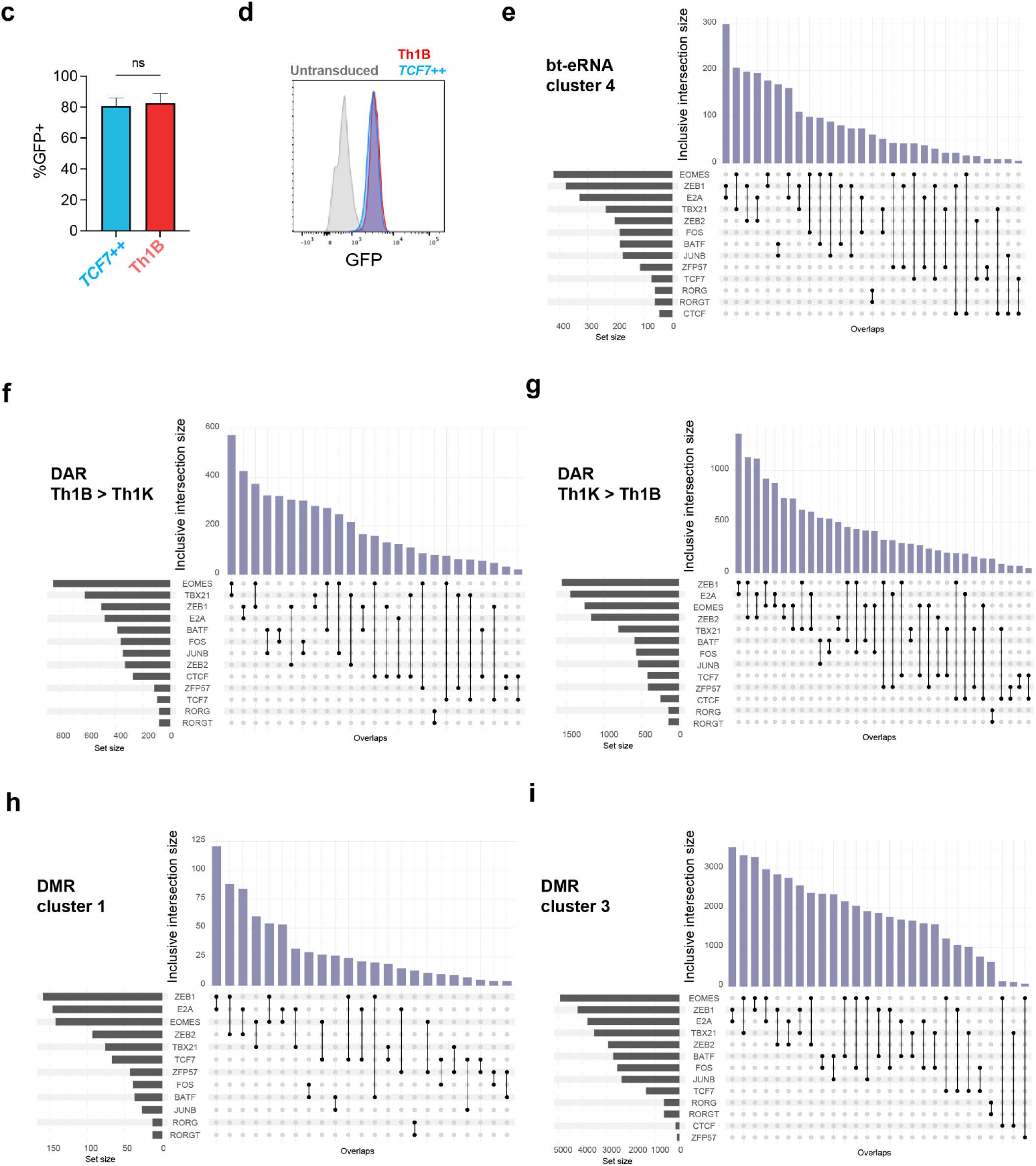
TCF1 binds Th1K-associated loci under Th1-polarizing conditions. **a,** Genomic tracks depicting transcription initiation events, bidirectionally transcribed enhancers, chromatin accessibility peaks, CpG methylation patterns and DMRs at the LEF1, ZEB1, ZEB2, IFNG, IFNG-AS1, CXCR3, GZMB, and GZMK loci. Plotting schemes follow the pattern in Figure 7a. **b,** CUT&Tag profiling of TCF1 binding in primary human CD4⁺ T cells stimulated in vitro under Th1K-polarizing conditions (anti-CD3/CD28 + IL-2, IL-7, IL-12, IL-15, anti-IL-4, and anti-IL-17) or control conditions (PHA and IL-2 alone, without Th1-polarizing cytokines or blocking antibodies). **c-d,** Assessment of lentiviral transduction efficiency based on GFP reporter gene expression. Cells were either left untransduced or transduced with lentiviral vectors co-expressing either *TCF7* and *GFP* or *GFP* alone. %GFP⁺ cells from four biological replicates (mean ± SEM, unpaired t-test) are shown. n.s., not significant (**c**). Histogram of GFP MFI in GZMB⁺ CD4⁺ T cells following transduction with *TCF7*-expressing or control lentiviral vectors (**d**). Untransduced cells are shown for comparison. **e-i,** UpSet plots showing inclusive intersections among genes proximal to TF binding motifs enriched in (**e**) bt-eRNA cluster 4, (**f**) DARs: Th1B > Th1K, (**g**) DARs: Th1K > Th1B, (**h**) DMR cluster 1 and (**i**) DMR cluster 2.

**Figure S7 (related to Figure 8):**
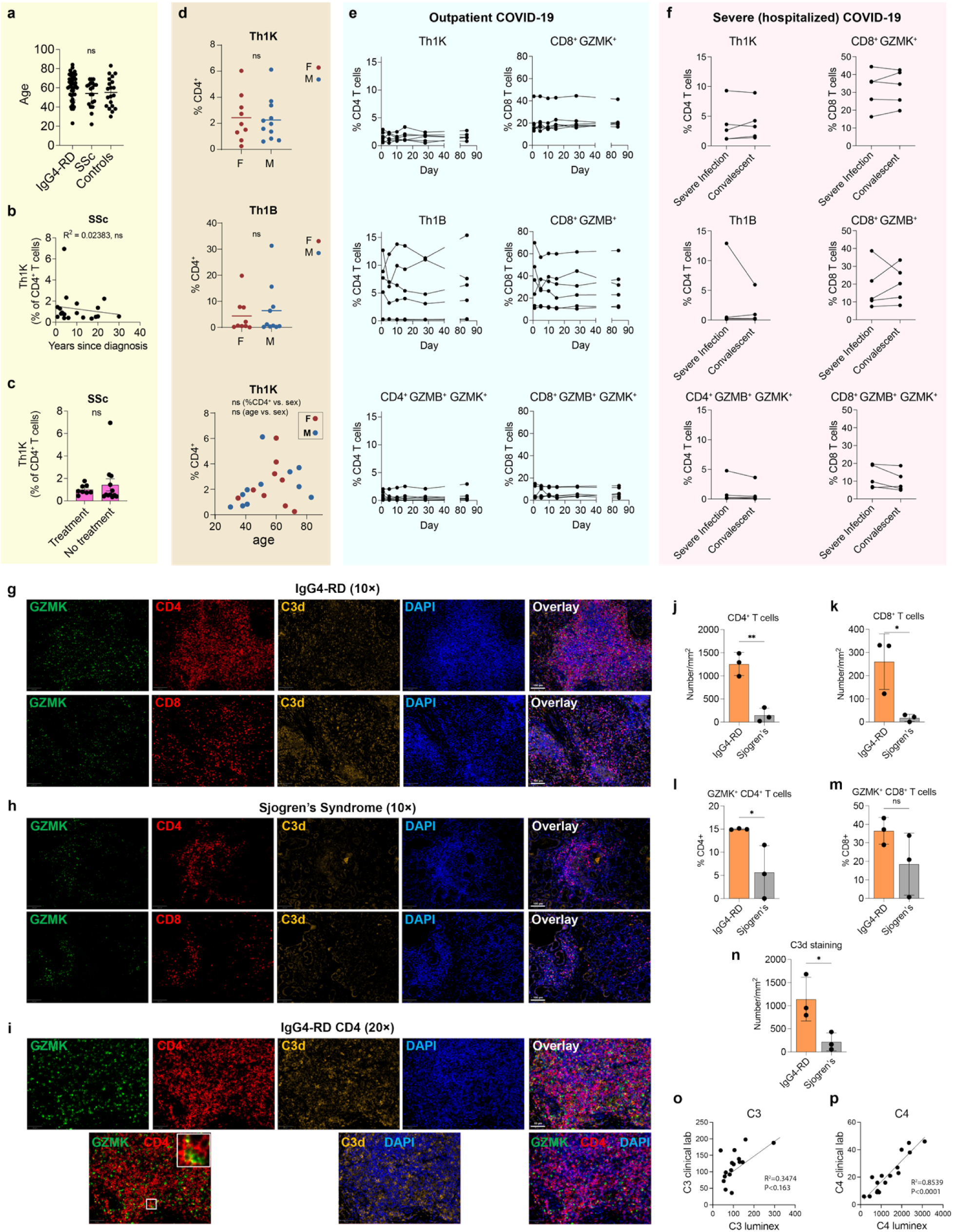
Cohort demographic analyses and complement deposition. **a,** Age distribution of IgG4-RD, SSc and control cohorts (mean ± SD; one-way ANOVA). **b-c,** Relationship between frequency of Th1K cells and years since diagnosis in the SSc cohort (simple linear regression) (**b**) and comparison based on treatment status (Student’s t-test) (**c**). **d,** Proportion of Th1K and Th1B in CD4⁺ T cells among healthy human donors, stratified by sex and age (simple linear regression). **e,** Frequency of CD4⁺ T cells (left) and CD8⁺ T cells (right) over time in outpatients with acute COVID-19 (n=6), with GZMK⁺, GZMK⁺ GZMB⁺ and GZMB⁺ subsets shown separately. **f,** Frequency of CD4⁺ T cells (left) and CD8⁺ T cells (right) in patients hospitalized with COVID-19, compared to matched convalescent samples (n=5), with GZMK⁺, GZMK⁺ GZMB⁺ and GZMB⁺ subsets shown separately. **g-i,** Representative multiplex immunofluorescence images of affected salivary glands from individuals with (**g**) IgG4-RD and (**h**) Sjogren’s syndrome stained for GZMK, CD4, C3d and DAPI, shown at 10× (**g,h**) and 20× (**i**) magnification. **j-n,** Quantification of the density of infiltrating (**j**) CD4⁺ T cells, (**k**) CD8⁺ T cells, (**l**) GZMK⁺ CD4⁺ T cells, (**m**) GZMK⁺ CD8⁺ T cells and (**n**) C3d⁺ cells in the affected salivary glands of patients with IgG4RD (n=3) and Sjogren’s syndrome (n=3) (unpaired Student’s t-test). **o-p,** Correlation between Luminex assay measurements in plasma samples and clinical laboratory values obtained from patient serum for (**o**) C3 and (**p**) C4 (simple linear regression). ns=not significant, *=p<0.05, **=p<0.01, ***=p<0.001, ****=p<0.0001.

## REFERENCES

1. Ivashkiv, L.B. (2018). IFNγ: signalling, epigenetics and roles in immunity, metabolism, disease and cancer immunotherapy. Nat. Rev. Immunol. 18, 545–558.

2. Szabo, S.J., Kim, S.T., Costa, G.L., Zhang, X., Fathman, C.G., and Glimcher, L.H. (2000). A novel transcription factor, T-bet, directs Th1 lineage commitment. Cell 100, 655–669.

3. Cruz-Guilloty, F., Pipkin, M.E., Djuretic, I.M., Levanon, D., Lotem, J., Lichtenheld, M.G., Groner, Y., and Rao, A. (2009). Runx3 and T-box proteins cooperate to establish the transcriptional program of effector CTLs. J. Exp. Med. 206, 51–59.

4. Terekhova, M., Swain, A., Bohacova, P., Aladyeva, E., Arthur, L., Laha, A., Mogilenko, D.A., Burdess, S., Sukhov, V., Kleverov, D., et al. (2023). Single-cell atlas of healthy human blood unveils age-related loss of NKG2C+GZMB-CD8+ memory T cells and accumulation of type 2 memory T cells. Immunity 56, 2836– 2854.e9.

5. Oh, D.Y., Kwek, S.S., Raju, S.S., Li, T., McCarthy, E., Chow, E., Aran, D., Ilano, A., Pai, C.-C.S., Rancan, C., et al. (2020). Intratumoral CD4+ T cells mediate anti-tumor cytotoxicity in human bladder cancer. Cell 181, 1612–1625.e13.

6. Cachot, A., Bilous, M., Liu, Y.-C., Li, X., Saillard, M., Cenerenti, M., Rockinger, G.A., Wyss, T., Guillaume, P., Schmidt, J., et al. (2021). Tumor-specific cytolytic CD4 T cells mediate immunity against human cancer. Sci. Adv. 7, eabe3348.

7. Mattoo, H., Mahajan, V.S., Maehara, T., Deshpande, V., Della-Torre, E., Wallace, Z.S., Kulikova, M., Drijvers, J.M., Daccache, J., Carruthers, M.N., et al. (2016). Clonal expansion of CD4(+) cytotoxic T lymphocytes in patients with IgG4-related disease. J. Allergy Clin. Immunol. 138, 825–838.

8. Brown, D.M., Lee, S., Garcia-Hernandez, M. de la L., and Swain, S.L. (2012). Multifunctional CD4 cells expressing gamma interferon and perforin mediate protection against lethal influenza virus infection. J. Virol. 86, 6792–6803.

9. Mucida, D., Husain, M.M., Muroi, S., van Wijk, F., Shinnakasu, R., Naoe, Y., Reis, B.S., Huang, Y., Lambolez, F., Docherty, M., et al. (2013). Transcriptional reprogramming of mature CD4^+^ helper T cells generates distinct MHC class II-restricted cytotoxic T lymphocytes. Nat. Immunol. 14, 281–289.

10. Groom, J.R., and Luster, A.D. (2011). CXCR3 ligands: redundant, collaborative and antagonistic functions. Immunol. Cell Biol. 89, 207–215.

11. Lord, G.M., Rao, R.M., Choe, H., Sullivan, B.M., Lichtman, A.H., Luscinskas, F.W., and Glimcher, L.H. (2005). T-bet is required for optimal proinflammatory CD4+ T-cell trafficking. Blood 106, 3432–3439.

12. Xie, T., Du, Y., Wang, Q., Zhang, H., Wei, K., Chi, X., Bai, X., Fu, Y., Peng, Z., Zhu, Y., et al. (2026). A unique CD4^+^ T cell subset expressing granzyme K is regulated by transcription factor EOMES and important for T cell-mediated intestinal inflammation. Nat. Immunol. 27, 1212–1223.

13. Aoyagi, R., Maehara, T., Koga, R., Munemura, R., Tomonaga, T., Murakami, Y., Doi, A., Yamamoto, H., Kiyoshima, T., Kawano, S., et al. (2024). Single-cell transcriptomics reveals granzyme K-expressing cytotoxic Tfh cells in tertiary lymphoid structures in IgG4-RD. J. Allergy Clin. Immunol. 153, 513–520.e10.

14. Chen, H., Sameshima, J., Yokomizo, S., Sueyoshi, T., Nagano, H., Miyahara, Y., Sakamoto, T., Fujii, S., Kiyoshima, T., Guy, T., et al. (2023). Expansion of CD4+ cytotoxic T lymphocytes with specific gene expression patterns may contribute to suppression of tumor immunity in oral squamous cell carcinoma: single-cell analysis and in vitro experiments. Front. Immunol. 14, 1305783.

15. Shohdy, K.S., Almeldin, D.S., Ghaly, R., Kassem, L., and Pagani, O. (2022). Prognostic impact of cytotoxic CD4 T cells in tumor immune microenvironment of patients with breast cancer. J. Immunother. Precis. Oncol. 5, 7–9.

16. Ma, J., Tibbitt, C.A., Georén, S.K., Christian, M., Murrell, B., Cardell, L.-O., Bachert, C., and Coquet, J.M. (2021). Single-cell analysis pinpoints distinct populations of cytotoxic CD4+ T cells and an IL-10+CD109+ TH2 cell population in nasal polyps. Sci. Immunol. 6. 10.1126/sciimmunol.abg6356.

17. Koga, R., Maehara, T., Aoyagi, R., Munemura, R., Murakami, Y., Doi, A., Kono, M., Yamamoto, H., Niiro, H., Kiyoshima, T., et al. (2024). Granzyme K- and amphiregulin-expressing cytotoxic T cells and activated extrafollicular B cells are potential drivers of IgG4-related disease. J. Allergy Clin. Immunol. 153, 1095– 1112.

18. Jia, F., Jiang, S., Zhang, J., Fu, Q., Zhang, X., and Ye, Y. (2022). A preliminary study of frequency and clinical relevance of cytotoxic peripheral CD4 and CD8 T cells in patients with anti-MDA5 positive dermatomyositis. Rheumatol. Immunol. Res. 3, 136–142.

19. Munemura, R., Maehara, T., Murakami, Y., Koga, R., Aoyagi, R., Kaneko, N., Doi, A., Perugino, C.A., Della-Torre, E., Saeki, T., et al. (2022). Distinct disease-specific Tfh cell populations in 2 different fibrotic diseases: IgG4-related disease and Kimura disease. J. Allergy Clin. Immunol. 150, 440–455.e17.

20. Hashimoto, K., Kojima-Ishiyama, M., Inokuchi, H., Tagami, M., Sasaki, T., Mizuguchi, K., Okazaki, Y., Taniuchi, I., Ishigaki, K., Hirose, N., et al. (2026). CD4 CTLs in supercentenarians: Signs of adaptive expansion in healthy aging. Cell Rep., 117728.

21. Oh, D.Y., and Fong, L. (2021). Cytotoxic CD4+ T cells in cancer: Expanding the immune effector toolbox. Immunity 54, 2701–2711.

22. Ivanov, I.I., McKenzie, B.S., Zhou, L., Tadokoro, C.E., Lepelley, A., Lafaille, J.J., Cua, D.J., and Littman, D.R. (2006). The orphan nuclear receptor RORgammat directs the differentiation program of proinflammatory IL-17+ T helper cells. Cell 126, 1121–1133.

23. Sun, Z., Unutmaz, D., Zou, Y.R., Sunshine, M.J., Pierani, A., Brenner-Morton, S., Mebius, R.E., and Littman, D.R. (2000). Requirement for RORgamma in thymocyte survival and lymphoid organ development. Science 288, 2369–2373.

24. Eberl, G., Marmon, S., Sunshine, M.-J., Rennert, P.D., Choi, Y., and Littman, D.R. (2004). An essential function for the nuclear receptor RORgamma(t) in the generation of fetal lymphoid tissue inducer cells. Nat. Immunol. 5, 64–73.

25. Sefik, E., Geva-Zatorsky, N., Oh, S., Konnikova, L., Zemmour, D., McGuire, A.M., Burzyn, D., Ortiz-Lopez, A., Lobera, M., Yang, J., et al. (2015). Individual intestinal symbionts induce a distinct population of RORγ^+^ regulatory T cells. Science 349, 993–997.

26. Okada, S., Markle, J.G., Deenick, E.K., Mele, F., Averbuch, D., Lagos, M., Alzahrani, M., Al-Muhsen, S., Halwani, R., Ma, C.S., et al. (2015). Impairment of immunity to Candida and Mycobacterium in humans with bi-allelic RORC mutations. Science 349, 606–613.

27. Maehara, T., Kaneko, N., Perugino, C.A., Mattoo, H., Kers, J., Allard-Chamard, H., Mahajan, V.S., Liu, H., Murphy, S.J., Ghebremichael, M., et al. (2020). Cytotoxic CD4+ T lymphocytes may induce endothelial cell apoptosis in systemic sclerosis. J. Clin. Invest. 130, 2451–2464.

28. Liang, C., Spoerl, S., Xiao, Y., Habenicht, K.M., Haeusl, S.S., Sandner, I., Winkler, J., Strieder, N., Eder, R., Stanewsky, H., et al. (2024). Oligoclonal CD4+CXCR5+ T cells with a cytotoxic phenotype appear in tonsils and blood. Commun. Biol. 7, 879.

29. Pulvirenti, N., Silvetri, Y., Clemente, F., Bosotti, R., Carelli, E., Moschetti, G., Gruarin, P., Vasco, C., Crosti, M.C., Sarnicola, M.L., et al. (2024). Characterization of human CD4+EOMES+GzmK+ T-cell subsets unveils an uncoupling of suppressive functions from IL-10-producing capacities. Eur. J. Immunol. 54, e2350675.

30. Petermann, F., Pękowska, A., Johnson, C.A., Jankovic, D., Shih, H.-Y., Jiang, K., Hudson, W.H., Brooks, S.R., Sun, H.-W., Villarino, A.V., et al. (2019). The magnitude of IFN-γ responses is fine-tuned by DNA architecture and the non-coding transcript of Ifng-as1. Mol. Cell 75, 1229–1242.e5.

31. Andreatta, M., Tjitropranoto, A., Sherman, Z., Kelly, M.C., Ciucci, T., and Carmona, S.J. (2022). A CD4+ T cell reference map delineates subtype-specific adaptation during acute and chronic viral infections. Elife 11

32. Preglej, T., Hamminger, P., Luu, M., Bulat, T., Andersen, L., Göschl, L., Stolz, V., Rica, R., Sandner, L., Waltenberger, D., et al. (2020). Histone deacetylases 1 and 2 restrain CD4+ cytotoxic T lymphocyte differentiation. JCI Insight 5

33. Kaplan, M.J., Lu, Q., Wu, A., Attwood, J., and Richardson, B. (2004). Demethylation of promoter regulatory elements contributes to perforin overexpression in CD4+ lupus T cells. J. Immunol. 172, 3652–3661.

34. Cornacchia, E., Golbus, J., Maybaum, J., Strahler, J., Hanash, S., and Richardson, B. (1988). Hydralazine and procainamide inhibit T cell DNA methylation and induce autoreactivity. J. Immunol. 140, 2197–2200.

35. Mahajan, V.S., Mattoo, H., Sun, N., Viswanadham, V., Yuen, G.J., Allard-Chamard, H., Ahmad, M., Murphy, S.J.H., Cariappa, A., Tuncay, Y., et al. (2021). B1a and B2 cells are characterized by distinct CpG modification states at DNMT3A-maintained enhancers. Nat. Commun. 12, 2208.

36. Jansz, N. (2019). DNA methylation dynamics at transposable elements in mammals. Essays Biochem. 63, 677–689.

37. Chen, Y., Zander, R.A., Wu, X., Schauder, D.M., Kasmani, M.Y., Shen, J., Zheng, S., Burns, R., Taparowsky, E.J., and Cui, W. (2021). BATF regulates progenitor to cytolytic effector CD8+ T cell transition during chronic viral infection. Nat. Immunol. 22, 996–1007.

38. Schnoegl, D., Hiesinger, A., Huntington, N.D., and Gotthardt, D. (2023). AP-1 transcription factors in cytotoxic lymphocyte development and antitumor immunity. Curr. Opin. Immunol. 85, 102397.

39. Liu, J., Zhu, S., Hu, W., Zhao, X., Shan, Q., Peng, W., and Xue, H.-H. (2023). CTCF mediates CD8+ effector differentiation through dynamic redistribution and genomic reorganization. J. Exp. Med. 220.

40. Melgar, M.F., Collins, F.S., and Sethupathy, P. (2011). Discovery of active enhancers through bidirectional expression of short transcripts. Genome Biol. 12, R113.

41. Oguchi, A., Suzuki, A., Komatsu, S., Yoshitomi, H., Bhagat, S., Son, R., Bonnal, R.J.P., Kojima, S., Koido, M., Takeuchi, K., et al. (2024). An atlas of transcribed enhancers across helper T cell diversity for decoding human diseases. Science 385, eadd8394.

42. Emery, P., Durand, B., Mach, B., and Reith, W. (1996). RFX proteins, a novel family of DNA binding proteins conserved in the eukaryotic kingdom. Nucleic Acids Res. 24, 803–807.

43. Song, X., Zhu, S., Shi, P., Liu, Y., Shi, Y., Levin, S.D., and Qian, Y. (2011). IL-17RE is the functional receptor for IL-17C and mediates mucosal immunity to infection with intestinal pathogens. Nat. Immunol. 12, 1151–1158.

44. Shan, Q., Li, X., Chen, X., Zeng, Z., Zhu, S., Gai, K., Peng, W., and Xue, H.-H. (2021). Tcf1 and Lef1 provide constant supervision to mature CD8+ T cell identity and function by organizing genomic architecture. Nat. Commun. 12, 5863.

45. Jonsson, A.H., Zhang, F., Dunlap, G., Gomez-Rivas, E., Watts, G.F.M., Faust, H.J., Rupani, K.V., Mears, J.R., Meednu, N., Wang, R., et al. (2022). Granzyme K+ CD8 T cells form a core population in inflamed human tissue. Sci. Transl. Med. 14, eabo0686.

46. Perugino, C.A., Kaneko, N., Maehara, T., Mattoo, H., Kers, J., Allard-Chamard, H., Mahajan, V.S., Liu, H., Della-Torre, E., Murphy, S.J.H., et al. (2021). CD4+ and CD8+ cytotoxic T lymphocytes may induce mesenchymal cell apoptosis in IgG4-related disease. J. Allergy Clin. Immunol. 147, 368–382.

47. Zaunders, J.J., Dyer, W.B., Wang, B., Munier, M.L., Miranda-Saksena, M., Newton, R., Moore, J., Mackay, C.R., Cooper, D.A., Saksena, N.K., et al. (2004). Identification of circulating antigen-specific CD4+ T lymphocytes with a CCR5+, cytotoxic phenotype in an HIV-1 long-term nonprogressor and in CMV infection. Blood 103, 2238–2247.

48. Walker, B.D. (2007). Elite control of HIV Infection: implications for vaccines and treatment. Top. HIV Med. 15, 134–136.

49. Meckiff, B.J., Ramírez-Suástegui, C., Fajardo, V., Chee, S.J., Kusnadi, A., Simon, H., Eschweiler, S., Grifoni, A., Pelosi, E., Weiskopf, D., et al. (2020). Imbalance of regulatory and cytotoxic SARS-CoV-2-reactive CD4+ T cells in COVID-19. Cell 183, 1340–1353.e16.

50. Katz, G., Perugino, C., Wallace, Z.S., Jiang, B., Guy, T., McMahon, G.A., Jha, I., Zhang, Y., Liu, H., Fernandes, A.D., et al. (2024). Multiorgan involvement and circulating IgG1 predict hypocomplementaemia in IgG4-related disease. Ann. Rheum. Dis., ard – 2024–225846.

51. Donado, C.A., Theisen, E., Zhang, F., Nathan, A., Fairfield, M.L., Rupani, K.V., Jones, D., Johannes, K.P., Accelerating Medicines Partnership RA/SLE Network, Raychaudhuri, S., et al. (2025). Granzyme K activates the entire complement cascade. Nature 641, 211–221.

52. Lan, F., Li, J., Miao, W., Sun, F., Duan, S., Song, Y., Yao, J., Wang, X., Wang, C., Liu, X., et al. (2025). GZMK-expressing CD8+ T cells promote recurrent airway inflammatory diseases. Nature 638, 490–498.

53. Ogishi, M., Puchan, J., Yang, R., Arias, A.A., Han, J.E., Nguyen, T., Gutiérrez-Cózar, R., Conil, C., Seeleuthner, Y., Rinchai, D., et al. (2025). Human LY9 governs CD4^+^ T cell IFN-γ immunity to *Mycobacterium tuberculosis*. Science Immunology 10, eads7377.

54. Cai, Y., Wang, Y., Shi, C., Dai, Y., Li, F., Xu, Y., Zhang, P., Kong, F., Deng, G., Wen, Z., et al. (2022). Single-cell immune profiling reveals functional diversity of T cells in tuberculous pleural effusion. J. Exp. Med. 219 (3): e20211777.

55. Munier, C.M.L., van Bockel, D., Bailey, M., Ip, S., Xu, Y., Alcantara, S., Liu, S.M., Denyer, G., Kaplan, W., Suzuki, K., et al. (2016). The primary immune response to Vaccinia virus vaccination includes cells with a distinct cytotoxic effector CD4 T-cell phenotype. Vaccine 34, 5251–5261.

56. Amyes, E., Hatton, C., Montamat-Sicotte, D., Gudgeon, N., Rickinson, A.B., McMichael, A.J., and Callan, M.F.C. (2003). Characterization of the CD4+ T cell response to Epstein-Barr virus during primary and persistent infection. J. Exp. Med. 198, 903–911.

57. Fernandez, S., French, M.A., and Price, P. (2011). Immunosenescent CD57+CD4+ T-cells accumulate and contribute to interferon-γ responses in HIV patients responding stably to ART. Dis. Markers 31, 337–342.

58. Wang, Y., Bai, J., Li, F., Wang, H., Fu, X., Zhao, T., Xu, W., Zhang, J., Ni, B., and Wu, Y. (2009). Characteristics of expanded CD4+CD28null T cells in patients with chronic hepatitis B. Immunol. Invest. 38, 434–446.

59. Gilani, S.R., Vuga, L.J., Lindell, K.O., Gibson, K.F., Xue, J., Kaminski, N., Valentine, V.G., Lindsay, E.K., George, M.P., Steele, C., et al. (2010). CD28 down-regulation on circulating CD4 T-cells is associated with poor prognoses of patients with idiopathic pulmonary fibrosis. PLoS One 5, e8959.

60. Warrington, K.J., Takemura, S., Goronzy, J.J., and Weyand, C.M. (2001). CD4+,CD28-T cells in rheumatoid arthritis patients combine features of the innate and adaptive immune systems. Arthritis Rheum. 44, 13–20.

61. Studer, S.M., George, M.P., Zhu, X., Song, Y., Valentine, V.G., Stoner, M.W., Sethi, J., Steele, C., and Duncan, S.R. (2008). CD28 down-regulation on CD4 T cells is a marker for graft dysfunction in lung transplant recipients. Am. J. Respir. Crit. Care Med. 178, 765–773.

62. Pawlik, A., Florczak, M., Masiuk, M., Dutkiewicz, G., Machalinski, B., Rozanski, J., Domanski, L., and Gawrońska-Szklarz, B. (2003). The expansion of CD4+CD28-T cells in patients with chronic kidney graft rejection. Transplant. Proc. 35, 2902–2904.

63. Dominguez, C.X., Amezquita, R.A., Guan, T., Marshall, H.D., Joshi, N.S., Kleinstein, S.H., and Kaech, S.M. (2015). The transcription factors ZEB2 and T-bet cooperate to program cytotoxic T cell terminal differentiation in response to LCMV viral infection. J. Exp. Med. 212, 2041–2056.

64. Albrecht, I., Niesner, U., Janke, M., Menning, A., Loddenkemper, C., Kühl, A.A., Lepenies, I., Lexberg, M.H., Westendorf, K., Hradilkova, K., et al. (2010). Persistence of effector memory Th1 cells is regulated by Hopx. Eur. J. Immunol. 40, 2993–3006.

65. Goto, M., Takahashi, H., Yoshida, R., Itamiya, T., Nakano, M., Nagafuchi, Y., Harada, H., Shimizu, T., Maeda, M., Kubota, A., et al. (2024). Age-associated CD4+ T cells with B cell-promoting functions are regulated by ZEB2 in autoimmunity. Sci. Immunol. 9, eadk1643.

66. Derycke, L., Eyerich, S., Van Crombruggen, K., Pérez-Novo, C., Holtappels, G., Deruyck, N., Gevaert, P., and Bachert, C. (2014). Mixed T helper cell signatures in chronic rhinosinusitis with and without polyps. PLoS One 9, e97581.

67. Peng, H., Liu, Y., Tian, J., Ma, J., Tang, X., Rui, K., Tian, X., Mao, C., Lu, L., Xu, H., et al. (2015). The long noncoding RNA IFNG-AS1 promotes T helper type 1 cells response in patients with Hashimoto’s thyroiditis. Sci. Rep. 5, 17702.

68. Rankin, C.R., Shao, L., Elliott, J., Rowe, L., Patel, A., Videlock, E., Benhammou, J.N., Sauk, J.S., Ather, N., Corson, M., et al. (2020). The IBD-associated long noncoding RNA IFNG-AS1 regulates the balance between inflammatory and anti-inflammatory cytokine production after T-cell stimulation. Am. J. Physiol. Gastrointest. Liver Physiol. 318, G34–G40.

69. Peng, H., Ren, S., Liu, Y., Zhou, H., Tang, X., Yang, J., Tian, J., Xu, P., Xu, H., and Wang, S. (2020). Elevated Expression of the Long Noncoding RNA IFNG-AS1 in the Peripheral Blood from Patients with Rheumatoid Arthritis. Journal of Immunology Research 2020, 1–8.

70. Bhattacharya, D., Theodoropoulos, J., Nurmi, K., Juutilainen, T., Eklund, K.K., Koivuniemi, R., Kelkka, T., Mustjoki, S., and Lönnberg, T. (2024). Single-cell characterisation of tissue homing CD4 + and CD8 + T cell clones in immune-mediated refractory arthritis. Mol. Med. 30, 48.

71. Deshpande, V., Zen, Y., Chan, J.K., Yi, E.E., Sato, Y., Yoshino, T., Klöppel, G., Heathcote, J.G., Khosroshahi, A., Ferry, J.A., et al. (2012). Consensus statement on the pathology of IgG4-related disease. Mod. Pathol. 25, 1181–1192.

72. Wallace, Z.S., Naden, R.P., Chari, S., Choi, H.K., Della-Torre, E., Dicaire, J.-F., Hart, P.A., Inoue, D., Kawano, M., Khosroshahi, A., et al. (2020). The 2019 American College of Rheumatology/European League Against Rheumatism classification criteria for IgG4-related disease. Ann. Rheum. Dis. 79, 77–87.

73. Kaneko, N., Kuo, H.-H., Boucau, J., Farmer, J.R., Allard-Chamard, H., Mahajan, V.S., Piechocka-Trocha, A., Lefteri, K., Osborn, M., Bals, J., et al. (2020). Loss of Bcl-6-expressing T follicular helper cells and germinal centers in COVID-19. Cell 183, 143–157.e13.

74. Maehara, T., Mattoo, H., Mahajan, V.S., Murphy, S.J., Yuen, G.J., Ishiguro, N., Ohta, M., Moriyama, M., Saeki, T., Yamamoto, H., et al. (2018). The expansion in lymphoid organs of IL-4+ BATF+ T follicular helper cells is linked to IgG4 class switching in vivo. Life Sci Alliance 1 (1) e201800050.

75. Picelli, S., Björklund, Å.K., Faridani, O.R., Sagasser, S., Winberg, G., and Sandberg, R. (2013). Smart-seq2 for sensitive full-length transcriptome profiling in single cells. Nat. Methods 10, 1096–1098.

76. Li, B., and Dewey, C.N. (2011). RSEM: accurate transcript quantification from RNA-Seq data with or without a reference genome. BMC Bioinformatics 12, 323.

77. Ma, X., Kendziorski, C., and Newton, M. (2020). EBSeq: improving mixing computations for multi-group differential expression analysis. bioRxiv, 2020.06.19.162180.

78. Andersson, R., Gebhard, C., Miguel-Escalada, I., Hoof, I., Bornholdt, J., Boyd, M., Chen, Y., Zhao, X., Schmidl, C., Suzuki, T., et al. (2014). An atlas of active enhancers across human cell types and tissues. Nature 507, 455–461.

