## Supplementary material for "A RORγt-dependent granzyme K⁺ state is the dominant source of IFN-γ in human type 1 immunity": 4_Supplement_Flow_Gating_Strategy.pdf

BD FACSDiva 9.4

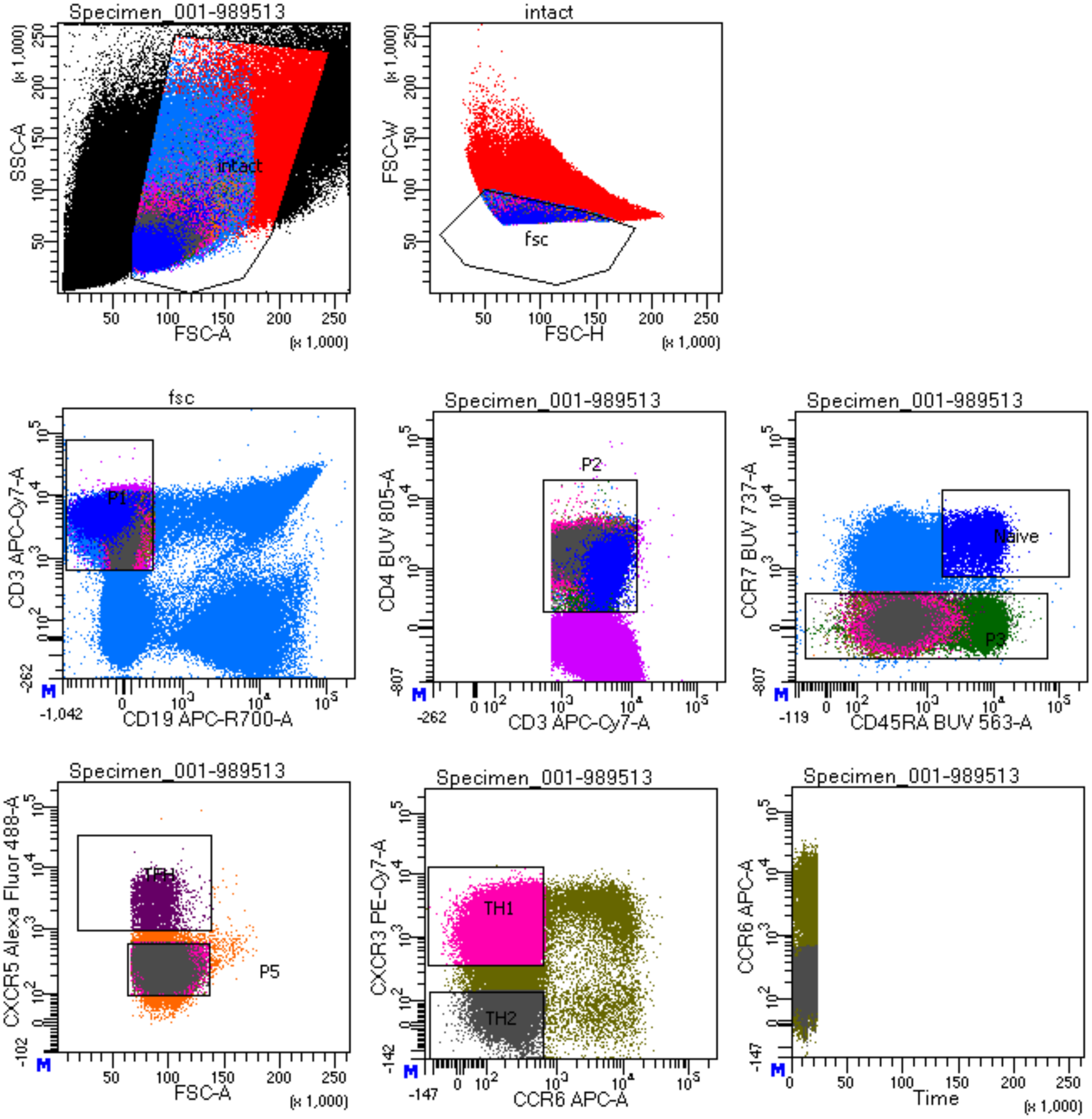

### BD FACSDiva 9.4

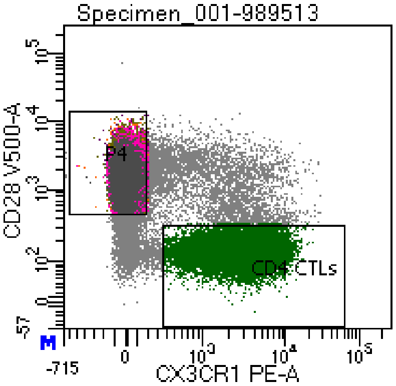


Tube: 989513

| Population | #Events | %Parent | %Total |
|---|---|---|---|
| All Events | 2,021,052 | #### | 100.0 |
| intact | 920,775 | 45.6 | 45.6 |
| fsc | 850,939 | 92.4 | 42.1 |
| P1 | 413,164 | 48.6 | 20.4 |
| P2 | 171,582 | 41.5 | 8.5 |
| P3 | 135,997 | 79.3 | 6.7 |
| CD4 CTLs | 31,369 | 23.1 | 1.6 |
| P4 | 97,181 | 71.5 | 4.8 |
| TFH | 3,208 | 3.3 | 0.2 |
| P5 | 91,239 | 93.9 | 4.5 |
| TH1 | 62,064 | 68.0 | 3.1 |
| TH2 | 11,729 | 12.9 | 0.6 |
| Naive | 6,820 | 4.0 | 0.3 |

### BD FACSDiva 9.4

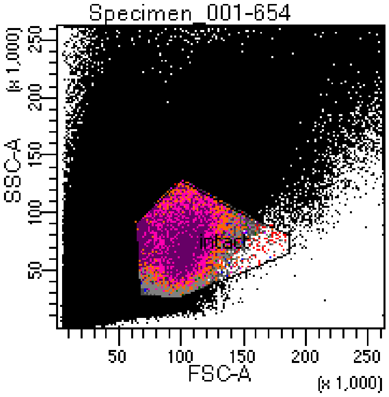


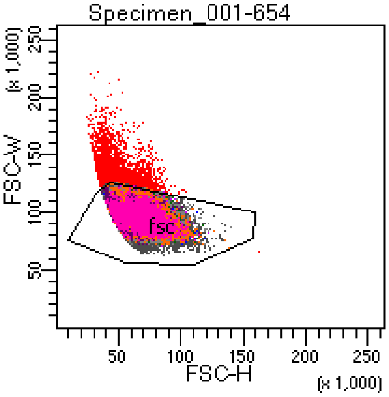


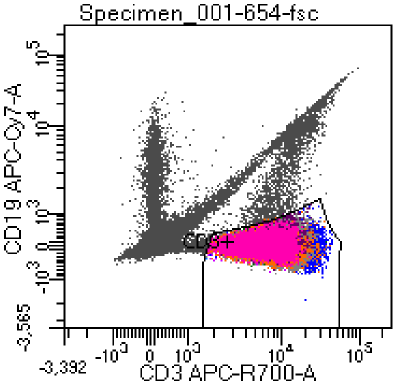


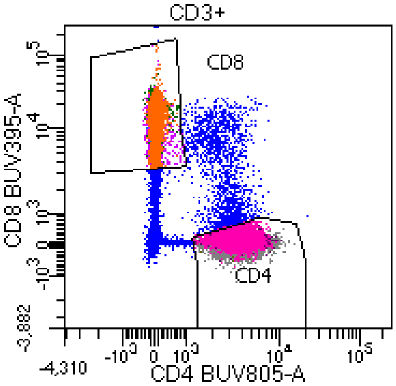


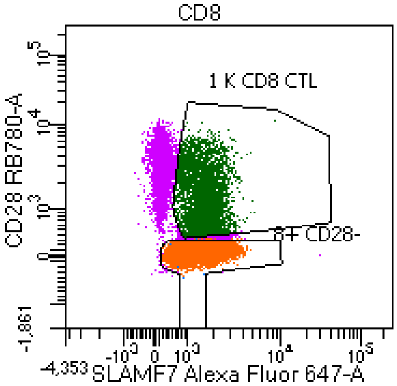


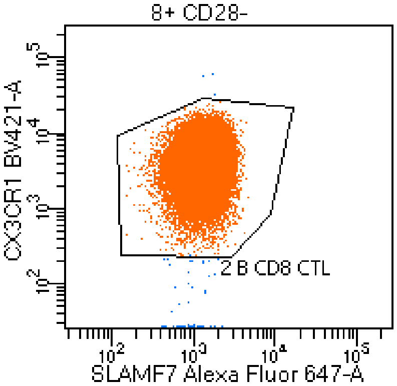


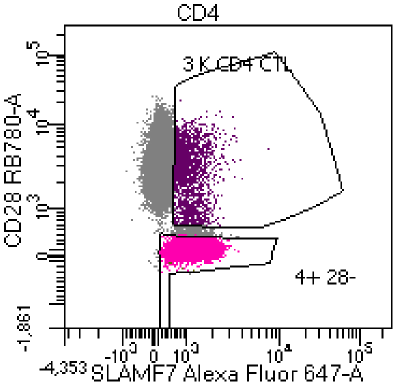


Tube: 654

| Population | #Events | %Parent | %Total |
| --- | --- | --- | --- |
| All Events | 3,037,237 | #### | 100.0 |
| intact | 315,260 | 10.4 | 10.4 |
| fsc | 312,396 | 99.1 | 10.3 |
| CD3+ | 173,643 | 55.6 | 5.7 |
| CD8 | 70,966 | 40.9 | 2.3 |
| 1 K CD8 CTL | 4,339 | 6.1 | 0.1 |
| 8+ CD28- | 58,074 | 81.8 | 1.9 |
| 2 B CD8 CTL | 58,008 | 99.9 | 1.9 |
| CD4 | 94,316 | 54.3 | 3.1 |
| 3 K CD4 CTL | 2,087 | 2.2 | 0.1 |
| 4+ 28- | 10,894 | 11.6 | 0.4 |
| 4 B CD4 CTL | 10,867 | 99.8 | 0.4 |

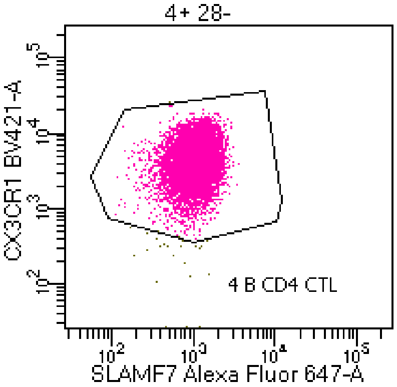
